# Structural and functional insight into how the RNA aptamer Nap1 activates transcription of NagR-controlled gene expression

**DOI:** 10.64898/2026.12.16.774481

**Authors:** Lisa-Marie Maurer, Marharyta O. Makarova, Tianhe Wang, Jannik Schweden, Sigrid Weiler, Claudia Egerer-Sieber, Elke Duchardt-Ferner, Andreas Walbrun, Matthias Massola, Andrea Urbanek, Anabell Hamm, Lion Reichardt, Michael-Paul Vockenhuber, Matthias Rief, Jens Wöhnert, Yves A. Muller, Beatrix Suess

## Abstract

RNA aptamers targeting bacterial repressor proteins are promising tools in synthetic biology by adding a new layer to established protein-based gene regulation. In the present study, we selected an RNA aptamer binding the transcriptional repressor and GntR/HutC family member NagR from *Bacillus subtilis* by a combination of *in vitro* selection and *in vivo* screening. A detailed structural and functional characterization revealed that the aptamer Nap1 prevents operator binding, thereby activating NagR-controlled gene expression. We determined the crystal structure of Nap1 in complex with the DNA-binding domain of NagR at 1.6 Å resolution. The aptamer folds into a helix that presents a 19-nucleotide-binding region characterised by numerous non-canonical base pairs. Nuclear magnetic resonance spectroscopy and single-molecule force spectroscopy reveal that the binding region of the free RNA is largely unstructured and adopts its tertiary fold only in the presence of the protein. A comparison with a recently described RNA aptamer that binds to the related repressor DasR reveals no structural similarities, even though both aptamers bind to identical sites of the corresponding proteins. Overall, this work establishes Nap1 as a precise molecular tool for orthogonal gene regulation and opens a wide range of applications.

**GRAPHICAL ABSTRACT:** 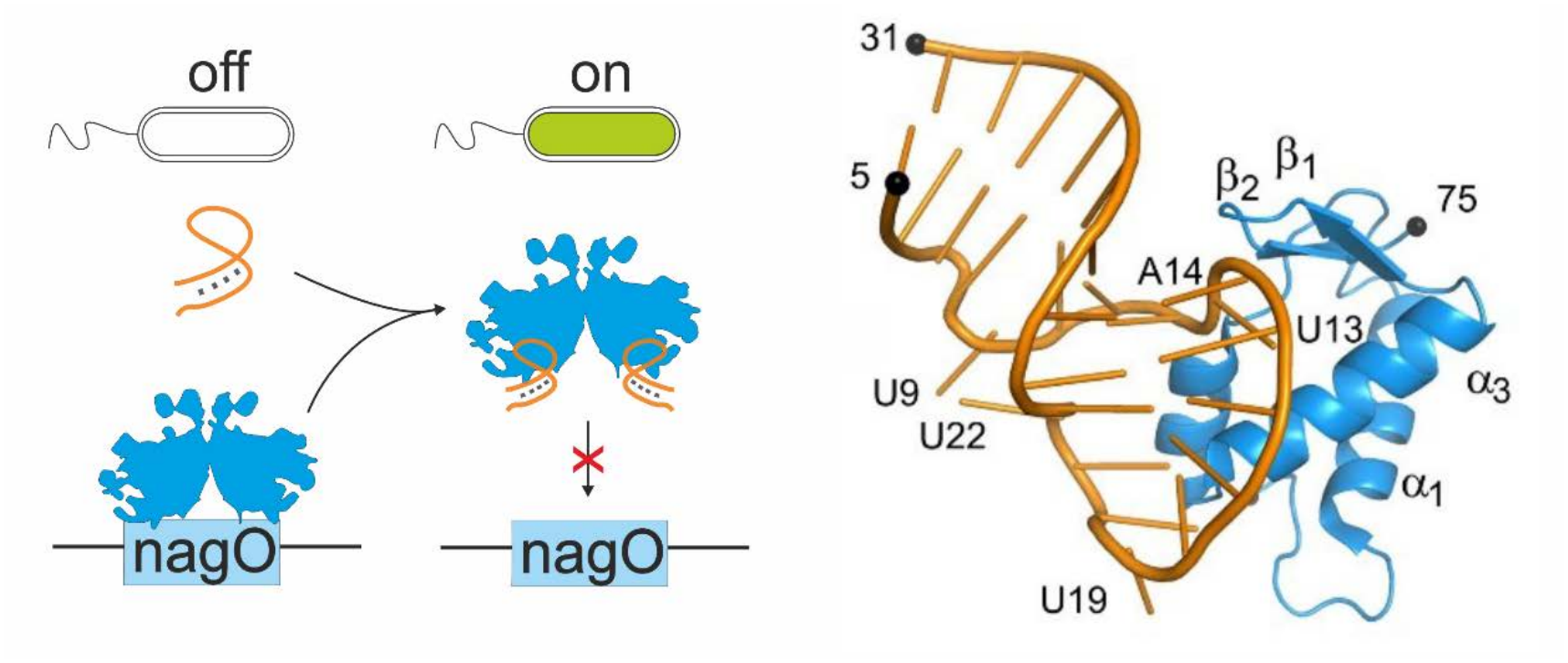

**Highlights:**

1. The *in vitro* selected NagR-binding aptamer Nap1 can activate NagR-controlled gene expression.
2. The crystal structure, with a resolution of 1.6 Å, reveals close interactions between the RNA and the repressor’s DNA-binding domain.
3. Free RNA is largely unstructured and adopts its tertiary fold only in the presence of the protein.

## INTRODUCTION

The past decades have seen remarkable advances in RNA biology, driven by major discoveries such as RNA interference (1), CRISPR/Cas systems (2), RNA modifications (3), and long non-coding RNAs (4, 5). Programmable synthetic RNA elements take advantage of these discoveries and play a crucial role for their application in artificial systems (6). Among these, synthetic riboswitches and RNA aptamers provide versatile platforms for ligand-responsive gene regulation. By responding to diverse molecular inputs such as small molecules (7), ions (8), protein domains (9), enzymes, and even cell-surface markers (10), RNA-based regulatory elements can modulate gene expression at multiple levels. Their compact architecture allows sensing and regulatory functions to be integrated within a single RNA molecule, providing advantages such as modularity, portability, and low metabolic burden (11). Consequently, synthetic RNA elements offer a promising alternative to protein-based regulatory systems in engineered gene circuits.

Synthetic RNA elements exert their function through a broad range of *cis*- and *trans*-regulatory mechanisms. *Cis*-regulatory applications include modulation of ribosomal scanning (12), RNA stability control (13), and alternative splicing(14). *Trans*-regulatory designs enable targeted protein or RNA degradation (15), recruitment-based regulation (16), and multi-input logic-gate behaviour (17). Together, these examples illustrate the flexibility of RNA-based devices and their potential to move from simple ON/OFF switching toward more complex RNA–protein synthetic regulatory systems.

RNA–protein interactions are important design handles for developing sophisticated regulatory systems. As a key anchor point for the design of synthetic RNA-protein systems, regulatory proteins such as proteases (18), ribosomal proteins (19), and endoribonucleases (20, 21) are used. Naturally occurring RNA-binding proteins, including LIN28A, have been used to create translational switches (22), while other proteins such as L7Ae and MS2 coat protein have been applied in post-transcriptional and translational regulation, respectively (23–25). However, the number of natural RNA-binding protein domains that can be used for engineering are limited, and they carry the risk of off-target effects. One strategy to overcome this limitation is to identify protein-binding RNA aptamers by Systematic Evolution of Ligands by Exponential Enrichment (SELEX), where, in principle, every protein can be used as a target molecule (26, 27). This approach reduces the dependence on native motif recognition and potentially minimises off-target interactions in the cellular context. A notable example is an RNA aptamer, which recognises the DNA-binding repressor protein TetR (28). TetR-based RNA devices have been broadly explored in regulatory contexts, including translational control, miRNA processing, and alternative splicing (29, 30), thereby highlighting how engineered RNA aptamers can expand the toolbox of designed RNA-based regulatory systems.

In our previous work, we reported the identification of the synthetic RNA aptamer Dap1 as an RNA-based inducer of DasR-controlled transcription (31, 32). Dap1 was developed by combining SELEX with subsequent *in vivo* screening to identify aptamers with optimal functionality in *Escherichia coli* cells. Dap1 exhibited higher binding affinity toward DasR than the natural ligand N-acetylglucosamine-6-phosphate, demonstrating that engineered RNA aptamers can repurpose well-studied regulatory proteins for the construction of synthetic RNA–protein regulatory systems.

DasR and its homologous proteins (NagR) are transcriptional repressors from the GntR/HutC family of one-component regulatory systems in Gram-positive bacteria. Members of this protein family bind specific operator DNA sequences such as *dre* (DasR responsive element) sites and regulate the transcription of downstream genes involved in cellular metabolic processes such as N-acetylglucosamine catabolism(33–35). The GntR/HutC family members share a winged-helix-turn-helix (wHTH) DNA-binding domain (DBD) and a chorismate lyase-type effector-binding domain (EBD)(33, 34). The latter also acts as a dimerisation domain. In these repressors, the DBDs can adopt multiple orientations with respect to the dimeric EBDs in the absence of dsDNA or their cognate small molecule inducer, e.g., N-acetylglucosamine-6-phosphate. Binding of the inducer arrests the DBDs in a fixed orientation that is incompatible with DNA operator binding and thereby induces gene transcription (33, 34).

Here, we explore the *de novo* selection of an RNA aptamer targeting the repressor protein NagR, a *Bacillus subtilis* homologue of DasR. The aptamer prevents DNA binding of the protein, thereby enabling the regulation of NagR-controlled gene expression. The crystal structure of the RNA-protein complex reveals how the aptamer binds to the DBD domain of NagR. Mutagenesis studies on both the protein and RNA identify key protein-RNA interactions. Interestingly, the unbound RNA aptamer apparently is completely unstructured in the region of the binding pocket and only adopts a defined 3D structure in the presence of the protein. As the aptamer binds not only the full-length protein but also the isolated DBD with high affinity and specificity, we hereby present a versatile tool for engineering RNA-based regulatory systems.

## METHODS

### Protein production and purification

Full-length wild-type NagR from *B. subtilis* and NagR mutant variants were produced by transforming *E. coli* BL21 (DE3)pREP4::groESL cells with pET15b-derived plasmids containing the *nagR* gene (residues 1-243, UniProtKB O34817) or variants thereof (36). In these constructs, the N-terminal hexa-His-tag can be cleaved off by TEV protease. NagR point mutant variants were generated by mutating the wild-type sequence encoding plasmid pBT_0669 using a PCR-based site-directed mutagenesis protocol.

NagR and mutant variants were expressed and purified as follows. TB medium (Carl Roth, Karlsruhe, Germany) supplemented with 50 µg/mL kanamycin, 200 µg/mL ampicillin, and an auto-induction stock (2.5 mM MgCl_2_, 0.05% glucose and 0.2% lactose) was inoculated with transformed *E. coli* cells (37). The cells were grown at 33°C until an OD_600_ of 0.6 was reached. Then, the temperature was lowered to 18°C, and the cells were shaken overnight. The cell suspension was centrifuged, and the pellets were stored at -80°C. For protein purification, the cell pellet was suspended in phosphate buffer supplemented with 1 M NaCl, 50 mM imidazole, 0.5 mM AEBSF, and 0.5 mM EDTA (pH 8.0). The suspension was lysed by sonication, and the protein solution was purified with a HisTrap HP column (Cytiva, Munich, Germany) *via* two consecutive Ni^2+^-affinity chromatography steps. After the first step, the hexa-His-tag was cleaved off using TEV protease. The second affinity chromatography step was followed by size-exclusion chromatography. The purified protein was flash-frozen in liquid nitrogen and stored at -80°C in a buffer containing 50 mM Na-HEPES (pH 8.0) and 200 mM NaCl.

The NagR-DBD protein used for crystallisation was produced using plasmid pBT_240 (33). In this pET15b-derived plasmid, NagR-DBD (residues 1-75, UniProtKB O34817) is preceded by a hexahistidine tag and a thrombin cleavage site (36). Transformed BL21 (DE3)pREP4::groESL cells were grown at 37°C in TB auto-induction medium supplemented with 200 μg/mL ampicillin and 10 μg/mL kanamycin as selection markers and with an autoinduction stock consisting of 2.5 mM MgCl_2_, 0.05% glucose and 0.2% lactose (37). After 3 h, the temperature was lowered to 18°C and the bacteria were grown for an additional 68 h to stationary phase. The pellet was resuspended in phosphate buffer supplemented with 1 M NaCl, 20 mM imidazole and 1 mM AEBSF (pH 8). The supernatant was loaded onto a HisTrap FF crude column (Cytiva) after sonification, and the protein eluted *via* a linear gradient of 20 to 500 mM imidazole. The fractions containing the NagR-DBD protein were pooled and digested with thrombin overnight. After addition of 1 mM AEBSF, the protein was further purified using a Superdex 75 column (Cytiva) equilibrated with 50 mM HEPES, 150 mM NaCl and 0.1 mM EDTA (pH 7.5). Pure fractions were pooled, and NaCl concentrations were adjusted to 200 mM before storing NagR-DBD at -80°C.

### *In vitro* transcription and purification of RNA aptamers

RNA was produced by *in vitro* transcription, purified with 10% PAA, 8 M urea gel in 1x TBE buffer. After elution from the gel in 0,3 M sodium acetate and precipitation with 100% isopropanol, 30 min at 21.000g, followed by a washing step with 70% ethanol for 20 min at 21.000g the RNA was dissolved in ddH_2_O. The RNA was transcribed using hybridised oligonucleotides which contain the T7 promoter and the aptamer. The run-off in vitro transcription was performed at 37°C overnight in a total volume of 10 ml containing 20 mM magnesium acetate, 200 mM Tris-HCl pH 8.0, 20 mM DTT, 2.4 mM spermidine, 20 µg/ml, 4 mM of each NTP and 7.5 µg/ml of T7 polymerase.

After isopropanol precipitation, we performed a preparative denaturing polyacrylamide gel electrophoresis (10% PAA, 8 M urea). The aptamer RNA was detected via UV shadowing, cut out and eluted from the gel in 300 mM sodium acetate, pH 6.5, at 4°C overnight. To remove the remaining PAA, the supernatant was filtered using a 0.45 µm filter (Sarstedt), and again the RNA was precipitated using isopropanol. Finally, the RNA was resuspended in ddH_2_O and stored at -20°C. RNA molarity was determined by spectrophotometric measurement using NanoDrop 1000 Spectrophotometer (Thermo Fisher Scientific, Waltham, USA). RNA integrity was analysed by gel electrophoresis.

### *In vitro* selection of RNA aptamers

The in vitro selection was done in parallel with the selection against DasR described in (32). For the *in vitro* selection (Systematic evolution by exponential enrichment) SELEX, an N40 pool with a 5’ and 3’ constant region containing the primer-binding sequences and T7 polymerase promoter (5’-TAATACGACTCACTATAGGAGCTCAGCCTTCACTGC-**N_40_**-GGCACCACGGTCGGATCC-3’) was used. The assembly of the pool was done by PCR within 4 cycles to retain pool diversity, with the primer N40-fw (5’-AATTCTAATACGACTCACTATAGGAGCTCAGCCTTCACTGC-3’) and N40-rev (5’-GGATCCGACCGTGGTGCC-3’). The initial *in vitro* T7 transcription with the pool was done with 2 nmol α-^32^P-ATP. The radioactive-labelled pool was then purified by ammonium acetate precipitation and resolved in ddH_2_O. The RNA was then refolded by heating to 95°C for 1 minute, followed by 1:1 addition of cold 2x SELEX buffer (40 mM Tris-HCl, 200 mM potassium acetate, 10 mM MgCl_2_, 0,02% Tween-20). For further preparation, 15 µg/ml yeast tRNA was added. The following preselection against blank beads (15 min, 37°C, overhead rotator) and, prior to elution, the selection step with 200 pmol N-term 6xHis-tagged NagR protein (30 min, 37°C, overhead rotator) were done with magnetic beads. To prevent enrichment of specific bead-binding sequences, two different magnetic beads were used alternately either 50 µl TALON beads (Takarabio) or 25 µl Dyna beads (Thermo Fisher Scientific). The non-specific elution of the selected RNA sequences from rounds 1 to 9 was done with elution buffer (20 mM Tris-HCl, 100 mM potassium acetate, 5 mM MgCl2, 300 mM Imidazole, 0,01% Tween-20). The specific elution starting in round 10 was done by adding 25 µM N-acetyl-D-glucosamine-6-phosphate (5-fold excess). The eluted RNA was purified with phenol-chloroform extraction and precipitation, followed by a one-step RT-PCR. The unfolding of the RNA for the RT-PCR was heated up to 65°C for 5 min and cooled down on ice for 5 min afterwards. The concentration of RNA was calculated via scintillation. 50 µl containing 50 nM eluted RNA and ddH_2_O water were mixed with 48 µl PCR Mastermix (1x Thermo Polymerase buffer homebrew, 0,2x SuperScript II first strand buffer, 2 mM DTT, 1.5 mM MgCl_2_, 300 µM dNTPs, 3.25 µM forward primer, 3.3 µM reverse primer), 1 µl SuperScript II reverse transcriptase (Thermo Fisher Scientific) and 1 µl homemade Taq polymerase. The cDNA was then used as template for the next round *in vitro* transcription.

### *In vivo* screening

For screening of the enriched SELEX pools, a two-plasmid system in *Escherichia coli* DH5α was used. This includes a low-copy plasmid based on pJBL2801 (38) and a high-copy plasmid based on pJBL2807 (38). The low-copy plasmid was used as a reporter plasmid named psfGFP.NagR.nagO which contains the genes for chloramphenicol resistance, lacI-repressor, 6xHis-NagR protein under control of Anderson promoter J23112 and superfolder GFP under control of the nagO operator. The high-copy plasmid named pPool contains the strong *tac*-promoter under control of the lacO in front of one aptamer sequence of the SELEX pool. Via PCR with the primers N40_BbsI_elo_for (5’-CCT CGG GAg aag acG TTC CCC TCG TAC GTA AAA TTC TAA TAC GAC TCA CTA TAG GAG CTC AGC CTT CAC TGC-3’) and N40_BbsI_elo_rev (5’-CCT AAG TAT ATG GTT ACA TCT GAg aag ac GGG CTA CTC TAG ACT ACA GGA TCC GAC CGT GGT GCC-3’) the sequences of the aptamer candidates are prepared for the Golden Gate cloning into the high-copy plasmid pPool. The finished pPool plasmids are then transformed into Top10 Escherichia coli/psfGFP.NagR.nagO cells by electroporation.

The potential NagR-binding aptamer candidates are identified by GFP fluorescence of the colonies. The corresponding colonies are picked, and the plasmids are prepped. Isolated plasmids are transformed into *E. coli* DH5α/psfGFP.NagR.nagO cells and inoculated in 96 well plates for 24 h at 37°C and 900 rpm with selective LB-media. After 24 h, the cultures were split; one culture was then induced with 1 mM IPTG, and the other was not. After 24 h at 37°C and 900 rpm, the fluorescence and optical density at 600nm of the cultures are measured by TECAN Reader (Infinite M200 Pro). Afterwards the difference of fluorescence between with and without IPTG-induced cells was calculated the difference represents the regulatory activity. The measurements are repeated at least two times within separately transformed cells.

### NagR-RNA aptamer complex purification and co-crystallisation

A slightly truncated and mutated variant of Nap1 (nucleotides 5-31, U5G-A31C) was snap-folded upon incubation for 1 min at 95°C followed by a 10-min-on-ice incubation. NagR-DBD and variant Nap1 were mixed in a 1.3 to 1.0 molar ratio and incubated on ice for 45 min. The sample was loaded onto a Superdex 75 SEC column (Cytiva), and the column was equilibrated with a buffer containing 50 mM HEPES pH 7.5, 200 mM NaCl and 0.5 mM EDTA. The chromatographic separation was performed at 9°C. Variant Nap1-NagR-containing fractions were pooled, and the protein solution concentrated to 9.3 mg/ml in SEC buffer.

Initial crystals were obtained using the Hampton Research Index Screen (Hampton Research, Aliso Viejo, CA, USA) and the sitting drop technique. Small rod-shaped crystals appeared within hours from condition 27 of the screen (2.4 M sodium malonate; PH 7.0) at 19°C. Crystals were optimised in a hanging drop consisting of 1 µl protein solution and 2 µl reservoir (700 µl 2.28 M sodium malonate, pH 7.0). Well-diffracting crystals grew at 19°C within 3 days. The crystals were transferred for several s into a cryo-protection solution containing 80% reservoir solution and 20% ethylene glycol, then flash-frozen in liquid nitrogen.

### Crystal structure determination

A 1.6 Å resolution diffraction data set from crystals of NagR-DBD in complex with truncated Nap1 was collected at the HZB MX beamline 14.1 of the BESSY synchrotron Berlin (39). Data were processed with program XDS (40). Initial phases were obtained with the molecular replacement technique with program Phaser_MR in PHENIX using the previously determined structure of NagR-DBD (PDB entry code 4U0Y) as a search model (33, 41, 42). The molecular replacement solution was further completed by an additional search with five RNA A-form GC base pairs taken from the structure of Dap1 in complex with DasR (G1-C32, G2-C31, C3-G30, G14-C22 and C15-G21, PDB entry code 9I0V) (31) since secondary structure predictions indicated that similar GC base pair steps were also present in Nap1. Upon inclusion of the GC base pairs, LLG and TFZ scores reached 774 and 12.3, respectively.

The resulting phases and concomitant density maps were of sufficient quality for building the Nap1 RNA structure with the model-building program COOT (43). Manual model building was subsequently alternated with automated refinement in PHENIX (41) until model completion and refinement convergence. Supplementary Table S1 summarises crystallographic data collection and refinement statistics.

### Structure analyses

Structures were superimposed using either the program LSQKAB from the CCP4 program suite or the program USalign (44, 45). Changes in solvent accessible surface areas were calculated with the program AREAIMOL (44). All 3D structure illustrations were produced with PyMOL (Version 1.3, https://www.pymol.org/).

### Analytical gel filtration chromatography

Analytical gel filtration (AGF) chromatography was used to screen for complex formation *in vitro*. The aptamers were snap-folded in Milli-Q water by incubation for 3 min at 95°C followed by 10 min on ice and diluted with AGF buffer (50 mM Na-HEPES, 200 mM NaCl, 3 mM MgCl_2_, pH 8.0). The samples were prepared by mixing protein variants with the aptamers at a molar ratio of 1.0:1.3 (protein monomer:aptamer) and incubated for 1 h at 25°C. 30 µl samples of 65 µM aptamer and/or 50 µM protein were loaded on a Superdex 200 5/150 GL chromatography column.

### Isothermal titration calorimetry

The binding affinities between aptamers and protein variants were determined *via* isothermal titration calorimetry (ITC). The aptamers were snap-folded in Milli-Q water as described above. Aptamer and protein buffers were exchanged against ITC buffer (50 mM Na-HEPES, 200 mM NaCl, 3 mM MgCl_2_, pH 8.0) with PD MiniTrap^TM^ G-25 columns (Cytiva). A Standard Volume Nano ITC with a 24K gold cell (sample cell volume = 1 ml) was used for the measurements (TA Instruments, New Castle, DE, USA). In all experiments, the protein variants were titrated into the aptamer solution (protein concentrations = 20-105 µM, aptamer concentrations = 5-22 µM). For blank measurements, the protein variants were titrated into ITC buffer. Each measurement was performed at 25°C and consisted of 25 incremental titration steps (1 x 5.14 µl, 24 x 10 µl) separated by 360 s intervals. The contents of the cell were stirred at 150 rpm. All measurements were recorded in triplicates. Data were processed with the software NanoAnalyze (v3.11.0, TA Instruments).

### In-line probing

This method allows analysis of changes in spontaneous RNA cleavage. 5’-^32^P radioactively labelled Nap1 RNA was incubated with increasing concentrations of NagR protein under slightly alkaline in-line conditions that allow spontaneous cleavage at flexible positions. Cleavage patterns were analysed using denaturing gel electrophoresis. The RNA is dephosphorylated at the 5’-end with alkaline phosphatase calf intestine CIP from New England Biolabs. The dephosphorylation approach in 20 µl (120 pmol RNA, 0,5U/µl CIP, 1x alkaline phosphatase buffer, ad H_2_O) takes place at 50°C for 15 min followed by 3 min at 95°C for inactivation. The dephosphorylated RNA is then ready for the 5’-labelling with radioactive γ-^32^P-ATP. The approach in 20 µl (20 pmol RNA, 1x kination buffer, 1U/µl T4 kinase, 4 µl γ-^32^P-ATP, ad H_2_O) takes place at 37°C for 40 min. The 5’-labelled RNA is then cleaned up with a 10 % PAA gel, 8 M urea, 1xTBE gel at 50 mA, cut out and eluted from the gel with 450 µl Crush&Soak buffer (200 mM NaCl, 10mM Tris-Hcl pH 7.5, 1mM EDTA pH 8.0) and ethanol precipitation for 1 h at -20°C [as previously described in (46). The RNA concentration is calculated based on the scintillator measurement.

The in-line probing reaction contains ∼25.000 000 cpm RNA, 1x in-line buffer (20 mM MgCl2, 50 mM Tris-HCl pH 8.3, 100 mM KCl), 0 to 32 32 pmol NagR protein, and H_2_O to 20 µl. Reaction takes place at room temperature for 3 to 4 days. The reaction is stopped by adding 2x loading buffer (10 M urea, 1.5 mM EDTA) and stored at -20°C. To generate the corresponding ladder for two approaches were set up as described in (47) as well as a control (non-reacted approach).

10% PAA, 8 M Urea, 1x TBE buffer is used for separation of the in-line probing sample. The gel runs at 30 W-40 W, afterwards, it is dried for 2 h at 80°C, 30 min heating off and is analysed using Amersham Typhoon, GE Healthcare (47).

### Next-generation sequencing and statistical analysis of SELEX rounds

We performed RT-PCR amplification of the initial pool and all 13 enriched SELEX pools, followed by a five-cycle barcoding PCR. In this step, a 7-nt barcode sequence was introduced via the forward primer to distinguish individual SELEX rounds. The concentrations of the resulting 14 double-stranded DNA samples were measured using a Qubit fluorometer (Thermo Fisher Scientific) together with the dsDNA High Sensitivity assay kit. Equal amounts of all barcoded PCR products were then combined and submitted to GENEWIZ (Leipzig, Germany) for Amplicon-EZ sequencing on an Illumina NovaSeq X platform. High-throughput sequencing data were processed using a custom Python-based pipeline. Paired-end reads were first merged and adapter-trimmed with PEAR v0.9.11 using default parameters. Unique sequences were then counted, low-abundance reads were filtered if necessary, and aptamer regions were extracted on the basis of constant flanking sequences, with reverse complementation applied where necessary. Reads were assigned to aptamer class and SELEX round according to the integrated barcode sequences, and only sequences passing quality-control criteria, including valid flanking architecture and expected aptamer length, were retained for further analysis. Sequence abundance in each round was normalised as reads per million (RPM). For motif analysis, aptamer sequences for NagR binding were screened against reference motif sequences, including the Nap1 motif and related motif classes, by exact matching followed, when necessary, by a mismatch-tolerant sliding-window search allowing up to two mismatches across the full motif. For each round, summary statistics were calculated, including the total number of matched sequences, RPM values, motif start-position distributions, numbers of mismatched variants, and nucleotide substitution frequencies at individual motif positions. All scripts used for sequence extraction and downstream analysis are available at the GitHub repository: https://github.com/wth166/A-Novel-RNA-Aptamer-as-Synthetic-Inducer-of-NagR-Controlled-Transcription.git

### Nuclear magnetic resonance spectroscopy (NMR) measurements

NMR measurements were carried out on a Bruker 1.2 GHz Avance Neo NMR spectrometer equipped with a 5-mm triple resonance TCI-N cryogenic probe. Samples of 550 µl volume in 50 mM Na-HEPES buffer, pH 8.0, 200 mM NaCl and 3 mM MgCl_2_. or 10 °C. A 100 µM sample of Nap1 RNA was prepared for a titration with NagR. 1D-^1^H spectra with and without Nap1 were recorded at 20 °C. A 1 mM sample of free Nap1 RNA was prepared for NMR assignment of the imino resonances. To this end, a ^1^H, ^1^H-NOESY spectrum with a SOFAST fast pulsing scheme in the direct dimension was recorded with a NOESY mixing time of 150 ms at 10 °C.

### Single-molecule force spectroscopy (SMFS) experiments and analysis

The RNA aptamer construct used for SMFS measurements was synthesised with 5’ and 3’ single-stranded overhangs to enable incorporation into the so-called dumbbell assay (48).

Double-stranded DNA handles (223 bp) were generated by PCR from λ-DNA and purified using an NEB purification kit. The final tethering construct contained the RNA aptamer, a single-stranded DNA adaptor, and two functionalized DNA handles and was assembled in two consecutive hybridisation reactions as described previously (49). In the first reaction, the biotinylated handle was annealed to the ssDNA adaptor, whereas the digoxigenin-labelled handle was annealed directly to the RNA. Handles were diluted to 0.076 µM and mixed with their corresponding oligonucleotide at a 1:1 molar ratio. The products of both reactions were subsequently combined and incubated for 1 h at 45°C, 1 h at 35°C and 12 h at 25°C. Fully assembled constructs were stored at –80°C. For single-molecule experiments, the two handle ends were coupled to micron-sized silica beads functionalized with streptavidin and anti-digoxigenin, respectively.

To reduce the probability of forming more than one tether between a bead pair, assembled molecules were diluted to approximately 0.1 nM and incubated for 10 min at room temperature with streptavidin-coated beads (Bangs Laboratories, Inc.). Anti-digoxigenin-coated beads were prepared separately. Optical tweezer measurements were performed in a buffer containing 50 mM HEPES, 3 mM MgCl_2_, and 200 mM NaCl at pH 8.0. Two measurement solutions of 500 µl each were prepared in parallel, with NagR-DBD added at the required concentration depending on the experimental condition. Both solutions further contained an oxygen-scavenging mixture composed of 26 U/ml glucose oxidase (Sigma-Aldrich), 17,000 U/ml catalase (SERVA), and 0.65% glucose (Sigma-Aldrich), together with RNase inhibitor (Thermo Fisher) at a final concentration of 0.1×.

Single-molecule measurements were carried out on a commercial C-Trap® Optical Tweezers–Fluorescence & Label-free Microscopy platform (LUMICKS) equipped with a laminar-flow microfluidic system (LUMICKS). The prepared bead and measurement solutions were introduced through the syringe-pump system. Stable separation of the individual flow channels was achieved at a pressure of approximately 0.35 bar, corresponding to a flow speed of ∼20 µm/s. A construct-loaded streptavidin bead and an anti-digoxigenin bead were captured independently in the two optical traps. Tethers were generated by bringing the two trapped beads into proximity and were validated by repeated force-extension cycles displaying the expected mechanical fingerprint of a single molecule. Depending on the experimental protocol, the tether was either measured within the same flow channel or transferred between different channels. Force-extension experiments were acquired at a pulling velocity of 100 nm/s. In constant-distance experiments, the distance between the optical traps was fixed, allowing conformational transitions and ligand-dependent binding or dissociation events to be monitored under quasi-equilibrium conditions. Experiments were conducted at approximately 25°C using trap stiffnesses between 0.25-0.35 pN/nm. Force and extension signals were recorded at 78.125 kHz and downsampled threefold prior to further analysis.

#### Force-extension curves

Force (F) vs extension (e) measurements were acquired in a constant-velocity mode. The trap separation was first increased and subsequently decreased at 100 nm/s, thereby driving unfolding and refolding of the RNA aptamer. The resulting trajectories provided characteristic mechanical fingerprints that allowed individual conformational states to be distinguished.

Polymer elasticity during constant velocity cycles was described using Worm-Like Chain (WLC) models. Trace regions corresponding to the folded aptamer were fitted with the extensible WLC (eWLC) model (50):

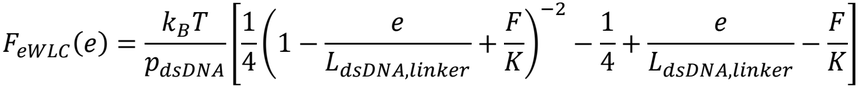

where *k*_B_*T* is thermal energy, *p*_dsDNA_ and *L*_dsDNA, linker_ are the persistence and contour lengths of the dsDNA handles, respectively, and *K* denotes its stretch modulus. Once RNA segments unfolded, the construct was represented by an eWLC for the dsDNA handles connected in series with a standard WLC describing the released ssRNA (51):

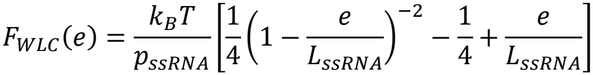

Here, *p*_ssRNA_ and *L*_ssRNA_ correspond to the persistence and contour lengths of the single-stranded RNA. For these combined fits, *L*dsDNA, linker, *p*dsDNA, and *K* were fixed to the values obtained from the folded portion of the same constant-velocity trace, while the ssRNA persistence length, p_ssRNA, was fixed at 0.9 nm, consistent with values of approximately 0.8–1.0 nm determined in previous single-molecule force-spectroscopy studies of ssRNA (52–55).Differences in ssRNA contour length between consecutive states were then used to estimate the number of disrupted base pairs.

#### Constant-distance mode

To resolve short-lived intermediates and quantify the kinetics of the folding pathway, additional measurements were performed in constant-distance mode, with the trap separation kept constant. Under these conditions, the aptamer could fluctuate between conformational states close to equilibrium and the corresponding transitions were directly observed in force-time trajectories. Each data point in the trajectory was assigned to a discrete conformational state using Hidden Markov Modelling (HMM) (56). These state-resolved trajectories were subsequently used to determine transition rates.

#### Off-rates and on-rates

Protein-binding kinetics were determined from the HMM-assigned constant-distance trajectories following the approach described previously (57). NagR-DBD binding markedly prolonged the lifetime of the folded aptamer state. Because the lifetimes of folded unbound state (F) and folded bound state (BF) differed by more than an order of magnitude, individual binding events could be assigned reliably. The off-rate was calculated as the reciprocal of the mean lifetime of the bound state:

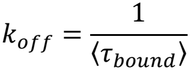

A modest increase in *k_off_* with increasing force was observed. The force dependence was therefore described as the sum of a force-independent and a force-dependent contribution:

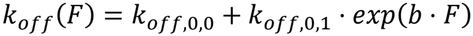

Here, *k_off_*_, 0, 0_ represents the force-independent contribution, whereas *k_off_*_, 0, 1_ and *b* describe the magnitude and force sensitivity of the force-dependent contribution. Fitting this model to measured off-rates yielded the zero-force off-rate,

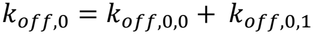

The so-called apparent on-rate was calculated from the mean lifetime of the protein-free state and normalised by the NagR-DBD concentration ([N]):

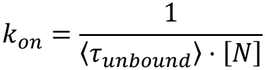

At higher forces, the apparent *k_on_* decreased because Nap1 increasingly populated state M, to which NagR-DBD binds substantially more slowly. To determine the on-rate specifically for the folded state F, the apparent on-rate was corrected for the fractional occupancy of F:

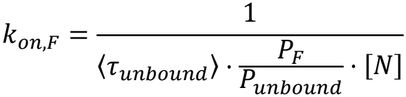

where *P_F_* denotes the probability of occupying the folded state F and *P_unbound_* the total probability of being protein-free. The corrected on-rate showed no systematic force dependence; its zero-force value, *k_on_*_, 0_, was therefore obtained by averaging across all measured forces. The zero-force dissociation constant was then calculated as

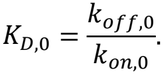

## RESULTS

### Identification of a NagR-binding aptamer

We performed an *in vitro* selection to identify aptamers that interact with the NagR repressor protein (Fig. 1A). To this end, we designed a naïve pool consisting of a 40-nucleotide-long randomised region embedded between constant sequences (Supplementary Fig. S1) and carried out 13 rounds of bead-based SELEX (Fig. 1B). For each round, 200 pmol of NagR protein was immobilised on magnetic beads. A significant enrichment occurred in round 7. We increased the stringency by lowering the protein concentration to 50 pmol. The enrichment initially declined but recovered in round 9. Starting with round 10, we introduced a specific elution with 25 µM N-acetyl-D-glucosamine-6-phosphate. Upon binding the inducer N-acetyl-D-glucosamine-6-phosphate, the DNA-binding domain undergoes a major relocation, which results in the inability to bind to its DNA operator(33). The elution rate dropped again and recovered only slightly in round 13 (all details of the selection are provided in Supplementary Table S2).

**Figure 1.**
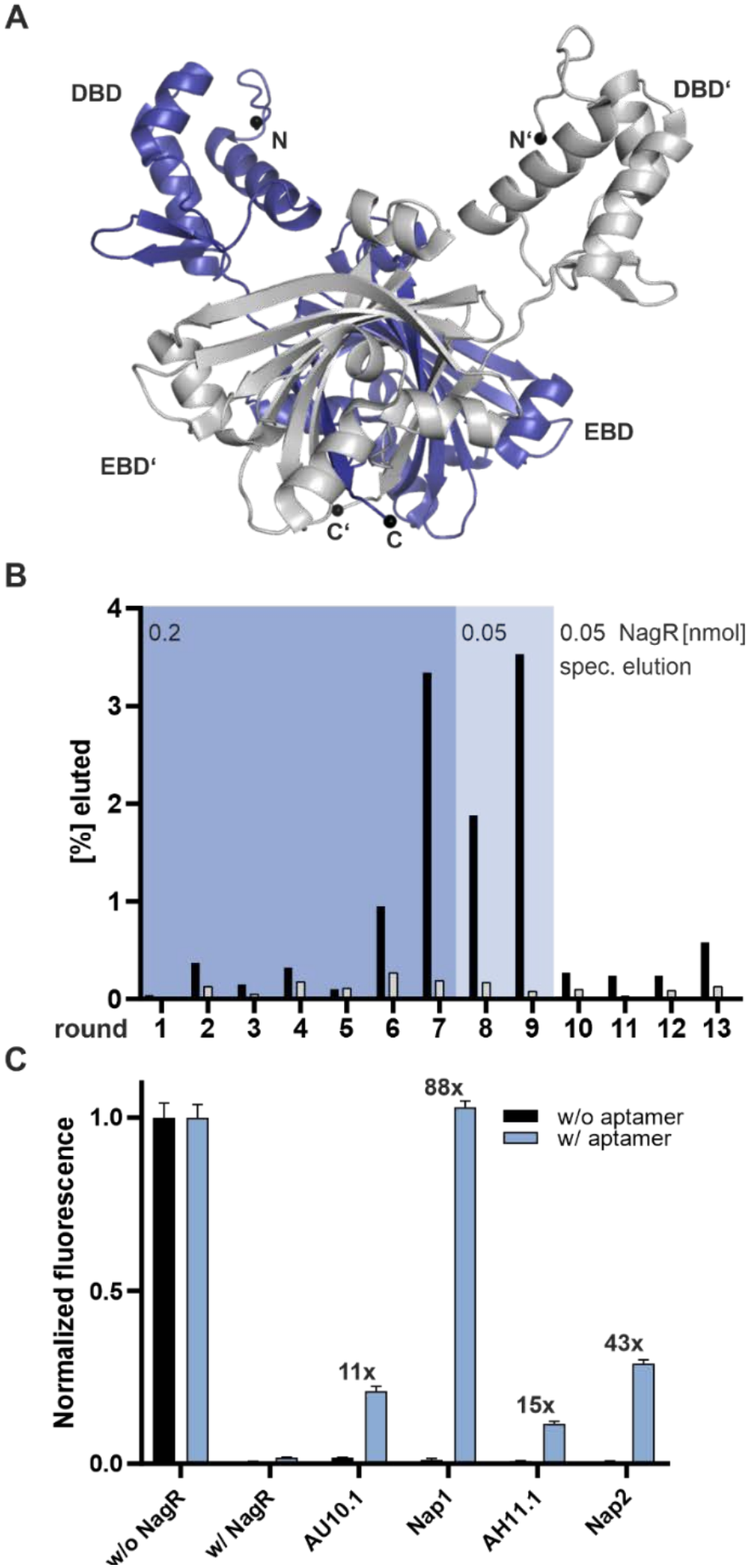
Identification of NagR-binding aptamers. **(A)** Cartoon representation of the NagR homodimer (PDB entry 4U0V), DBD: DNA binding domain, EBD: effector binding domain. (**B)** Elution profile of the NagR SELEX process. Given is the amount of eluted RNA as percentage of the total RNA used in each round. Black bars: RNA eluted from NagR-coupled beads, light gray bars: RNA elution from empty beads. 0.2/0.05 nmol NagR protein coupled to beads per round. Round 10: Change from unspecific elution with 300 mM imidazole to specific elution with 25 μM N-acetyl-D-glucosamine-6-phosphate). Selection parameters are summarised in Supplementary Table S2. (**C)** Normalised fluorescence of GFP expression controlled by the aptamers AU10.1, AH11.1, Nap1 and Nap2. Black bars (w/o aptamer): no aptamer expression; blue bars (w/aptamer): aptamer expression. w/o NagR: cells carrying a reporter plasmid missing NagR (maximum GFP expression); w/NagR: cells carrying a reporter plasmid expressing NagR (maximum GFP repression); n=3.

Subsequent to the *in vitro* selection, we carried out an *in vivo* screening to identify aptamers that retain their functionality within the cellular context. Binding activity observed under defined *in vitro* conditions during the SELEX process does not necessarily result in regulatory activity *in vivo* due to the complexity and molecular crowding of the intracellular environment. (28, 58, 59). Consequently, this step allowed us to further identify aptamers that not only bind NagR but also interfere with its binding to its cognate *nagO* operators. For this purpose, we constructed a screening system containing a high-copy aptamer-expression plasmid (pPool) and a low-copy reporter plasmid (p*sfGFPnagO.NagR*). The pPool plasmid enables inducible expression of the aptamer library under control of a P*_tac_* promoter (Supplementary Fig. 2), whereas the reporter plasmid encodes a NagR repressor and a superfolder GFP (sfGFP) reporter regulated through the NagR-responsive *nagO* operator sequences. When an aptamer expressed from the high-copy plasmid binds to NagR and interferes with its operator binding, sfGFP is expressed. A detailed description of the screening system is provided in Supplementary Figure S2. We cloned the enriched aptamer pools from round 8-13 into the screening system and measured fluorescence from about 600 individual candidates (96 from each analysed round) after 16 h incubation in the absence (no aptamer expression) and presence of IPTG (aptamer expression). Among the screened aptamers, we identified two aptamer candidates (AU10.1 and AH11.1) that exhibited increased sfGFP expression upon IPTG induction. They were found in the SELEX pools from rounds 10 and 11, respectively. Expression of these aptamers increased sfGFP expression 11-fold (AU10.1) or 15-fold (AH11.1), respectively (Fig. 1C, Supplementary Table S3).

We predicted the secondary structures of both candidates using rnafold (Supplementary Fig. S3A & S3B). Aptamer AU10.1 forms three hairpins and a helix connected to a multibranched loop while AH11.1 shows a two-armed hairpin structure with an internal loop on each side and one bulge on the 5’ ended hairpin. Stepwise truncation of the constant regions resulted in AH11.1 13’ with improved regulatory activity (43-fold increase in sfGFP expression, renamed Nap2, Supplementary Fig. S3B, S3C & S4). We also observed a marked increase of regulatory potency for a truncated version of the candidate AU10.1 (AU10.1 33’). The further truncation of the dangling 3’ end and the stabilisation of the closing stem by a G-C base pair resulted in a 35 nt long aptamer which shows comparable fluorescence level to the unrepressed control and an 88-fold induction of sfGFP expression (now renamed Nap1) (Supplementary Fig. S3A, S3C & S5). Interestingly, the secondary structure predictions for the aptamers and their truncated forms did not converge to unique consensus structures, with low folding probability. Nap1 and Nap2 were subject to a cross-reactivity test with the NagR homolog DasR, for Nap1 no cross-reactivity was detected and for Nap2 some amount of regulatory activity was observed, which was lower than the regulation of NagR (Supplementary Fig. S20).

### Crystal structure of aptamer Nap1 in complex with NagR

To gain structural insight into how Nap1 interacts with NagR, we determined the crystal structure of the Nap1-NagR complex at 1.6 Å resolution (Supplementary Table S1). The structure could be determined for Nap1 bound to the DBD of NagR (residues 1 to 75 of NagR, NagR-DBD) (Fig. 2). A slightly modified and shortened version of Nap1 was used, in which the stem region was shortened by four base pairs, and the base pair U5:A31 was replaced by a G:C base pair (Fig. 2B).

**Figure 2.**
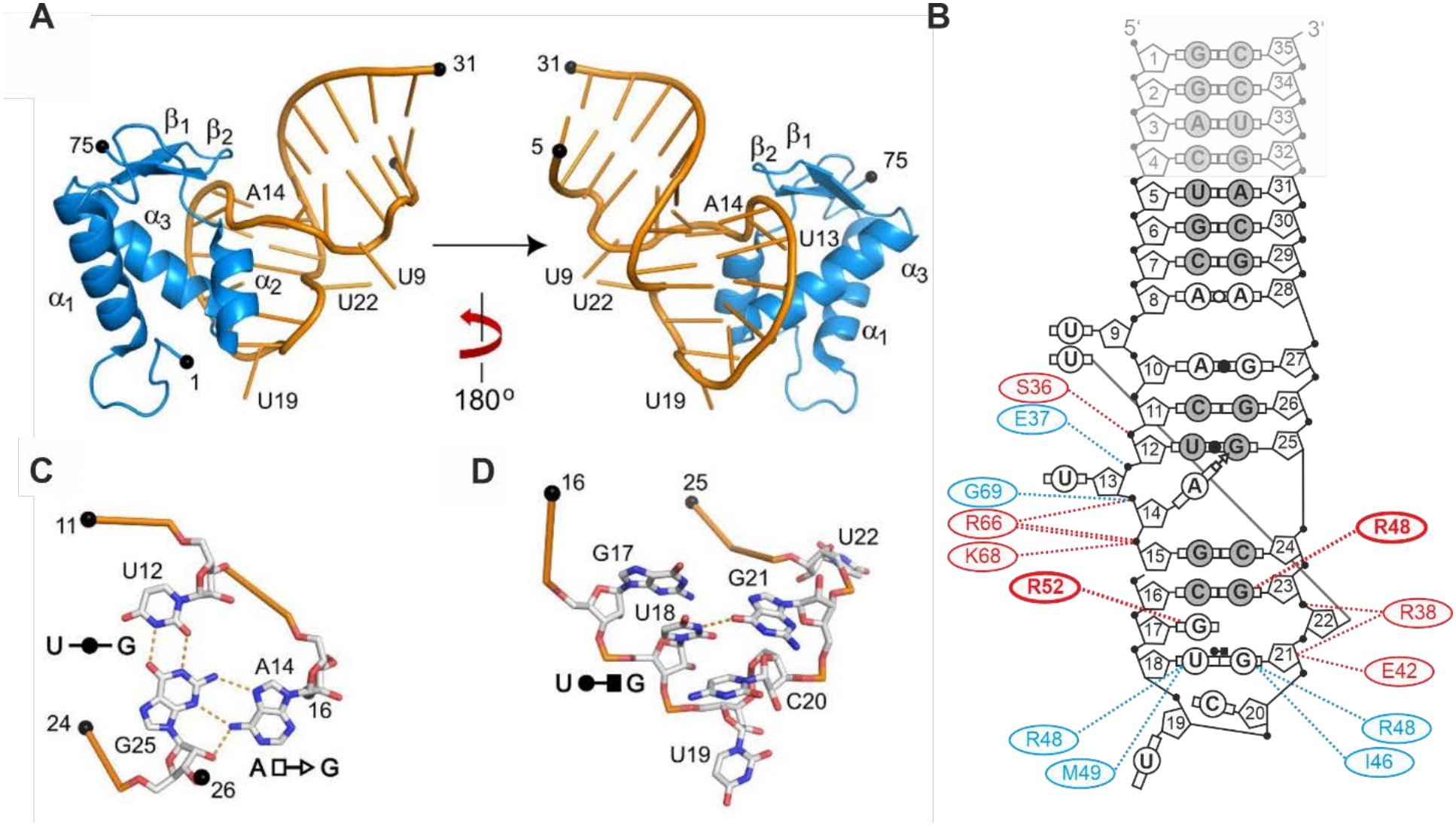
Overview of the structure of Nap1 in complex with NagR-DBD. (**A**) Cartoon representation of the Nap1 - NagR-DBD complex shown in two different orientations with Nap1 depicted in orange and NagR-DBD in blue. (**B**) Sketch illustrating the base pairings in Nap1 and all polar interactions with NagR-DBD. Amino acids depicted in blue participate in polar interactions with Nap1 *via* their main chain atoms. Polar side chain interactions are depicted in red. Arg48 and Arg52 are highlighted in red and in bold. These two amino acids directly contact nucleobases of Nap1 *via* their side chains. (**C**) Depiction of the non-canonical base triplet formed by U12, G25 and A14. (**D**) Depiction of the 17-GUUCGU-22 hexaloop. All non-canonical base pair interactions are labelled according to Leontis *et al.* (60).

The Nap1 - NagR-DBD complex displays a 1:1 stoichiometry (Fig. 2A). The aptamer Nap1 adopts a stem-loop-like structure, and the NagR-DBD displays a wHTH fold. The five canonical G:C base pairs of Nap1 flank three regions with non-canonical base pairings (Fig. 2B). A first non-canonical region involves base pairs A8:A28 and A10:G27. These nucleotides interact with each other *via* their Watson-Crick edges forming a *trans* interaction in case of A8:A28 and a *cis* interaction in case of A10:G27 (Supplementary Fig. S6). To enable the local change in backbone direction required for the formation of the trans A8:A28 base pair U9 is extruded from the helix. The unusual backbone conformation in this region is further stabilized by a hydrogen bond from the 2’-OH of A8 and the phosphodiester group of C7.

The second region harbours a base triplet formed by nucleotides U12, G25 and A14 (Fig. 2C). In this triplet, G25 bridges between U12 and A14. G25 interacts with U12 *via* its Watson-Crick edge and with A14 *via* its sugar edge. The G25:U12 interaction equals a G:U wobble base pair whereas the G25:A14 interaction corresponds to a *trans* sugar edge-Hoogsteen edge interaction (60, 61).

A third region in Nap1 with non-canonical base pairings, encompasses a GUUCGU hexaloop, which is located at the apical end of the stem-loop structure (Fig. 2D). The Nap1 17-GUUCGU-22 hexaloop harbors the consensus sequence of the highly stable UUCG-tetraloop (62). However, there are considerable structural dissimilarities between a classical UUCG tetraloop and the UUCG segment contained in the Nap1 17-GUUCGU-22 hexaloop (Supplementary Fig. S7). UUCG tetraloops (also referred to as UNCG tetraloops) are generally characterized by a *cis* U:G base pairing that is formed between the first and the fourth nucleotide of the tetraloop as well as the flipped-out orientation of the second nucleotide and the stacking of the third nucleotide C against the U:G base pair (63). However, in Nap1, the flipped-out U nucleotide points into the opposite direction (Supplementary Fig. S7A, D). G21 – the last nucleotide in the UUCG sequence is in a syn conformation as also observed in the UUCG tetraloop structures. While it is base paired with U18 via formation of a hydrogen bond from its O6 to the U18 imino group, the two bases are not coplanar and the hydrogen bonding interaction is also very different when compared with the stable UUCG tetraloop structure (Supplementary Fig. S7B, C). It seems quite likely that the non-canonical conformation of the UUCG segment in Nap1 is a direct consequence of the unpaired adjacent nucleotides. Thus, the G nucleotide preceding the UUCG sequence (G17) is involved in an unconventional cross-strand stacking interaction with G23 from the C16:G23 closing base pair but otherwise not involved in any base pairing interactions (Fig. 2B). In contrast, U22 succeeding the UUCG sequence is extruded from the structure. Its base is involved in a long-range stacking interaction with U9 from the 5’ bulge.

Nap1 also contains a total of six nucleotides that are not involved in any base pairings. Of these, four nucleotides are flipped out with the nucleobases of nucleotides U9 and U22 stacking against each other (Fig. 2B). Overall, the observed secondary structure of the aptamer Nap1 differs significantly from that predicted by rnafold (Supplementary Fig S5C).

The DBD of NagR adopts a conformation highly similar to that seen in previous NagR crystal structures. Thus, the NagR-DBD of the aptamer complex can be superimposed onto the DBDs of NagR in complex with the small molecule effector N-acetylglucosamine-6-phosphate (PDB entry 4U0W), NagR in complex with *dre* site operator DNA (4WWC) or NagR without any ligand bound (2WV0) with average r.m.s. deviations ranging from 1.0 Å (mol A in 2WV0) to 1.4 Å (mol B in 4U0W, 71-73 superimposed CA positions)(33, 64, 65). Moreover, superposition of the Nap1 - NagR-DBD complex structure onto the DBDs of the full-length dimeric NagR structures suggests that effector-bound NagR and ligand-free NagR are able to bind to two Nap1 molecules without the occurrence of steric clashes (2:2 stoichiometry, Supplementary Fig. S8). Analysis of the positioning of the DBDs in the structure of NagR in complex with *dre* site operator DNA shows that in this case, aptamer binding to the DBDs sterically clashes with dsDNA binding to the DBDs thereby explaining how NagR binding to Nap1 precludes *dre* site operator recognition by NagR (Supplementary Fig. S8).

### The Nap1-NagR interaction

Nap1 binds to both full-length NagR and NagR-DBD with high affinity as probed by analytical gel filtration (AGF) and isothermal titration calorimetry (ITC) (NagR: K_D_ = 12.2 nM ± 5.6 nM; NagR-DBD: K_D_ = 56.8 nM ± 39.1 nM; Fig. 3, Supplementary Fig. S9, Table 1). In both cases, binding is strongly enthalpy-driven (Table 1). The structure of the complex shows that the interface between the aptamer and NagR-DBD is as large as 775 Å^2^. 16 out of 27 nucleotides from Nap1 and 15 out of 75 amino acids from NagR-DBD participate in the interface as judged from changes in the solvent accessibility of individual nucleotides and protein residues upon complex formation (Supplementary Fig. S10). The interacting nucleotides in Nap1 map almost continuously to a segment ranging from nucleotides U12 to G23.

**Figure 3.**
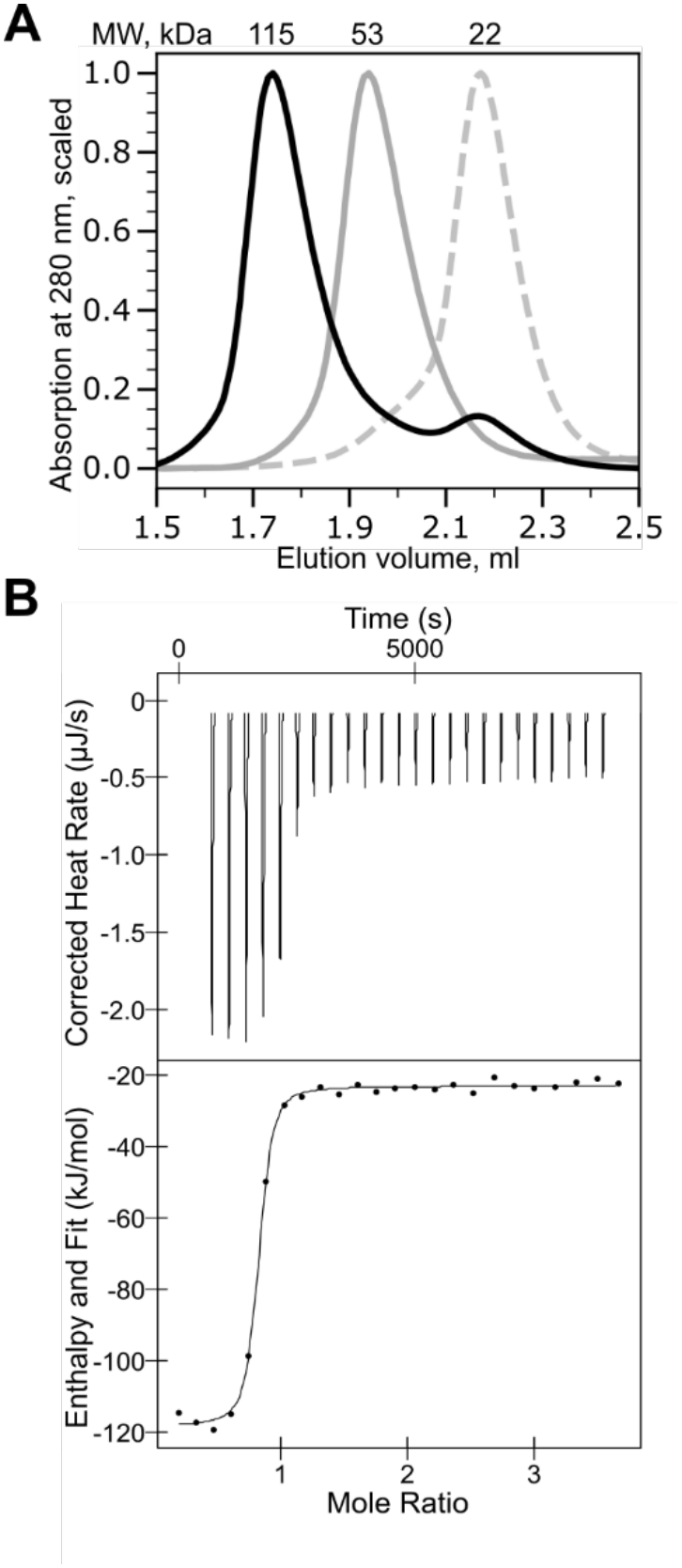
Biochemical characterisation of Nap1-NagR interaction. (**A**) Analytic gel filtration chromatogram of full-length NagR with Nap1. The elution profile of the aptamer is shown as a grey dashed line, NagR as a grey solid line and the Nap1-NagR complex as a black solid line. Molecular weight estimates were derived from calibration runs. (**B**) ITC measurement traces of full-length NagR with Nap1.

**Table 1.** Binding affinities and thermodynamic parameters of Nap1 and NagR variants.

| **Interaction partners** | ***K*<sub>D</sub> [nM]** | **n** | **ΔG [kJ/mol]** | **ΔH [kJ/mol]** | **-TΔS [kJ/mol]** |
|---|---|---|---|---|---|
| **NagR-WT +<br>Nap1** | 12.2 ± 5.6 | 0.8 | -45.4 ± -1.4 | -93.9 ± 3.8 | 48.5 ± 5.2 |
| **NagR-DBD +<br>Nap1** | 56.8 ± 39.1 | 0.5 | -42.0 ± 2.3 | -84.9 ± 2.7 | 43.2 ± 5.1 |
| **NagR-WT +<br>Nap1-A8C** | 86.6 ± 33.4 | 0.5 | -40.5 ± 1.1 | -97.8 ± 11.1 | 57.4 ± 12.2 |
| **NagR-WT +<br>Nap1-U22A** | 79.6 ± 26.0 | 0.5 | -40.6 ± 0.8 | -62.8 ± 2.8 | 22.2 ± 2.3 |
| **NagR-E37A + Nap1** | 14773.3 ± 4073.8 | 0.5* | -27.6 ± 0.8 | -56.5 ± 12.4 | 28.9 ± 13.2 |
| **NagR-E42A + Nap1** | 331.5 ± 138.9 | 0.5 | -37.2 ± 1.1 | -60.4 ± 9.3 | 23.2 ± 10.3 |
| **NagR-I46A + Nap1** | 1869.7 ± 486.7 | 0.5* | -32.8 ± 0.6 | -57.6 ± 1.0 | 24.9 ± 0.6 |
| **NagR-M49A + Nap1** | 59.1 ± 46.7 | 0.4 | -41.9 ± 2.3 | -87.2 ± 6.1 | 45.3 ± 6.0 |
| **NagR-R66A + Nap1** | 1019.2 ± 500.4 | 0.5* | -34.4 ± 1.1 | -86.1 ± 27.7 | 51.8 ± 28.8 |

\* n could not be determined from measurements and was manually fixed to 0.5.

The regions of the NagR-DBD that participate in the interface include helix α2, the α2-to-α3 loop, as well as the first half of α3. In addition, the β-hairpin that constitutes the wing of the wHTH fold also contributes to the binding interface (Supplementary Fig. S10B). Interestingly, the segments in NagR-DBD responsible for aptamer binding overlap considerably with those responsible for DNA binding in NagR and other wHTH-containing proteins (33, 66). At the level of individual interactions, three structural regions important for binding can be identified, which are centred either on NagR residues Arg66 or Arg48 or Nap1 nucleotide G21 (Fig. 4A). A first interaction patch is formed around the tip of the β-hairpin that forms the wing of the wHTH fold (Fig. 4B). In this patch, Arg66 and neighbouring Lys68 and Gly69 form polar interactions with the phosphate groups of nucleotides A14 and G15.

**Figure 4.**
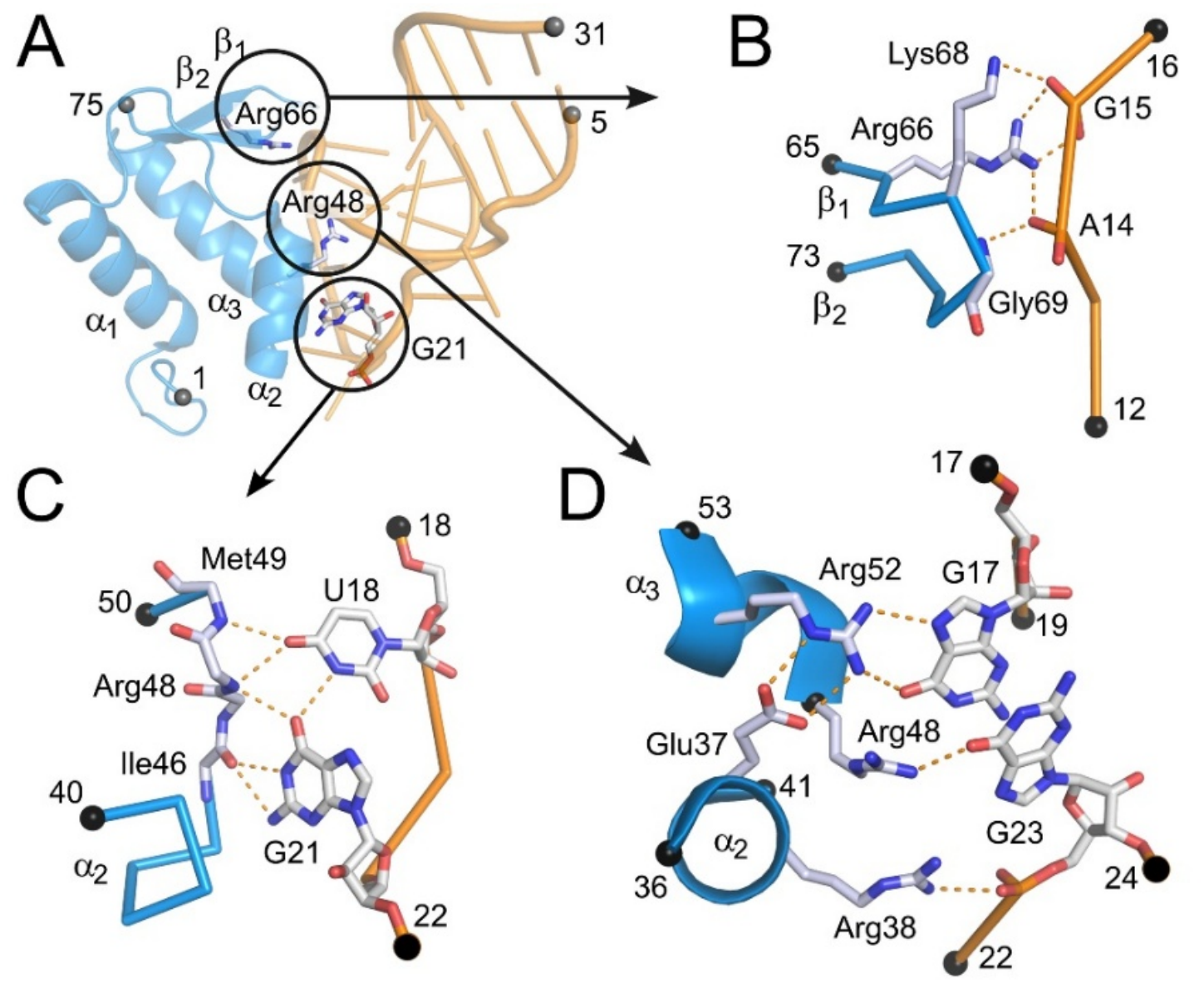
Details of the Nap1 – NagR-DBD interaction. (**A**) Cartoon representation of the complex highlighting three regions of interest. (**B**) Interactions formed between Arg66 and surrounding residues with the phosphate groups of nucleotides A14 and G15. (**C**) Interactions formed between the nucleobases of U18 and G21 and protein main chain atoms from NagR-DBD. (**D**) Amino acid side chain-nucleobase interactions formed between Arg48 and surrounding residues with Nap1 nucleotides G17 and G23.

A second interaction patch is centred on the Nap1 nucleotide G21 and neighbouring nucleotide U18 (Fig. 4C). U18 and G21 are part of the UUCG tetraloop-like sequence. The nucleobases of U18 and G21 form hydrogen bonds with main chain atoms of residues Ile46, Arg48 and Met49. The latter three amino acids are either located in the loop that interconnects helices α2 and α3 (Ile46) or in the first helical turn of α3 (Arg48, Met49). The patch also involves the side chain of the adjacent residue Glu42, which hydrogen bonds to the 2’OH group of G21 (Supplementary Fig. S11). Because of the absence of direct nucleobase–side chain contacts in this and the previous interaction patch, these patches are expected to contribute only indirectly to the specificity of the Nap1 – NagR-DBD interaction.

The third interaction patch around residue Arg48 is the only area where direct amino acid side chain-nucleobase interactions can be found (Fig. 4D). This patch extends over three arginine residues, namely Arg38, Arg48 and Arg52. Of all residues, Arg38 and Arg48 contribute the largest surface area to the interface (Supplementary Fig. S10). While the side chain of Arg38 contacts solely the phosphate group of G23, Arg48 forms a hydrogen bond with the guanine nucleobase of G23, and Arg52 forms a bidentate interaction with the nucleobase of G17 (Fig. 4D). The patch also includes Glu37 and adjacent residue Ser36. Glu37 forms a salt bridge with Arg52, and this salt bridge is likely important for the proper positioning of Arg52. Ser36 contacts the sugar-phosphate backbone of Nap1 (Supplementary Fig. S11). Since this patch includes direct amino acid side chain-nucleobase interactions, it plays a prime role in the specificity and selectivity of the Nap1 - NagR-Dap1 interaction.

At present, it is not clear whether, in the context of full-length dimeric NagR, additional interactions are formed between Nap1 and other NagR domains such as the two EBDs present in dimeric NagR or the DBD from the second NagR monomer. Our binding affinity data suggest that if these contacts exist, they are not expected to be very extensive since NagR-DBD binds Nap1 with only a five-fold lower affinity than full-length NagR (Table 1).

### Mutational analysis of the NagR-Nap1 interaction

A detailed mutational analysis was performed to evaluate the functional importance of the individual interactions observed in the Nap1 – NagR-DBD complex. We generated both Nap1 aptamer variants in which individual nucleotides were replaced and full-length NagR mutants with single amino acids exchanged to alanine. Complex formation was probed by AGF, ITC and reporter gene assays (Fig. 5, Table 1, Supplementary Figs. S9 and S12).

**Figure 5.**
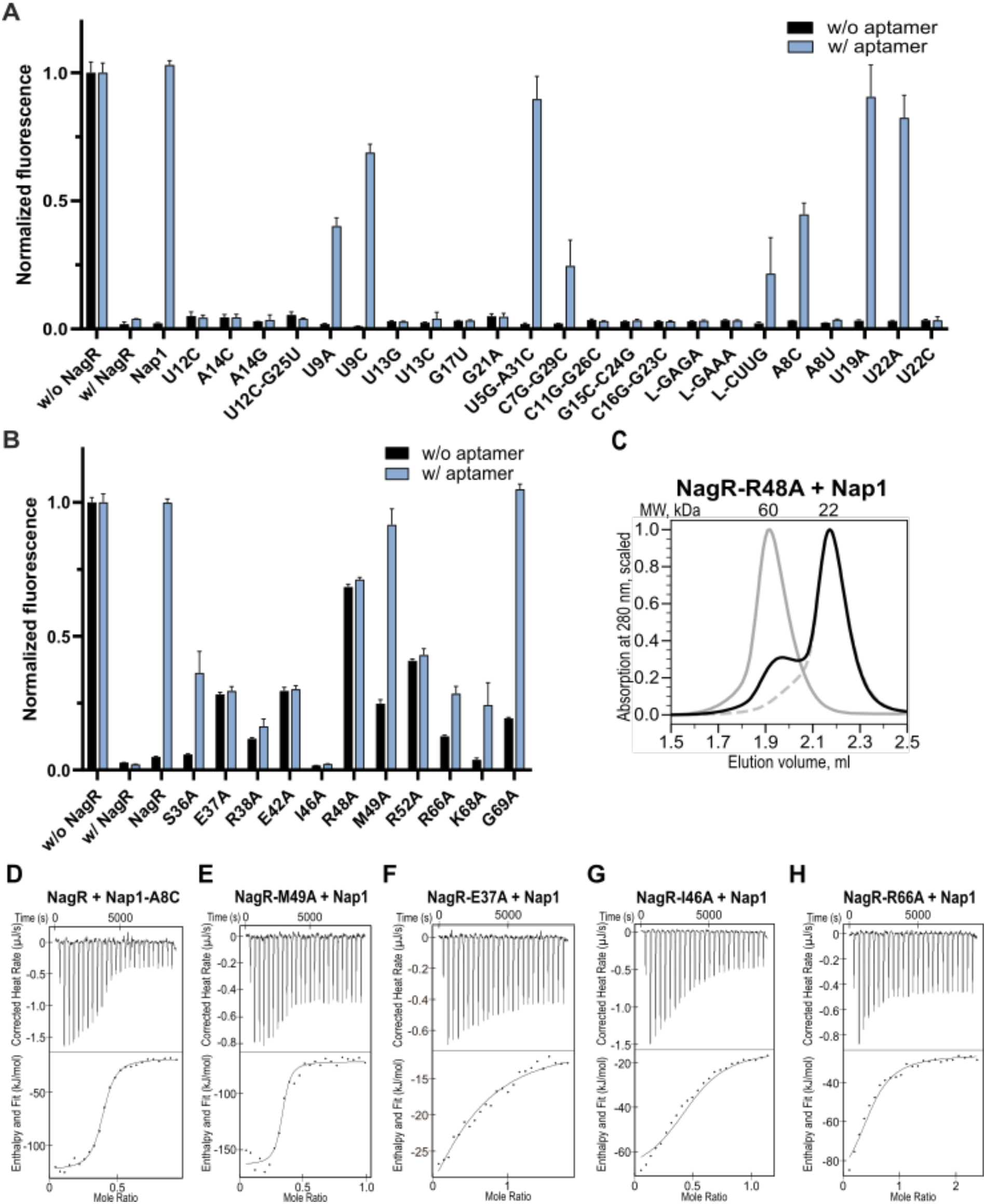
Mutational analysis of the Nap1 – NagR-DBD interface. Substitutions in the Nap1 aptamer (**A**) and NagR point mutants (**B**) probed using a GFP reporter gene assay. Black bars (w/o aptamer): no aptamer expression, blue bars (w/aptamer): aptamer expression. w/o NagR: cells carrying a reporter plasmid missing NagR (maximum GFP expression), w/NagR: cells carrying a reporter plasmid expressing NagR (maximum GFP repression), n=3. (**C**) AGF chromatogram of NagR-R48A variant with Nap1. (**D**) to (**H**) ITC measurements performed with Nap1 and NagR variants.

We investigated five Nap1 mutations to probe the importance of the Watson-Crick base pairs identified in the structure. This was achieved through isosteric replacements, namely by swapping the four C:G base pairs C7:G29, C11:G26, C24:G15 and C16:G23 to G:C and replacing the U5:A31 base pair with a G:C base pair. Whereas the two base pairs within the stem P1.1 (U5:A31 and C7:G29) can be substituted and swapped without any loss of regulation, the base pairs within or close to the binding pocket cannot be replaced (Fig. 5A). This behaviour is to be expected for the C16:G23 base pair since the nucleobase of G23 directly contacts the side chain of Arg48 (Fig. 4D). The nucleobases of base pairs C11:G26 and G15:C24 are however not involved in any interactions with NagR-DBD, and at the same time, base swapping in these pairs should not alter the overall fold of Nap1. However, the observed loss in regulatory activity hints that these nucleotides might impact the exact positioning of neighbouring nucleotides through stacking interactions and indirectly affect the Nap1-binding behaviour.

Substitutions of nucleotides involved in non-canonical interactions were not tolerated in most cases. This includes four mutations affecting the base triplet (U12C, A14C, A14G, U12C:G25U; Fig. 5A), all of which are non-functional. The same applies to the outward-facing nucleotide U13 (mutant variants U13C and U13G) and the unpaired G17 (variant G17U). Replacing U13 likely affects the fine structure of Nap1. The N3 imino group of U13 forms a hydrogen bond with a phosphate oxygen atom of C16 (Supplementary Fig. S11). Because of the loss of an imino proton at the N3 position upon a U to C mutation, this hydrogen bond cannot be formed in the mutant. Also, replacing U against G very likely generates sterical clashes between the larger purine nucleobase and the sugar-phosphate backbone of nucleotides G15 and C16. The nucleobase of G17 forms a bidentate interaction with the side chain of Arg52 (Fig. 4D). Substituting G against U will abrogate this interaction in agreement with the observed loss in activity in variants U13C, U13G and G17U. Substituting U9 against adenosine reduces but not completely abrogates the regulatory activity of Nap1. The detrimental effect on protein binding, however, is smaller when U9 is replaced by cytidine (Fig. 5A). U9 is located at a distance to the interaction interface and its nucleobase stacks against the nucleobase of U11.

As mentioned above, nucleobases from the GUUCGU hexaloop directly contact NagR-DBD residues (Fig. 4C). To confirm this, the central UUCG sequence was replaced with three other segments, and this resulted in a complete loss of regulatory activity (L-GAGA, L-GAAA, L-CUUG, Fig. 5A). Five additional variants that emerged during the SELEX process were also examined, and three of them remain regulatory active (A8C, A8U, U19A, U22A; U22C Fig. 5A). They will be discussed further below.

Eleven NagR residues that participate directly or indirectly in polar interactions with Nap1 were individually mutated to alanine. The assessment of the regulatory activities of the mutant variants were supplemented by binding affinity measurements. Substituting amino acids that are part of the first interaction patch shows a reduced Nap1-binding affinity for variant R66A (K_D_ ≈ 1000 nM) and no change in affinity for variants K68A and G69A (Table 1, Fig. 5, Supplementary Fig. S12). This is in agreement with the crystal structure of the complex, since of the three residues, Arg66 forms the highest number of polar interactions with Nap1 (Fig. 4B). This is also reflected in the *in vivo* reporter gene assay, where variant G69A displays close to wild-type behaviour and variant R66A a considerably reduced induction by Nap1 (Fig. 5B). Interestingly, in this assay, mutant K68A behaves more similarly to R66A than to G69A in contrast to what is seen in the AGF experiments.

A second set of NagR variants addressed residues that are part of or are close to the second interaction patch (E42A, I46A and M49A). In AGF, only I46A displayed a clearly reduced affinity to Nap1 (Supplementary Fig. S12). ITC experiments revealed an ∼ 150-fold reduction in Nap1-binding affinity (K_D_ ≈ 1700 nM) for the I46A variant, whereas a less than 30-fold reduction in affinity is observed for variant E42A (K_D_ = 300 nM) and almost no reduction in the case of the M49A mutation (Table 1, Fig. 5, Supplementary Fig. S9). The reporter gene assays show that both variants E42A and I46A can no longer be bound by Nap1 whereas M49A can be bound (Fig. 5B). However, in contrast to I46A, which fully represses reporter gene transcription in the absence of the aptamer, only a partial repression is observed in case of variants E42A and M49A. This behaviour can be explained by a reduced DNA operator-binding affinity of the latter two variants. The structure of the Nap1 – NagR-DBD complex shows that the side chain of Glu42 forms a hydrogen bond with the ribose oxygen O2’ of G21 (Supplementary Fig. S11). In contrast, the side chain of Ile46 is not involved in any direct contacts with Nap1 (Fig. 4C). Ile46 is located in the loop connecting helix α2 to α3 and its side-chain helps to anchor the loop to the hydrophobic core of NagR-DBD. Removal of the side chain of Ile46 might therefore destabilise the loop and hence indirectly the interaction with Nap1.

Mutating any of the arginine residues Arg38, Arg48 and Arg52 present in the third Nap1-NagR interaction patch completely abolishes the ability of NagR to interact with Nap1 as probed by AGF (Fig. 5C, Supplementary Fig. S12). Variant E37A also shows significantly reduced binding to Nap1 on AGF, in agreement with a 1000-fold reduction in Nap1-binding affinity as measured by ITC (K_D_ > 10 µM; Fig. 5, Table 1). Moreover, all these NagR variants can no longer become derepressed by Nap1 as shown in the *in vivo* reporter assay. (Fig. 5B). NagR variants R48A and R52A and to a smaller extent also variants E37A and R38A fail to fully repress reporter gene expression likely due to reduced DNA operator-binding affinity. The importance of these residues for DNA binding by NagR has been noted before (33, 67, 68). In addition, the S36A variant that is adjacent to Glu37 displays wild-type-binding behaviour in AGF but a reduced induction potency in the *in vivo* reporter gene assay.

The lack of Nap1 binding of most of the above variants is in agreement with the observed interaction patterns/structural properties revealed by the Nap1 – NagR-DBD crystal structure. These residues, with the exception of Ser36 and Glu37, contribute the largest part of the interaction interface and directly (Arg38, Arg48 and Arg52) or indirectly (Glu37) participate in side chain-specific interactions with Nap1 (Fig. 4D, Supplementary Fig. S10). The loss of affinity and activity of variant E37A is likely caused by the loss of the salt bridge formed with Arg52. This should destabilise the side-chain orientation of the latter and thereby the interaction of variant E37A with Nap1 (Fig. 4D). The reduced activity of the S36A variant is in agreement with the loss of a hydrogen bond that is formed between the side chain of Ser36 and an oxygen atom from the phosphate group of U12 (Supplementary Fig. S11).

Taken together, these data highlight that substitution of only a few key residues leads to clear interaction deficiencies as monitored by AGF experiments. This holds true for residues Glu37, Arg38, Arg48 and Arg52. These include the only two residues that form direct side chain-nucleobase interactions (Arg48 and Arg52). Moreover, the reporter gene assay shows that reductions in binding affinity larger than 30-fold impede induction of NagR by Nap1 (Glu37, Glu42, Arg38, Ile46, Arg48 and Arg52).

### NGS analysis reveals position diversity and sequence variations of Nap1 binding motif

The significance of individual nucleotides of the aptamer for complex formation can also be interpreted from their variability during the selection process. To assess this, all SELEX rounds were analysed by next-generation sequencing. As a first step, we quantified the abundance of the 21-nucleotide-long Nap1-binding motif (A8-A29) in the enriched sequences and tracked the motif frequency across individual selection rounds (red line in Fig. 6A). During motif tracking, we allowed for two mismatches to occur within the 21 nucleotides. After four rounds of selection, the proportion of sequences containing the Nap1 motif began to increase steadily, reaching a peak around round 9. Notably, no decrease in abundance was observed when selection stringency was increased by reducing the protein concentration, although the overall fraction of eluted RNA decreased markedly at this step. In contrast, changing elution towards specific elution using the natural effector had a significant impact on the abundance of Nap1-containing sequences, followed by a recovery in round 12. This trend is consistent with the corresponding changes observed in the SELEX elution profile. The ranking of the Nap1 motif among all unique sequences in each round is indicated at each data point, reflecting its relative dominance among the enriched pool right after the first selection rounds.

**Figure 6.**
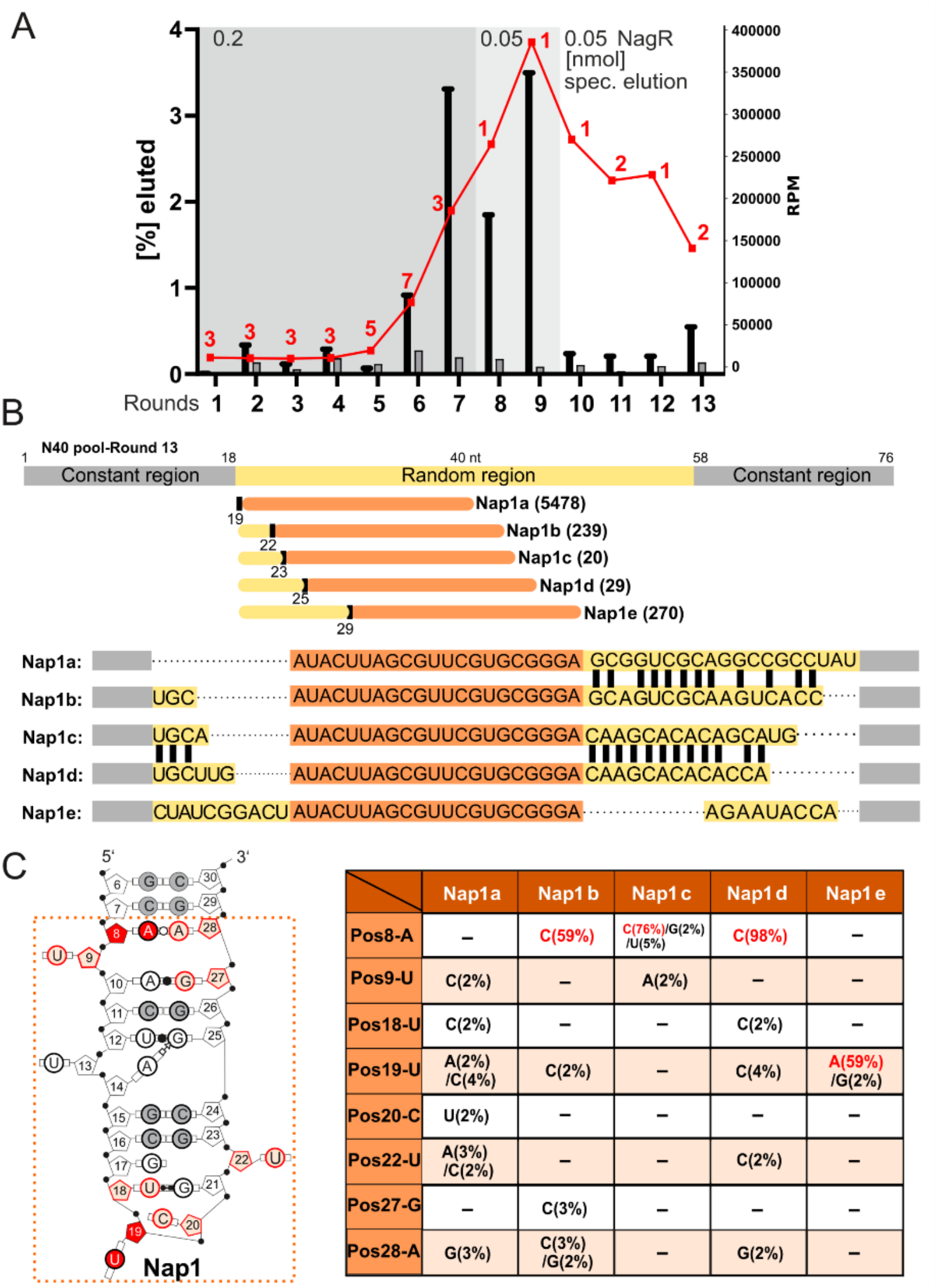
Positional diversity and sequence variation of the Nap1 aptamer during SELEX. (**A**) Enrichment profile of the Nap1 motif across all SELEX rounds (black bar: eluted RNA, gray bar: background, for details see Figure 1). The red line chart shows the normalised read count (reads per million, RPM) for Nap_1a across selection rounds. The numbers indicate the abundance rank of each exact target sequence containing Nap1 motif among all unique sequences in the corresponding SELEX round based on RPM (rank 1 equals to highest abundance). (**B**) Positional diversity of the Nap1 binding motif within the randomised region of the SELEX pool. The binding motif of Nap1 (highlighted in orange) was identified at five distinct starting positions within positions 19–29 (Nap1a-e) and is associated with variable flanking sequences (highlighted in yellow). The numbers indicate the read counts of each motif variant identified in round 13. Constant regions are shown in grey. (**C**), Sequence variation within the Nap1 binding motif among variants Nap1a–e in round 13. The nucleotide variants relative to the reference Nap1 sequence are highlighted either in red or outlined in red on the secondary structure of the aptamer (left). The table (right) summarises the percentage of each nucleotide variation relative to the reference Nap1 sequence across all five identified motif variants.

Interestingly, we observed a positional diversity of the 21-nucleotide-long motif (marked in orange in Fig. 6B) within the randomised region. Five distinct positions were identified in round 13, originating from different starting positions ranging from nucleotide positions 19 to 29 (Nap1a-e). Thereby, the read counts for the respective variants vary considerably (5478x for Nap1a and only 20x for Nap1c). A comparison of the flanking regions suggests that they originated from three distinct sequences (Fig. 6B). To evaluate the functional influences of positional diversity, we tested Nap1e originating from position 29 in an *in vivo* assay. It showed similar regulation as AU11.1 which was the parental candidate of Nap1 (Supplementary Fig. S13). The reduced activity compared to Nap1 is likely attributable to altered folding of the Nap1 motif with flanking sequences in the cellular context.

Despite the differences in flanking sequences, all variants retain the conserved Nap1 motif almost completely, suggesting that it plays a key role in ligand recognition and enrichment during the selection process (Fig. 7C). This is particularly evident when examining the frequency of sequence variation at each position compared to the Nap1 motif more closely. The found motif variants contained a maximum of two substitutions. Only two of the 21 positions of the motif show any significant base substitutions. C was found very frequently at position 8 (A8C), and A at position 19 (U19A). Minor exchanges (2-4% frequency) were found at positions 9, 18, 20, 22, 27 and 28 (Fig. 7C). We tested some of these substitutions *in vivo* (Fig. 5A). The exchange of A8C was tolerated. Activity was reduced but clearly visible. In contrast, the A8U mutation resulted in a complete loss of activity. U19A, however, showed the same activity as Nap1. Interestingly, Nap1-U22A completely retained activity, whereas U22C was not tolerated at all. This is mirrored by AGF experiments, which show that the variants Nap1-A8U and Nap1-U22A interact with NagR similarly to Nap1 (Supplementary Fig. S14).

**Figure 7:**
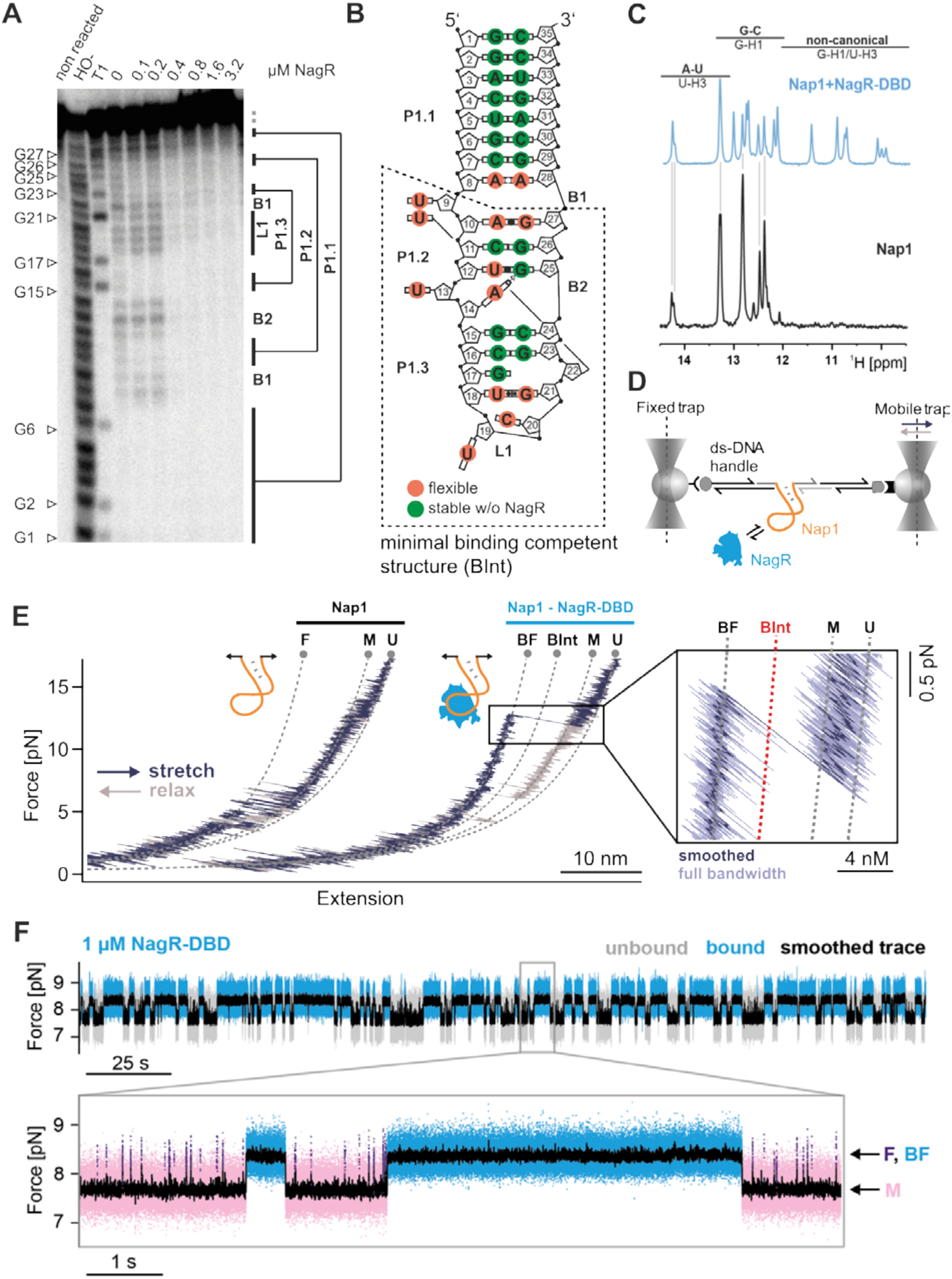
Investigation of the structural stability of the free and protein-bound forms of Nap1. A) In-line probing of Nap1 (5’-γ-^32^P-ATP-labeled) with increasing concentrations of full-length NagR (0 – 3.2 µM). B) 2D structure of Nap1: flexible (orange) and stable (green) regions of the unbound aptamer are indicated with coloured circles, as derived from in-line probing. C) Imino region of ^1^H-1D HSQC spectra of Nap1. The spectrum of 100 µM Nap1 (black) is compared with that of 100 µM Nap1 + 100 µM NagR-DBD (blue). Regions typical for U and G imino resonances in different hydrogen bonding arrangements are indicated. Grey lines connect resonance that do not shift upon addition of NagR-DBD. Both measurements were done at 10°C with 2 mM MgCl_2_. D) Schematic representation of the optical tweezers setup, in which Nap1 is tethered between two silica beads via hybridisation to dsDNA handles. E) Representative force ramp traces of Nap1 (left) vs Nap1+NagR-DBD with zoom-in (right). For clarity, the traces were offset along the extension axis to enable side-by-side comparison. The identified intermediate states were fit (dashed lines) using the Worm-Like Chain (WLC) model (see Methods). F) Exemplary equilibrium trace at constant trap position with 1 µM NagR-DBD in solution. The zoom-in shows data assigned to three states (F, BF, and M) via Hidden Markov Model analysis (HMM; see Methods).

### The free aptamer is largely unstructured

We used a combination of in-line probing, NMR and single-molecule force spectroscopy (SMFS) measurements to assess the structural stability of the free and protein-bound forms of the aptamer as well as binding kinetics (Fig. 7). In-line probing shows that the free Nap1 exhibits a defined cleavage pattern that corresponds to the secondary structure derived from the crystal structure (Fig. 2B, 7A & 7B). In the absence of protein, large parts of the aptamer are highly flexible. These parts correspond to the binding pocket. Only the 7 nt long closing stem and the two Watson-Crick G:C base pairs 15-24 and 16-23 are protected from cleavage. Nucleotides not involved in Watson-Crick base pairing exhibits spontaneous cleavage (A8-A14, U18-U22, G27-A28, Fig. 7A lane 4-6 and marked in orange in Fig. 7B,). The unpaired G17 as well as G25 are not flexible even before binding to NagR indicating an integral role in structure formation. Upon ligand addition, substantial changes in the cleavage pattern occur (lane 7-10). The entire aptamer is stabilised, and no spontaneous self-cleavage occurs (Fig. 7A). The stabilisation of the Nap1 structure upon NagR binding is further supported by NMR spectroscopy (Fig. 7C). The imino proton spectrum of Nap1 in its free form contains only narrow signals with shifts typical for imino protons from U and G nucleotides involved in canonical Watson-Crick base pairs. 2D-^1^H, ^1^H-NOESY experiments allow the assignment of these signals to the A-form double helix in the terminal stem (Supplementary Fig. S15 and S21). Thus, the remainder of the RNA appears to be largely unstructured in the absence of protein. Upon NagR binding additional imino proton signals appear with chemical shifts both in the Watson-Crick and in the non-canonical region in line with the formation of novel base pairing interactions induced by protein binding in addition to the terminal stem (Fig. 7C).

These findings are further supported by SMFS measurements, in which the Nap1 aptamer was tethered between two DNA handles attached to micron-sized beads and mechanically stretched using optical tweezers (Fig. 7D, (48)). Representative force–extension curves (Fig. 7E) show unfolding of both the unbound aptamer (left) and the NagR-DBD-bound complex (right) from the folded to the fully unfolded state. In the absence of NagR-DBD, Nap1 undergoes dynamic unfolding/folding transitions at low forces of approximately 5 pN. In contrast, NagR binding strongly stabilizes the aptamer, shifting unfolding to substantially higher forces of approximately 13 pN (additional sample traces are shown in Supplementary Fig. S16).

Closer inspection of the NagR-DBD-bound force–extension trace (inset in Fig. 7E, right) reveals a partially unfolded intermediate, BInt, that is populated repeatedly before complete unfolding. Because BInt readily transitions back to the fully folded, protein-stabilised state, NagR remains bound in this intermediate. In addition, both the bound and unbound forms populate an additional intermediate, M, which undergoes rapid equilibrium transitions with the fully unfolded state U at 12.5 pN. The lengths of the unfolded RNA segments were assessed by contour length fits (dashed lines; Supplementary Table S6). The contour length of BInt is consistent with a remaining folded RNA segment corresponding to the region highlighted by the dashed box in Fig. 7B. Moreover, the measured contour-length difference between the folded and fully unfolded states (14.3 ± 0.6 nm) agrees well with unfolding of the 27 nucleotides contained in the shortened Nap1 construct (residues 5-31) used in the experiments.

SMFS further enables direct observation of NagR binding and dissociation in real time. Fig. 7F shows a representative equilibrium trace recorded at constant trap position, corresponding to an average force of approximately 8 pN, in the presence of 1 µM NagR-DBD. Over the 250s recording, numerous transitions between distinct conformational and binding states are observed. An enlarged section of the trace resolves the unbound folded state F (purple) and the NagR-DBD-bound folded state BF (blue), which are readily distinguished by their characteristic lifetimes, consistent with the strong stabilisation of the folded aptamer upon protein binding. Note that at the force used for these equilibrium measurements (∼ 8 pN), the unbound RNA does not predominantly transition to the fully unfolded state U, but instead populates the intermediate state M (pink).

NagR-DBD binding and unbinding rates were determined from the corresponding state dwell-times (see Methods and Supplementary Fig. S16). Extrapolation of the force-dependent rates to zero force yielded a binding rate constant of 53 s^-1^ µM^-1^ and an unbinding rate constant of 0.75 s^-1^. These values correspond to a K_D_ of approximately 14 nM, in good agreement with the ITC measurements reported in Table 1. Notably, the force-dependence of the NagR-DBD binding rate closely follows the force-dependent folding probability of Nap1 (Supplementary Fig. S16), indicating that productive NagR binding requires formation of the P1.1 stem. This suggests that P1.1 folding generates the binding-competent RNA conformation recognised by NagR.

### Nap1-NagR *versus* Dap1-DasR

Recently, the structure of the DasR-binding RNA aptamer Dap1 in complex with the NagR homologous repressor DasR was published (31). The structure shares many similarities with the Nap1 - NagR-DBD complex (Fig. 8A-B). In both cases, the aptamer is primarily recognised by the DBDs of the repressor protein, and residues from equivalent secondary structure elements in the respective DBDs are involved in RNA binding. Both aptamers Dap1 and Nap1 form stem-loop structures (Fig. 8C-E). However, their structures differ considerably with respect to the occurrence of flipped-out nucleotides, the nature of non-Watson-Crick base pairing interactions and the distribution of canonical *versus* non-canonical base pairs in the aptamers. Importantly, they share no detectable sequence homology.

**Figure 8.**
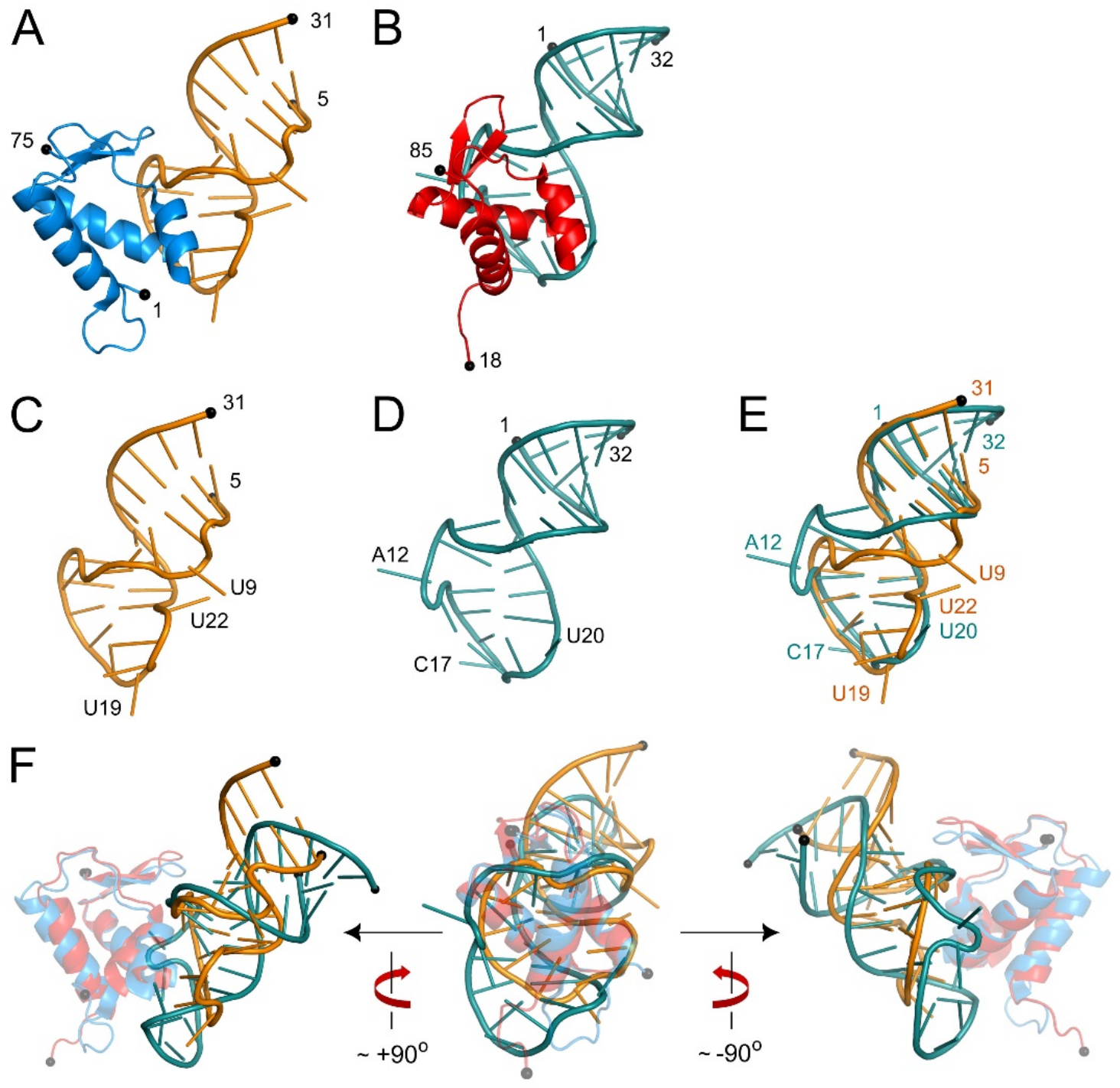
Nap1-NagR binding *versus* Dap1-DasR binding. (**A**) Nap1 (in orange) in complex with NagR-DBD (in blue). (**B**) Crystal structure of Dap1 (in teal) in complex with DasR-DBD (in red) (PDB entry 9I0V, (31)). The orientation of the complexes in (**A**) and (**B**) was chosen such that it corresponds to the aptamer superposition shown in panel E. (**C**) Cartoon representation of Nap1 (in orange). (**D**) Cartoon representation of Dap1 (in teal). (**E**) Superposition of Nap1 and Dap1. The two aptamers can be superimposed with an r.m.s. deviation of 2.9 Å (23 compared nucleotides). (**F**) Superposition of Nap1-NagR and Dap1-DasR based on the best superposition of the DBDs of NagR and DasR. The DBDs are shown in blue and red and are transparent. The DBDs of DasR and NagR can be superimposed with an r.m.s. deviation of 2.0 Å (65 compared CA positions).

In both structures, the DBDs of NagR and DasR bind onto the major groove side of the aptamers and to a platform that is formed by the loop segment and the transition region that interconnects the stem and loop regions in the stem-loop-like RNA structures. Although most interactions occur *via* the major groove of the RNA duplex, the β-hairpin in the wHTH fold of the DBDs reaches over the phosphodiester-sugar backbone towards the minor groove of the aptamers. Overall, the positioning of the DBDs with respect to the RNA aptamer mirrors the DNA-operator site recognition by NagR or other GntR repressors in both cases (31).

When superimposing the complexes based on the orientation of the DBDs, it becomes apparent that the DBDs of NagR and DasR bind to slightly different regions of the aptamers (Fig. 8F). This is also apparent when superimposing the aptamers as a reference point (Supplementary Fig. S17) In the Nap1-NagR complex, the DBD binds closer to the loop region of the aptamer, whereas in the Dap1-DasR complex a more central region is being recognised.

The DBDs of NagR and DasR have evolved to bind with high affinity to double-stranded DNA operator sites. This is achieved by a dimeric, symmetry-matched binding mode that combines major-groove base-specific interactions with minor-groove and backbone contacts. However, the canonical DNA B-form duplex structure differs significantly from that of the canonical A-form RNA structure with respect to the widths and accessibilities of the major and minor grooves. In order for protein-RNA binding to mirror protein-DNA binding, the A-form RNA duplex structure has to be significantly distorted *via* the introduction of base pair mismatches and bulges (69). This is also the case in Dap1 and Nap1. However, at the atomic level, Dap1 and Nap1 solved this conundrum quite differently.

We used AlphaFold3 to generate models of the Nap1 – NagR-DBD complex and investigated whether the structure of the complex could have been anticipated using modern AI-based prediction tools (https://alphafoldserver.com/) (70). Superficially, the predicted models do resemble the experimental structure. Similarly to the experimental structure, the NagR-DBD displays the wHTH fold and interacts with Nap1 using a similar surface consisting of the β-hairpin as well as helices α2 and α3 (Supplementary Fig. S18). Nap1 forms a stem-loop-like structure, and the GUUCGU hexaloop is positioned at the apical tip of Nap1.

Overall, however, the models display severe limitations. Contrary to the experimental structure, the NagR-DBD is positioned onto the surface of Nap1 in an orientation that is rotated by about 180° along an axis perpendicular to the main Nap1 axis. This holds true for all five models generated by AlphaFold3. Also, the UUCG sequence in the apical hexaloop adopts in all models a canonical UUCG tetraloop conformation and not the severely different conformation seen in the experimental structure (Supplementary Fig. S7). Hence, in all five models, the nucleotide U19 points in a different direction. In addition, about 50% of all bases are paired incorrectly in all five models. As a result of the wrongly oriented NagR-DBD, none of the position-specific interactions between Nap1 and NagR-DBD is reproduced in the AphaFold3 models. Hence, the predicted models do not explain any of the functional data reported in the present study and would have not been useful for instance in guiding mutation experiments to characterize the RNA-protein interface.

AlphaFold3 not only generates models but also predicts confidence scores that may be used to assess the reliability of the predicted models. These scores are disturbingly high for all predicted models. In model one, the pLDDT values are greater than 90 for almost all residues and nucleotides suggesting that each position and its immediate surrounding have been accurately modelled (Supplementary Fig. S18). This also holds true for the residues and nucleotides lining the protein-aptamer interface. The presumed accuracy of the binding interface is further indicated by the predicted align errors (pAEs). These insinuate that all short- and long-range interpositional distances across the interface are associated with very low errors (Supplementary Fig. S18). In the present case, however, the predicted confidence scores are strongly misleading considering the inaccuracies of the predicted models as highlighted by the wrong orientation of the NagR-DBD.

## DISCUSSION

Engineered regulatory RNA aptamers have emerged as versatile tools for constructing RNA-based genetic circuits. In this study, we developed an RNA aptamer that regulates NagR-controlled gene expression by preventing NagR from binding to its cognate *nagO* operator sequence.

The aptamer Nap1 has a 21-nucleotide-long binding motif (A8-A28) that forms a distorted stem-loop-like structure. The binding motif is anchored on a closing A-form double-helical stem P1.1 whose length and sequence does not affect protein binding. Besides being stabilised by three Watson-Crick GC base pairs, the stem-loop-like structure also contains several non-canonical interactions, namely two purine-purine base pairs as well as a base triplet. At the tip of the hairpin, the aptamer contains an unusual GUUCGU hexaloop. This hexaloop contains a UUCG tetraloop sequence motif. However, its conformation considerably differs from that usually seen in the canonical stable UUCG tetraloops. A further hallmark of Nap1 are four looped-out uridines. These combined features define the structure of the Nap1 aptamer.

The arginine residues Arg38, Arg48 and Arg52 of NagR dominate the RNA-protein interaction. Substituting any of these residues abolishes Nap1 binding as probed by AGF. Of all Nap1 residues, Arg38 and Arg52 are the only two amino acids that participate in direct protein side chain-nucleobase interactions (with G17 and G23). These interactions represent key determinants of the selectivity and specificity of the Nap1-NagR complex formation. An analysis of further alanine substitutions not only shows that additional residues also contribute to the binding affinity of the complex but that a reduction of the Nap1-NagR binding affinity from K_D_ = 12 nM in wild-type NagR to K_D_ = 330 nM in variant E42A (∼30-fold reduction in affinity) suffices to abolish the ability of Nap1 to derepress NagR-controlled gene expression in an *in vivo* reporter assay. Conversely, a 5-fold reduction in affinity observed for variant M49A does not impede the activity of the Nap1-NagR complex. These analyses show that even moderate reduction in affinities (∼30-fold) drastically affects the *in vivo* regulatory activity of the aptamer.

When testing the contributions of individual nucleobases to the Nap1-NagR complex formation, a more nuanced picture is obtained. Swapping the canonical C16:G23 base pair isosterically to a G16:C23 base pair completely abolishes the activity. This is in full agreement with the formation of a side chain-nucleobase interaction between Arg48 and G23, which will be abolished when either substituting G23 with cytidine or Arg48 with alanine. However, also in a number of additional G:C base pair swaps, we observe a loss in activity although these don’t directly participate in protein-aptamer interactions (C11G-G26C and G15C-C24G). The same holds true when replacing some of the non-canonical base pair interactions (A8U, A14C, A14G). Mutational analysis of the *trans*Watson-Crick/Watson-Crick base pair A8-A28 revealed a complete loss of function for the A8U mutation and a reduced activity for A8C, both which were present in the SELEX pool (5% U and 98% C). These activity differences are likely governed by varying degrees of isostericity to the wild type (Supplementary Fig. S19). According to the RNA Basepair Catalog, tWW A-C are more isosteric to A-A than to A-U pairs (60, 71). This originates from differences in the hydrogen-bonding capacity (two vs. three H-bonds) and a significant divergence in C1’-C1’ distance (13.5 Å for tWW A-A vs. 11.1 Å for tWW A-U) (45) which alters the phosphate backbone geometry. Together with Watson-Crick A10:G27 A8:A28 provides the spatial architecture and stabilization required for the U12:G25:A14 base triplet. These findings show that, as expected, many of the intramolecular Nap1 interactions indirectly contribute to the affinity of the complex by stabilising and fine-tuning the binding-competent conformation of Nap1.

In-line probing, NMR spectroscopy, and SMFS consistently indicate that binding of NagR substantially stabilises Nap1 and increases its structural rigidity. From the SMFS data shown in Fig. 7F, the free-energy difference between states F and M can be estimated to be approximately 2.5 k_B_T. This corresponds to a folded-state population of only about 90% at zero force for Nap1 (shortened stem construct 5–31), highlighting its inherent conformational flexibility. This interpretation is further supported by both NMR and in-line probing experiments, which revealed a pronounced increase in the number of canonical and non-canonical base pairs upon NagR binding. These observations suggest that, in the absence of NagR, substantial parts of the aptamer remain conformationally dynamic or only transiently structured, whereas interaction with NagR stabilizes additional base-pairing interactions. In particular, complex formation appears to promote the organisation of the non-canonical base pairs within the lower region of the RNA. Further insight into the NagR-binding region is provided by the contour-length measurements of BInt, a partially unfolded state that retains bound NagR. The extent of RNA remaining folded in this state suggests that BInt may represent the structural core of a minimal NagR-binding Nap1 construct.

AI-based structure prediction tools such as AlphaFold3 are gaining increasing importance not only for the prediction of structures but also for studying structure-function relationships. This raises the question of whether the structure of the Nap1 – NagR-DBD complex could have been anticipated by structure prediction tools and hence whether the present study actually benefited from an experimentally determined crystal structure. We observed that the AlphaFold3 structure predictions did not anticipate any of the intermolecular interactions important for complex formation. In all models generated for the Nap1 – NagR-DBD complex, the DBDs interact with Nap1 *via* a similar surface area to that observed in the crystal structure and *via* the major groove of Nap1. However, the NagR-DBDs are bound in an 180°-rotated orientation in comparison to the experimentally determined structure. As a consequence, none of the observed amino acid-nucleotide interactions is inferred correctly in the predicted structures, despite the fact that the model confidence scores are consistently high. We conclude that the experimentally determined structure was absolutely essential for deriving the detailed structure-function relationships presented in the current study in line with our previous experience (with RNA-protein complexes that were not part of the initial training sets) (31, 72). A plausible explanation for the poor performance of AI is that considerably fewer experimentally determined RNA structures are available for training AI programs than is the case for proteins (73).

The structure of Nap1 – NagR-DBD shares a number of similarities with the structure of the aptamer Dap1 in complex with DasR (31). NagR and DasR are both members of the GntR/HutC family of bacterial repressors. They share a highly conserved wHTH motif in their DBDs that promotes DNA operator and aptamer binding. In both cases, the proteins bind with similar low nanomolar affinities to their respective aptamers, and their major groove interaction with the RNA aptamers resembles the mode of interaction for how GntR members interact with dsDNA(31, 72).

At the level of individual protein residues and nucleotide positions, the structures diverge considerably, however. In case of Nap1, the interaction is located predominantly *via* the tip of the stem-loop-like aptamer structure, whereas in case of Dap1, the interaction occurs more towards the center of the aptamer. Also, the fine details of the backbone trace differ between Nap1 and Dap1. The aptamers bear no resemblance to one another with respect to the distribution of canonical base pairs and the nature of non-canonical base pairs in the loop regions of the structures. This also applies to the occurrence of looped-out nucleotides. However, in both cases, these differences help achieve a common goal, namely, to distort the A-form double helical structure of RNA so that the RNA is able to interact and accommodate wHTH-containing DBDs that emerged from evolution as high affinity binders for B-form dsDNA. Nap1 and Dap1 solved this task using different means and distinctively tweaked each backbone conformation accordingly. Since the DBDs of GntR repressors are structurally quite similar, the sugar-phosphate platforms of Nap1 and Dap1 might open up new opportunities for the structure-based design of aptamers directed against GntR repressors, in general.

The structures of Nap1-NagR and Dap1-DasR are not only quite dissimilar to each other but also to the structure of the aptamer K1 bound to the bacterial repressor TetR(74). While Nap1 and Dap1 exhibit a 1:1 stoichiometry, a single K1 molecule binds to a TetR dimer—specifically, between the two DNA-binding heads. Also in this case, amino acids that are important for DNA binding are also implicated in RNA binding. In NagR and DasR, the DBDs are only loosely attached to the EBDs so that their positioning with respect to the EBDs varies considerably in the effector and DNA-free state (33, 34). In contrast, the conformational flexibility between EBDs and DBDs is thought to be orders of magnitudes lower in TetR-like repressors. It appears that, in case of Nap1 and Dap1, the SELEX selection process favored RNA molecules that fulfilled a single constraint - namely, binding individual DBDs over molecules that fulfilled two constraints: binding and interlinking the DBDs. Because of the lower conformational flexibility, SELEX was able to satisfy both constraints simultaneously in case of TetR since satisfying the two constraints simultaneously didn’t come at an additional cost. Whether in NagR and DasR both DBDs have to be recognised simultaneously by two aptamers for full activity *in vivo*, or whether a single aptamer is sufficient to interfere with operator binding, cannot be determined at this time.

As with K1 and Dap1, also in Nap1, the DBD and its wHTH motif was again the prime epitope against which the aptamer was selected. This is not particularly surprising given the positive surface charge of this region. Furthermore, the subsequent *in vivo* screening system favors aptamers that interfere with DNA binding. This phenomenon was already described when aptamers were developed to target the TATA-box binding protein TBP (75, 76). Initially, only aptamers that recognise the DNA-binding site were identified. Only after masking this site with bound DNA was it possible to select aptamers that also recognize other regions of the protein. DNA-binding proteins therefore appear to be good target structures for selecting RNA aptamers.

NGS analysis supports this as well. Here, we can see that our motif is already among the top 3 after just one round of selection. It remains in the top 10 until a significant enrichment occurs later on. The positional diversity and sequence variation revealed by NGS analysis provide further insight into the structural constraints governing Nap1 motif enrichment. Among the variable positions identified within the Nap1 motif, several nucleotides participate in non-canonical base-pairing interactions that are critical for maintaining the aptamer’s conformation. Notably, substitutions at these positions are generally observed at low frequencies (approximately 2–3%), indicating strong selective pressure to preserve these structurally important residues. These results highlight a key trade-off in aptamer selection between sequence variation and structural functionality. While multiple motif variants can be enriched during selection at sequence level, only those that preserve the correct structural context interactions exhibit robust regulatory activity *in vivo*. This underscores the importance of integrating NGS-based sequence analysis with downstream *in vivo* functional screening to efficiently identify aptamers with both high enrichment and functional performance.

In summary, we have identified and thoroughly characterised an RNA aptamer-protein pair that can be applied in various synthetic RNA biology approaches. It stands out due to its small, well-defined size and its highly efficient and specific binding. As the aptamer binds not only the full-length protein but also the isolated DBD with high affinity and specificity, the NagR-DBD can therefore be fused directly to functional effector domains, including RNA nucleases or deaminases, without retaining the remainder of the regulatory protein. This modular architecture could provide a potential for developing compact synthetic RNA–protein systems for programmable RNA regulation and editing.

## DATA AVAILABILITY

The atomic coordinates and structure factors have been deposited with the Protein Data Bank with accession code 32YL.

## SUPPLEMENTARY DATA

Supplementary Data are available at NAR online.

## AUTHOR CONTRIBUTIONS

B.S. and Y.A.M. conceived the study and acquired funding. L.-M.M., M.O.M., T.W., J.S., S.W., C.E.-S., E.D.-F., M.M., A.U., A.H., A.W., L.R. and M.-P.V. performed the experiments and analysed the data. L.-M.M., M.O.M., T.W., J.S., S.W., C.E.-S., E.D.-F., J.W., B.S. and Y.A.M. evaluated the results. L.-M.M., M.O.M., T.W., E.D.-F., M.R., J.W., B.S. and Y.A.M. wrote the manuscript. All authors read and approved the final version of the manuscript.

## ACKNOWLEDGEMENTS

The diffraction data were collected at HZB MX beamline 14.1 of the BESSY synchrotron Berlin with Frank Lennartz from HZB assisting us in using the beamline. We like to thank Maria Kehr and Michael Weyand from University Bayreuth for help with data collection and Sule Irem Caglyan and Bettina Reidel from FAU for help with the purification of some of the protein variants. We thank Britta Schreiber for her support in RNA production and Ulrike Majdic for technical support in SMFS experiments.

## Reference

1. Fire, A., Xu, S., Montgomery, M.K., et al. (1998) Potent and specific genetic interference by double-stranded RNA in Caenorhabditis elegans. Nature, 391, 806–811.

2. Jinek, M., Chylinski, K., Fonfara, I., et al. (2012) A Programmable Dual-RNA–Guided DNA Endonuclease in Adaptive Bacterial Immunity. Science (1979)., 337, 816–821.

3. Karikó, K., Buckstein, M., Ni, H., et al. (2005) Suppression of RNA Recognition by Toll-like Receptors: The Impact of Nucleoside Modification and the Evolutionary Origin of RNA. Immunity, 23, 165–175.

4. Brannan, C.I., Dees, E.C., Ingram, R.S., et al. (1990) The Product of the H19 Gene May Function as an RNA. Mol. Cell. Biol., 10, 28–36.

5. Brown, C.J., Ballabio, A., Rupert, J.L., et al. (1991) A gene from the region of the human X inactivation centre is expressed exclusively from the inactive X chromosome. Nature, 349, 38–44.

6. Ono, H. and Saito, H. (2023) Sensing intracellular signatures with synthetic mRNAs. RNA Biol., 20, 588–602.

7. Berens, C., Thain, A. and Schroeder, R. (2001) A tetracycline-binding RNA aptamer. Bioorg. Med. Chem., 9, 2549–2556.

8. Furukawa, K., Ramesh, A., Zhou, Z., et al. (2015) Bacterial riboswitches cooperatively bind Ni(2+) or Co(2+) ions and control expression of heavy metal transporters. Mol. Cell, 57, 1088–1098.

9. Tuerk, C., MacDougal, S. and Gold, L. (1992) RNA pseudoknots that inhibit human immunodeficiency virus type 1 reverse transcriptase. Proceedings of the National Academy of Sciences, 89, 6988–6992.

10. Cui, W., Xiao, H., Wen, X., et al. (2026) Identifying a cancer therapeutic target: Cell-SELEX identifies a membrane protein for aptamer-mediated growth suppression. Proceedings of the National Academy of Sciences, 123.

11. Cookson, N.A., Mather, W.H., Danino, T., et al. (2011) Queueing up for enzymatic processing: Correlated signaling through coupled degradation. Mol. Syst. Biol., 7.

12. Hanson, S., Berthelot, K., Fink, B., et al. (2003) Tetracycline-aptamer-mediated translational regulation in yeast. Mol. Microbiol., 49, 1627–1637.

13. Rovira, E., Moreno, B., Razquin, N., et al. (2023) Engineering U1-Based Tetracycline-Inducible Riboswitches to Control Gene Expression in Mammals. ACS Nano, 17, 23331–23346.

14. Vogel, M., Weigand, J.E., Kluge, B., et al. (2018) A small, portable RNA device for the control of exon skipping in mammalian cells. Nucleic Acids Res., 46, e48–e48.

15. Cao, C., Li, A., Xu, C., et al. (2025) Engineering artificial non-coding RNAs for targeted protein degradation. Nat. Chem. Biol., 21, 393–401.

16. Kumar, D., An, C.-I. and Yokobayashi, Y. (2009) Conditional RNA Interference Mediated by Allosteric Ribozyme. J. Am. Chem. Soc., 131, 13906–13907.

17. Saito, H., Fujita, Y., Kashida, S., et al. (2011) Synthetic human cell fate regulation by protein-driven RNA switches. Nat. Commun., 2, 160.

18. Cella, F., Wroblewska, L., Weiss, R., et al. (2018) Engineering protein-protein devices for multilayered regulation of mRNA translation using orthogonal proteases in mammalian cells. Nat. Commun., 9, 4392.

19. Endo, K., Hayashi, K., Inoue, T., et al. (2013) A versatile cis-acting inverter module for synthetic translational switches. Nat. Commun., 4, 2393.

20. Borchardt, E.K., Vandoros, L.A., Huang, M., et al. (2015) Controlling mRNA stability and translation with the CRISPR endoribonuclease Csy4. RNA, 21, 1921–1930.

21. DiAndreth, B., Wauford, N., Hu, E., et al. (2022) PERSIST platform provides programmable RNA regulation using CRISPR endoRNases. Nat. Commun., 13, 2582.

22. Kawasaki, S., Fujita, Y., Nagaike, T., et al. (2017) Synthetic mRNA devices that detect endogenous proteins and distinguish mammalian cells. Nucleic Acids Res., 45, e117–e117.

23. Ausländer, S., Ausländer, D., Müller, M., et al. (2012) Programmable single-cell mammalian biocomputers. Nature, 487, 123–127.

24. Saito, H., Kobayashi, T., Hara, T., et al. (2010) Synthetic translational regulation by an L7Ae–kink-turn RNP switch. Nat. Chem. Biol., 6, 71–78.

25. Wroblewska, L., Kitada, T., Endo, K., et al. (2015) Mammalian synthetic circuits with RNA binding proteins for RNA-only delivery. Nat. Biotechnol., 33, 839–841.

26. Andrew D. Ellington and Jack W. Szostak (1990) In vitro selection of RNA molecules that bind specific ligands. Nature, 346, 818–822.

27. Tuerk, C. and Gold, L. (1990) Systematic Evolution of Ligands by Exponential Enrichment: RNA Ligands to Bacteriophage T4 DNA Polymerase. Science (1979)., 249, 505–510.

28. Hunsicker, A., Steber, M., Mayer, G., et al. (2009) An RNA Aptamer that Induces Transcription. Chem. Biol., 16, 173–180.

29. Mol, A.A., Groher, F., Schreiber, B., et al. (2019) Robust gene expression control in human cells with a novel universal TetR aptamer splicing module. Nucleic Acids Res, 47, e132.

30. Mol, A.A., Vogel, M. and Suess, B. (2021) Inducible nuclear import by TetR aptamer-controlled 3’ splice site selection. RNA, 27, 234–241.

31. Makarova, M.O., Hartmann, J., Maurer, L.M., et al. (2026) The interaction between the RNA aptamer Dap1 and DasR mirrors DNA operator site recognition in GntR repressors. Nucleic Acids Res, 54.

32. Vockenhuber, M.-P., Hoetzel, J., Maurer, L.-M., et al. (2024) A Novel RNA Aptamer as Synthetic Inducer of DasR Controlled Transcription. ACS Synth. Biol., 13, 319–327.

33. Fillenberg, S.B., Grau, F.C., Seidel, G., et al. (2015) Structural insight into operator dre-sites recognition and effector binding in the GntR/HutC transcription regulator NagR. Nucleic Acids Res, 43, 1283–1296.

34. Fillenberg, S.B., Friess, M.D., Korner, S., et al. (2016) Crystal Structures of the Global Regulator DasR from Streptomyces coelicolor: Implications for the Allosteric Regulation of GntR/HutC Repressors. PLoS One, 11, e0157691.

35. Rigali, S., Schlicht, M., Hoskisson, P., et al. (2004) Extending the classification of bacterial transcription factors beyond the helix-turn-helix motif as an alternative approach to discover new cis/trans relationships. Nucleic Acids Res, 32, 3418–3426.

36. UniProt, C. (2025) UniProt: the Universal Protein Knowledgebase in 2025. Nucleic Acids Res, 53, D609–D617.

37. Studier, F.W. (2005) Protein production by auto-induction in high density shaking cultures. Protein Expr Purif, 41, 207–234.

38. Chappell, J., Takahashi, M.K. and Lucks, J.B. (2015) Creating small transcription activating RNAs. Nat. Chem. Biol., 11, 214–220.

39. Mueller, U., Barthel, T., Benz, L.S., et al. (2025) The macromolecular crystallography beamlines of the Helmholtz-Zentrum Berlin at the BESSY II storage ring: history, current status and future directions. J Synchrotron Radiat, 32, 766–778.

40. Kabsch, W. (2010) Xds. Acta Crystallogr D Biol Crystallogr, 66, 125–132.

41. Liebschner, D., Afonine, P. V, Baker, M.L., et al. (2019) Macromolecular structure determination using X-rays, neutrons and electrons: recent developments in Phenix. Acta Crystallogr D Struct Biol, 75, 861–877.

42. McCoy, A.J., Grosse-Kunstleve, R.W., Adams, P.D., et al. (2007) Phaser crystallographic software. J Appl Crystallogr, 40, 658–674.

43. Emsley, P., Lohkamp, B., Scott, W.G., et al. (2010) Features and development of Coot. Acta Crystallogr D Biol Crystallogr, 66, 486–501.

44. Agirre, J., Atanasova, M., Bagdonas, H., et al. (2023) The CCP4 suite: integrative software for macromolecular crystallography. Acta Crystallogr D Struct Biol, 79, 449–461.

45. Zhang, C., Shine, M., Pyle, A.M., et al. (2022) US-align: universal structure alignments of proteins, nucleic acids, and macromolecular complexes. Nat Methods, 19, 1109–1115.

46. Boussebayle, A., Torka, D., Ollivaud, S., et al. (2019) Next-level riboswitch development-implementation of Capture-SELEX facilitates identification of a new synthetic riboswitch. Nucleic Acids Res, 47, 4883–4895.

47. Kraus, L., Duchardt-Ferner, E., Bräuchle, E., et al. (2023) Development of a novel tobramycin dependent riboswitch. Nucleic Acids Res., 51, 11375–11385.

48. Jones, A.N., Walbrun, A., Falleroni, F., et al. (2022) Conformational Effects of a Cancer-Linked Mutation in Pri-miR-30c RNA. J. Mol. Biol., 434, 167705.

49. Walbrun, A., Wang, T., Matthies, M., et al. (2024) Single-molecule force spectroscopy of toehold-mediated strand displacement. Nat. Commun., 15, 7564.

50. Wang, M.D., Yin, H., Landick, R., et al. (1997) Stretching DNA with optical tweezers. Biophys. J., 72, 1335–1346.

51. Bustamante, C., Marko, J.F., Siggia, E.D., et al. (1994) Entropic Elasticity of λ-Phage DNA. Science (1979)., 265, 1599–1600.

52. Stigler, J. and Rief, M. (2012) Hidden Markov Analysis of Trajectories in Single-Molecule Experiments and the Effects of Missed Events. ChemPhysChem, 13, 1079–1086.

53. Tants, J.-N., Walbrun, A., Kollwitz, L., et al. (2025) Roquin exhibits opposing effects on RNA stem-loop stability through its two ROQ domain binding sites. Proceedings of the National Academy of Sciences, 122.

54. König, J., Julius, C., Baumann, S., et al. (2007) Combining SELEX and the yeast three-hybrid system for in vivo selection and classification of RNA aptamers. RNA, 13, 614–622.

55. Weigand, J.E., Sanchez, M., Gunnesch, E.B., et al. (2008) Screening for engineered neomycin riboswitches that control translation initiation. RNA, 14, 89–97.

56. Leontis, N.B. (2002) The non-Watson-Crick base pairs and their associated isostericity matrices. Nucleic Acids Res., 30, 3497–3531.

57. Masquida, B. and Westhof, E. (2000) On the wobble GoU and related pairs. RNA, 6, 9–15.

58. Thapar, R., Denmon, A.P. and Nikonowicz, E.P. (2014) Recognition modes of RNA tetraloops and tetraloop-like motifs by RNA-binding proteins. Wiley Interdiscip Rev RNA, 5, 49–67.

59. Ennifar, E., Nikulin, A., Tishchenko, S., et al. (2000) The crystal structure of UUCG tetraloop. J Mol Biol, 304, 35–42.

60. Burley, S.K., Bhikadiya, C., Bi, C., et al. (2023) RCSB Protein Data Bank (RCSB.org): delivery of experimentally-determined PDB structures alongside one million computed structure models of proteins from artificial intelligence/machine learning. Nucleic Acids Res, 51, D488–D508.

61. Resch, M., Schiltz, E., Titgemeyer, F., et al. (2010) Insight into the induction mechanism of the GntR/HutC bacterial transcription regulator YvoA. Nucleic Acids Res, 38, 2485–2497.

62. Aravind, L., Anantharaman, V., Balaji, S., et al. (2005) The many faces of the helix-turn-helix domain: transcription regulation and beyond. FEMS Microbiol Rev, 29, 231–262.

63. van Aalten, D.M., DiRusso, C.C. and Knudsen, J. (2001) The structural basis of acyl coenzyme A-dependent regulation of the transcription factor FadR. EMBO J, 20, 2041–2050.

64. Xu, Y., Heath, R.J., Li, Z., et al. (2001) The FadR.DNA complex. Transcriptional control of fatty acid metabolism in Escherichia coli. J Biol Chem, 276, 17373–17379.

65. Draper, D.E. (1999) Themes in RNA-protein recognition. J Mol Biol, 293, 255–270.

66. Abramson, J., Adler, J., Dunger, J., et al. (2024) Accurate structure prediction of biomolecular interactions with AlphaFold 3. Nature, 630, 493–500.

67. RNA Basepair Catalog https://www.nakb.org/ndbmodule/bp-catalog/.

68. Makarova, M.O., Stiebritz, M.T., Basturk, D., et al. (2026) NuConf: a rotamer library for DNA and RNA and its implementation in the protein design software MUMBO. Sci. Rep., 16, 16281.

69. Schneider, B., Sweeney, B.A., Bateman, A., et al. (2023) When will RNA get its AlphaFold moment? Nucleic Acids Res., 51, 9522–9532.

70. Grau, F.C., Jaeger, J., Groher, F., et al. (2020) The complex formed between a synthetic RNA aptamer and the transcription repressor TetR is a structural and functional twin of the operator DNA-TetR regulator complex. Nucleic Acids Res, 48, 3366–3378.

71. Fan, X., Shi, H., Adelman, K., et al. (2004) Probing TBP interactions in transcription initiation and reinitiation with RNA aptamers that act in distinct modes. Proceedings of the National Academy of Sciences, 101, 6934–6939.

72. Shi, H., Fan, X., Sevilimedu, A., et al. (2007) RNA aptamers directed to discrete functional sites on a single protein structural domain. Proceedings of the National Academy of Sciences, 104, 3742–3746.

