## Supplemental Table 1 for "Structural and functional insight into how the RNA aptamer Nap1 activates transcription of NagR-controlled gene expression"

*To whom correspondence should be addressed. Emails: bsuess@bio.tu-darmstadt.de, yves.muller@fau.de

### Table of content

#### Supplementary Figures



| | | |
|---|---|---|
| Figure **S1** | Pool design | p. 3 |
| Figure **S2** | *In vivo* screening system | p. 4 |
| Figure **S3** | Truncation - overview | p. 5 |
| Figure **S4** | Truncation – AU10.1 | p. 6 |
| Figure **S5** | Truncation – AH11.1 | p. 7 |
| Figure **S6** | Non-canonical base pairings in the Nap1 – NagR-DBD complex | p. 8 |
| Figure **S7** | Structure comparison of the UUCG segment | p. 9 |
| Figure **S8** | Superposition of the Nap1-NagR complex onto several full-length NagR structures | p. 10 |
| Figure **S9** | Isothermal titration calorimetry of NagR and Nap1 mutants | p. 11 |
| Figure **S10** | Contribution of individual nucleotides and amino acids to the Nap1 - NagR-DBD interaction | p. 12 |
| Figure **S11** | Additional atomic interactions in the Nap1-NagR-DBD complex structure | p. 13 |
| Figure **S12** | Analytical gelfiltration of NagR mutants with Nap1 | p. 14 |
| Figure **S13** | Normalized GFP fluorescence of constructs containing Nap1, Nap1a and Nap1e | p. 15 |
| Figure **S14** | Analytical gelfiltration of Nap1 mutants with NagR | p. 16 |
| Figure **S15** | NMR analysis of the Nap1 and its interaction with NagR | p. 17 |
| Figure **S16** | Additional force ramp traces | p. 18 |
| Figure **S17** | Comparison of Nap1-NagR binding to Dap1-DasR binding | p. 19 |
| Figure **S18** | AlphaFold3 model of Nap1 in complex with NagR-DBD | p. 20 |
| Figure **S19** | Comparison of trans Watson-Crick/Watson-Crick base (tWW) pairs | p. 21 |
| Figure **S20** | Cross-reactivity test of Nap1 and Nap2 with NagR homolog DasR | p. 22 |



#### Supplementary Tables



| | | |
|---|---|---|
| Table **S1** | Crystallographic data collection and refinement statistics | p. 23 |
| Table **S2** | Selection parameters and elution fraction of the bead-based SELEX | p. 24 |
| Table **S3** | *In vivo* data of all measured aptamer constructs | p. 25 |
| Table **S4** | *In vivo* data of all measured NagR mutants. | p. 27 |
| Table **S5** | Specificity of NagR binding aptamers | p. 28 |
| Table **S6** | Contour lengths extracted from SMFS force extension data | p. 29 |
| **Supplementary References** | | p. 30 |

### Figure S1

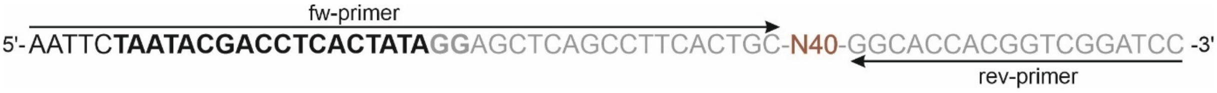


**Figure S1: Pool design of the SELEX pool.** The pool consisted of a 5’ and 3’ constant region (grey), a N40 randomized region (brown) in total 99 nucleotides (nt). The 5’ constant region contains the T7 promoter (bold letters). The transcription start is indicated with grey bold letters. The resulting transcript is 77 nt long. Primer used for RT-PCR are indicted with black arrows. The forward primer added the sequence of the T7 promoter to allow *in vitro* transcription of the pool for the next selection round.

### Figure S2

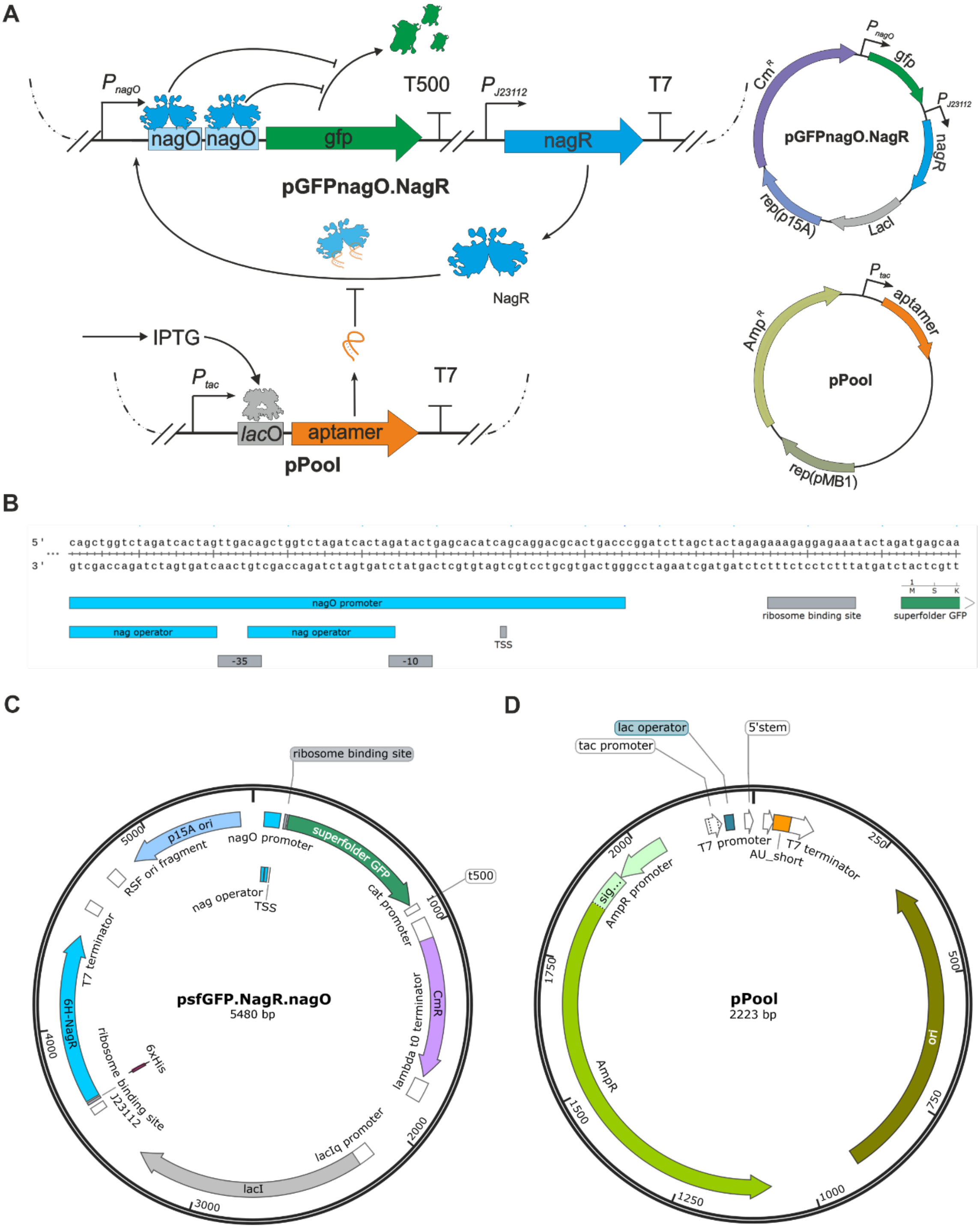



**Figure S2: *In vivo* screening system**. **(A)** The reporter GFP and the target protein NagR are expressed from the low copy plasmid psfGFP.NagRnagO. The repressor protein is constitutive expressed from the weak promoter J23112. The protein interacts in its uninduced state with two nagO sites incorporated in the promoter of sfGFP. Also encoded on the low copy plasmid and constitutive expressed is the LacI repressor. It controls the $P_{tac}$ - driven aptamer expression on the high copy plasmid pPool. Upon induction with IPTG the aptamer is transcribed, and in case of successfully interaction with NagR leads to an increased production of the reporter GFP. **(B)** Detailled view of the nagO promoter region. Including the two nagO sites, the -35 region, and -10 region. **(C)** Depiction of the low copy psfGFP.NagR.nagO plasmid. **(D)** Depiction of the high copy pPool plasmid.

### Figure S3

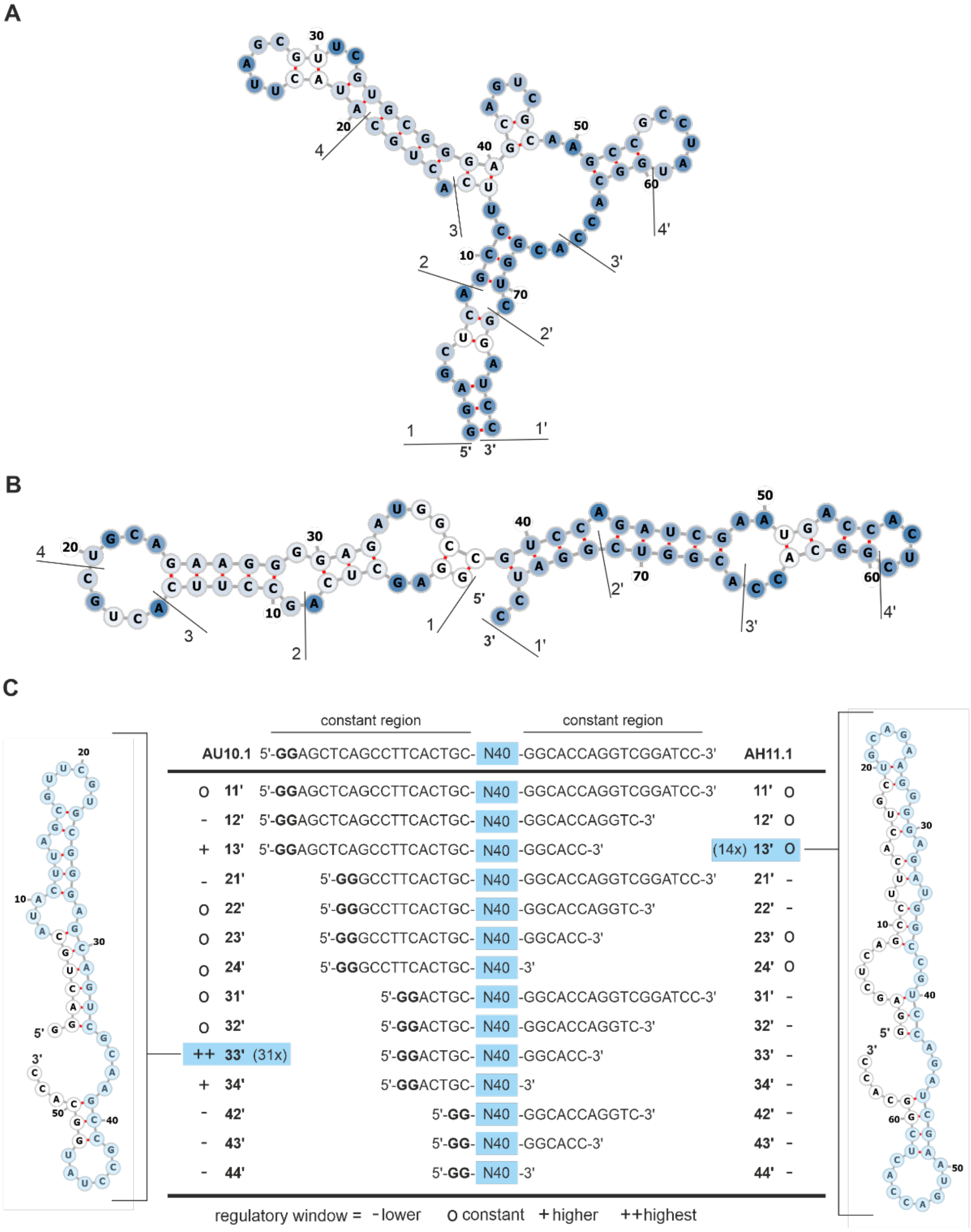


| | | constant region | | constant region | | |
|---|---|---|---|---|---|---|
| | **AU10.1** | 5'-**GG**AGCTCAGCCTTCACTGC- | N40 | -GGCACCAGGTCGGATCC-3' | **AH11.1** | |
| O | **11'** | 5'-**GG**AGCTCAGCCTTCACTGC- | N40 | -GGCACCAGGTCGGATCC-3' | **11'** | O |
| - | **12'** | 5'-**GG**AGCTCAGCCTTCACTGC- | N40 | -GGCACCAGGTC-3' | **12'** | O |
| + | **13'** | 5'-**GG**AGCTCAGCCTTCACTGC- | N40 | -GGCACC-3' | (14x) **13'** | O |
| - | **21'** | 5'-**GG**GCCTTCACTGC- | N40 | -GGCACCAGGTCGGATCC-3' | **21'** | - |
| O | **22'** | 5'-**GG**GCCTTCACTGC- | N40 | -GGCACCAGGTC-3' | **22'** | - |
| O | **23'** | 5'-**GG**GCCTTCACTGC- | N40 | -GGCACC-3' | **23'** | O |
| O | **24'** | 5'-**GG**GCCTTCACTGC- | N40 | -3' | **24'** | O |
| O | **31'** | 5'-**GG**ACTGC- | N40 | -GGCACCAGGTCGGATCC-3' | **31'** | - |
| O | **32'** | 5'-**GG**ACTGC- | N40 | -GGCACCAGGTC-3' | **32'** | - |
| ++ | **33'** (31x) | 5'-**GG**ACTGC- | N40 | -GGCACC-3' | **33'** | - |
| + | **34'** | 5'-**GG**ACTGC- | N40 | -3' | **34'** | - |
| - | **42'** | 5'-**GG**- | N40 | -GGCACCAGGTC-3' | **42'** | - |
| - | **43'** | 5'-**GG**- | N40 | -GGCACC-3' | **43'** | - |
| - | **44'** | 5'-**GG**- | N40 | -3' | **44'** | - |

regulatory window = - lower O constant + higher ++ highest

**Figure S3: Truncations of the two NagR aptamer candidates AU10.1 and AH 11.1** Predicted minimal free energy structure of the NagR aptamer candidates AU10.1 **(A)** and AH11.1 **(B)**. Structure predictions are performed with rnafold WebServer (http://rna.tbi.univie.ac.at/cgi-bin/RNAWebSuite/RNAfold.cgi) Truncations spots 1-4 (5’ truncation) and 1’-4’ (3’ truncation) are marked. Predicted base pair probabilities are indicated from white (low probability) to blue (high probability). **(C)** Schematic representation and comparison of the truncations for AU10.1 and AH11.1. The dynamic range of regulation are given with symbols (- loss in regulation, o no change in regulation, + slightly improved regulation, ++ improved regulation). Details and data are provided in the Supplementary Figures S4B and S5B. The variable N40-area is indicated pale blue. Left and right: Secondary structure prediction of the truncation with the best regulation AU10.1-33’ (31-fold) and AH11.1-13’ (14-fold), respectively.

### Figure S4

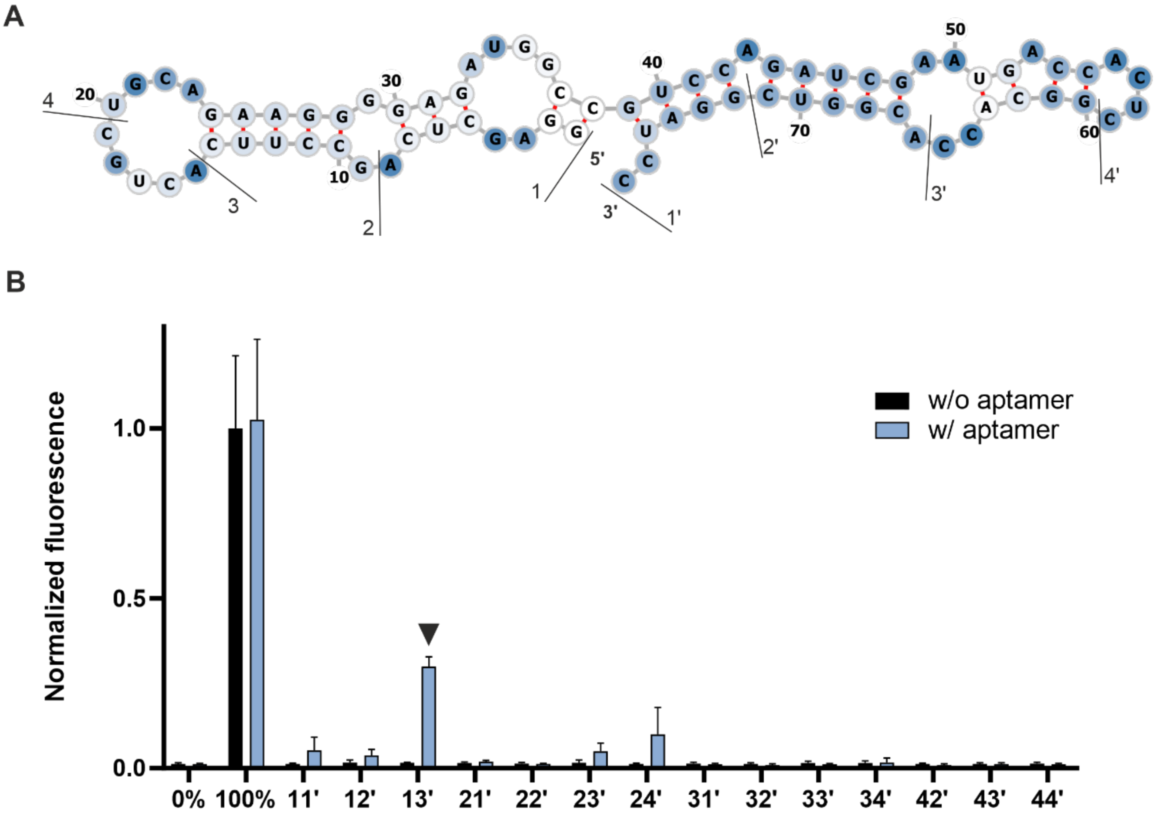



**Figure S4: Truncation of AH11.1.** **(A)** Predicted minimal free energy structure of the NagR aptamer candidates AH11.1. Truncations spots 1-4 (5’ truncation) and 1’-4’ (3’ truncation) are marked. Structure predictions are performed with rnafold WebServer (http://rna.tbi.univie.ac.at/cgi-bin/RNAWebSuite/RNAfold.cgi). Predicted base pair probabilities are indicated from white (low probability) to blue (high probability). **(B)** Performance of the truncated aptamer versions of AH11.1. Systematically, 3 to 5 nucleotide long sequences from the 5' or 3' end were truncated (truncations 11’ to 44’). All 14 truncations of the AH11.1 aptamer were measured twice in triplicates. Outstanding with 18x regulatory window is the truncation 13’. The construct with the highest dynamic range is indicated with a black triangle.

### Figure S5

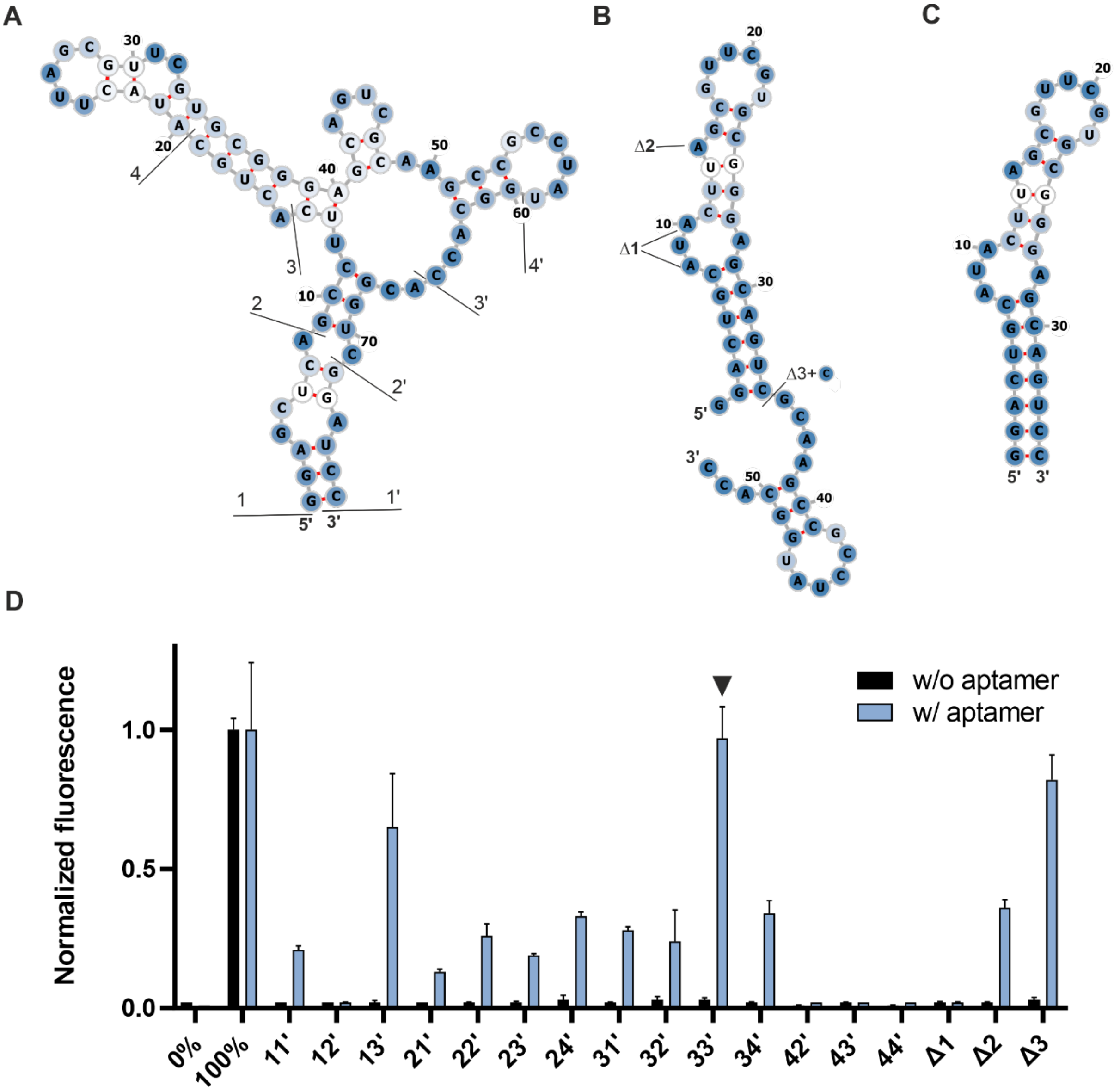


**Figure S5: Truncation of AU10.1.** (**A-C**) Predicted minimal free energy structure of the NagR aptamer candidates AU10.1 (**A**), the truncation 33’ (**B**) and of Nap1 (**C**). Structure predictions are performed with rnafold WebServer (http://rna.tbi.univie.ac.at/cgi-bin/RNAWebSuite/RNAfold.cgi). Predicted base pair probabilities are indicated from white (low probability) to blue (high probability). (**D**) Truncations were performed to improve the dynamic range of the NagR-binding aptamer AU10.1. Systematically, 3 to 5 nucleotide long sequences from the 5' or 3' end were truncated to the N40 region (truncations 11’ to 44’). The 14 truncations of the AU10.1 aptamer were measured twice in triplicates. Highest dynamic window shows the truncation 33’. The truncated aptamer 33’ was further optimized in the stem region leading to Nap1**.** The construct with the highest dynamic range is indicated with a black triangle.

### Figure S6

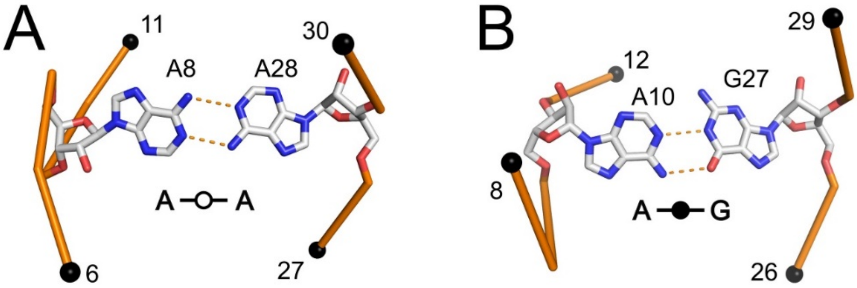


**Figure S6**. **Non-canonical base pairings in the Nap1 – NagR-DBD complex.** (**A**) *Trans* Watson-Crick edge - Watson-Crick edge interaction formed between A8 and A28. (**B**) *Cis* Watson-Crick edge - Watson-Crick edge interaction between A10 and G27.

### Figure S7

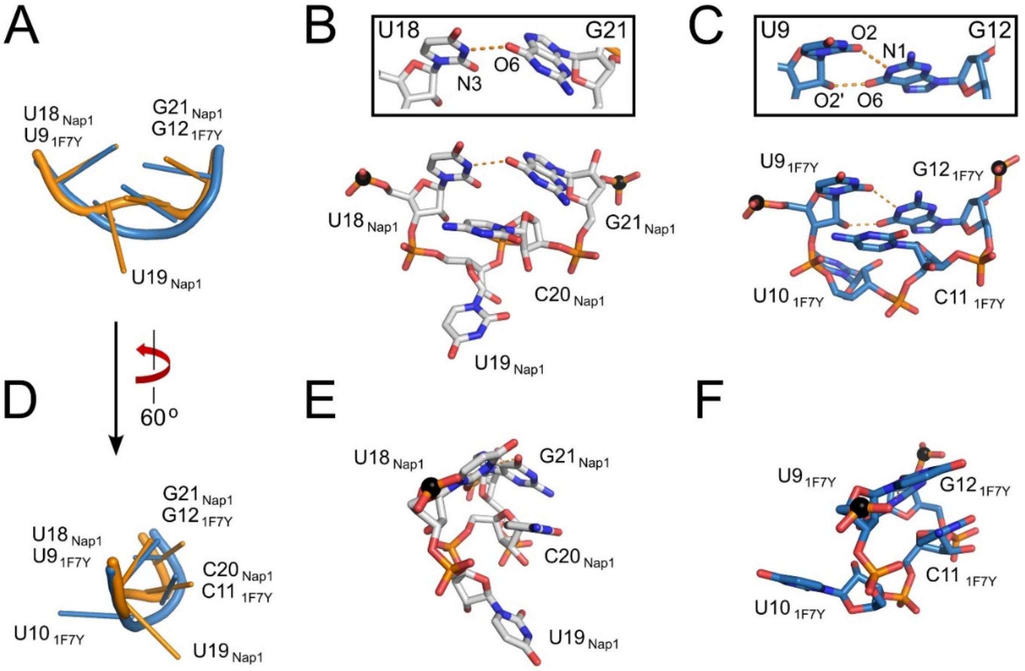



**Figure S7**. **Structure comparison of the UUCG segment** from Nap1 with a canonical UCCG tetraloop from PDB entry 1F7Y (1). (**A**) and (**D**) Cartoon representation in two different orientations of the superposition of the UUCG segment from Nap1 (in orange) and the UUCG tetraloop from PBD entry 1F7Y (in blue). The four nucleotides can be aligned with an r.m.s. difference of 0.76 Å (2). (**B**) and (**E**) Detailed depiction of the UUCG segment from Nap1 (nucleotides U18 to G21). (**C**) and (**F**) Detailed depiction of a canonical UUCG tetraloop from PDB entry 1F7Y. In (**B**) and (**C**), the insets highlight differences in the U-G nucleobase-nucleobase interaction in Nap1 and 1F7Y.

### Figure S8

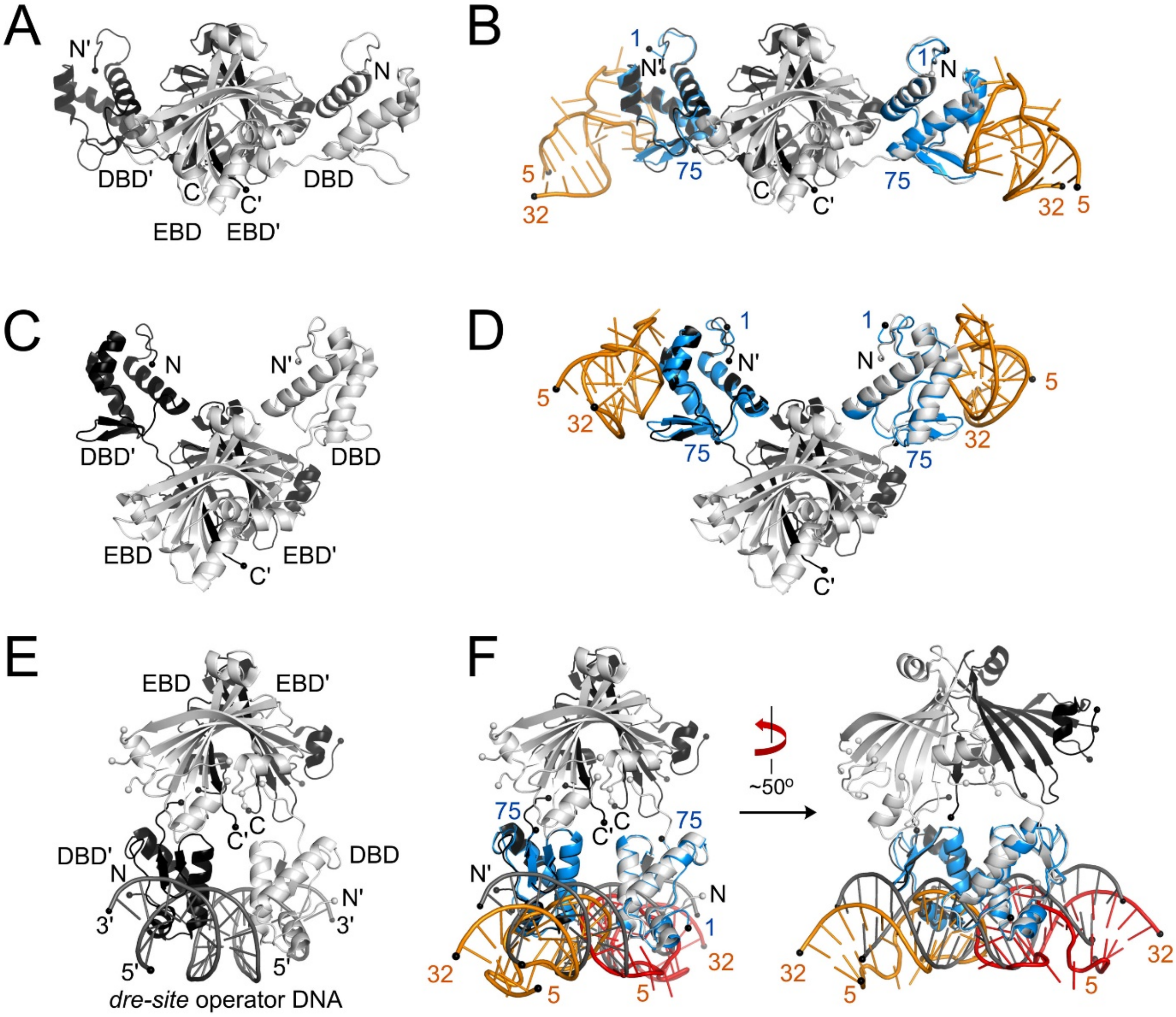


**Figure S8**. **Superposition of the Nap1 – NagR-DBD complex onto several full-length NagR structures.** (**A**) Experimentally observed structure of dimeric full-length NagR in the absence of any effector or operator DNA (PDB entry 2WV0) (3). (**B**) Superposition of two Nap1 – NagR-DBD complexes onto full-length NagR depicted in panel A. (**C**) Experimentally observed structure of dimeric full-length NagR in presence of the effector N-acetylglucosamine-6-phosphate (PDB entry 4U0W) (4). (**D**) Superposition of two Nap1 – NagR-DBD complexes onto full-length NagR depicted in panel C. (**E**) Experimentally observed structure of dimeric full-length NagR in complex with *dre-site* operator DNA (PDB entry 4WWC) (4). (**F**) Superposition of two Nap1 – NagR-DBD complexes onto full-length NagR depicted in panel E. In panel F, the superposition is shown in two different orientations to highlight the spatial overlap between aptamer and dsDNA operator site binding. This shows that binding of the DBDs to DNA and to Nap1 is mutually exclusive. The two Nap1 aptamers in panel F are coloured orange and red in order to further highlight a sterical clash that occurs between the two Nap1 – NagR-DBD complexes if the two complexes are oriented according to the dsDNA-binding juxtaposition of the DBDs. In all panels, the two EBDs are shown in the same orientation (with the exception of the right side of panel F).

### Figure S9

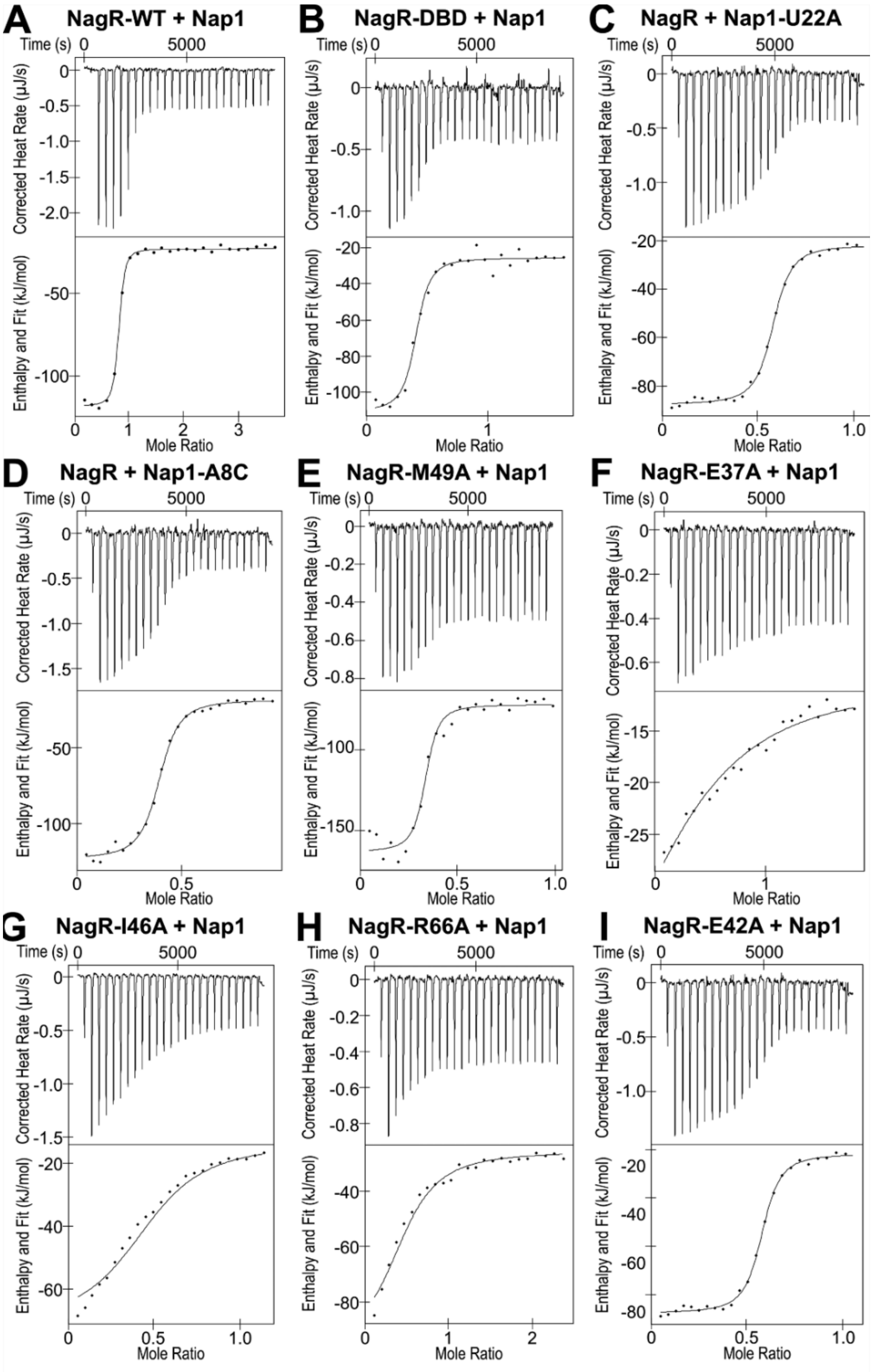


**Figure S9. Isothermal titration calorimetry of NagR and Nap1 mutants.** (**A**) NagR wild-type full-length with Nap1, (**B**) NagR-DBD with Nap1, (**C**) NagR wild-type with Nap1-U22A, (**D**) NagR wild-type with Nap1-A8C, (**E**) NagR-M49A with Nap1, (**F**) NagR-E37A with Nap1, (**G**) NagR-I46A with Nap1, (**H**) NagR-R66A with Nap1, (**I**) NagR-E42A with Nap1.

### Figure S10

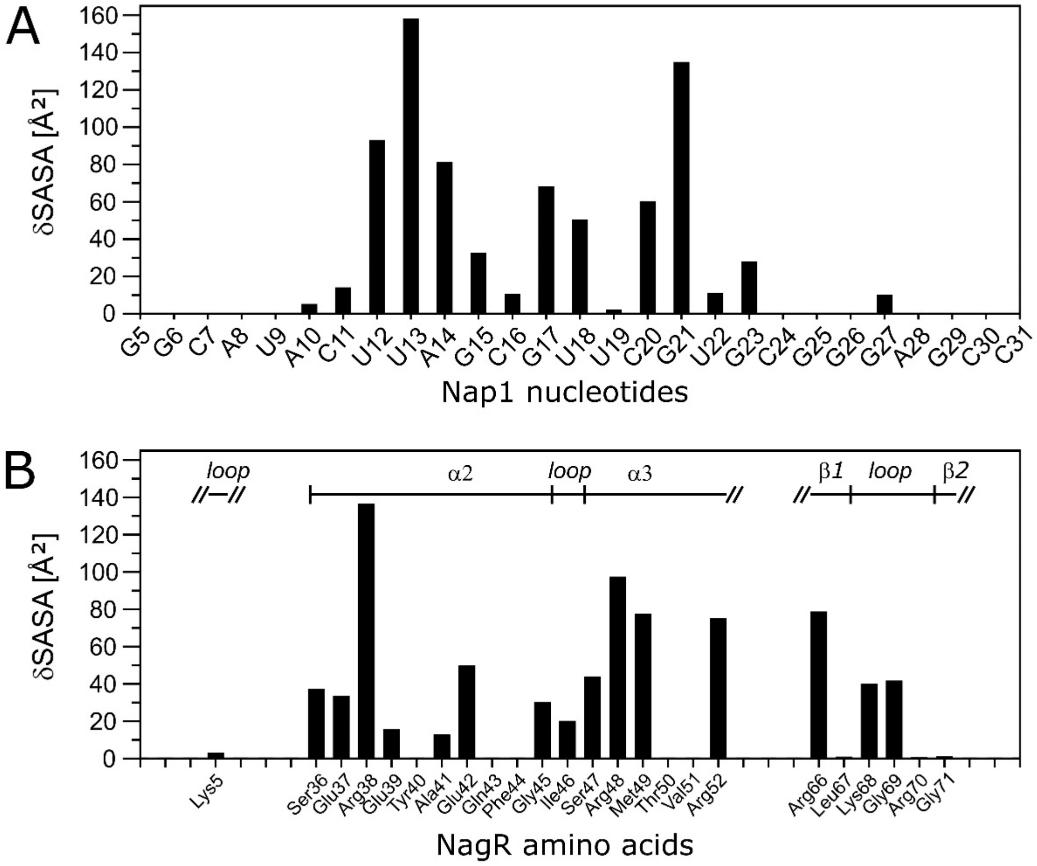


**Figure S10**. **Contribution of individual nucleotides and amino acids to the Nap1 - NagR-DBD interaction** as deduced from changes in the solvent accessible surface area ($\delta$SASA) upon complex formation. (**A**) SASA changes in Nap1 nucleotides. (**B**) SASA changes in NagR-DBD amino acids. 16 out of 27 nucleotides from Nap1 and 15 out of 75 amino acids from NagR-DBD contribute more than 2 $Å^2$ to the interface.

### Figure S11

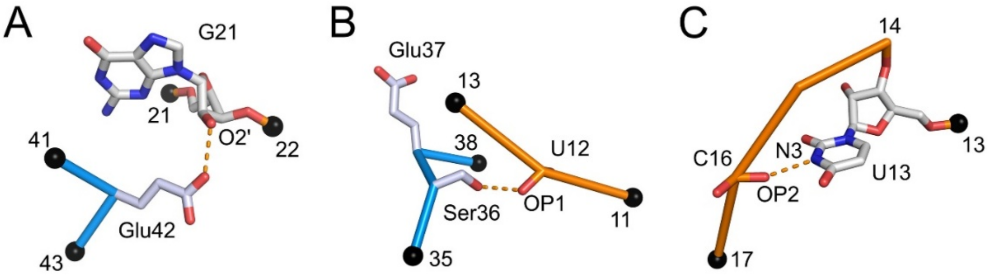



**Figure S11. Additional atomic interactions in the Nap1-NagR-DBD complex structure.** (**A**) Interaction between NagR-DBD residue Glu42 and the 2’OH group of Nap1 nucleotide G21. (**B**) Interaction between Ser36 and the phosphate group of U12. (**C**) Intramolecular interaction between nucleobase atom N3 of U13 and the phosphate group of C16 of Nap1.

### Figure S12

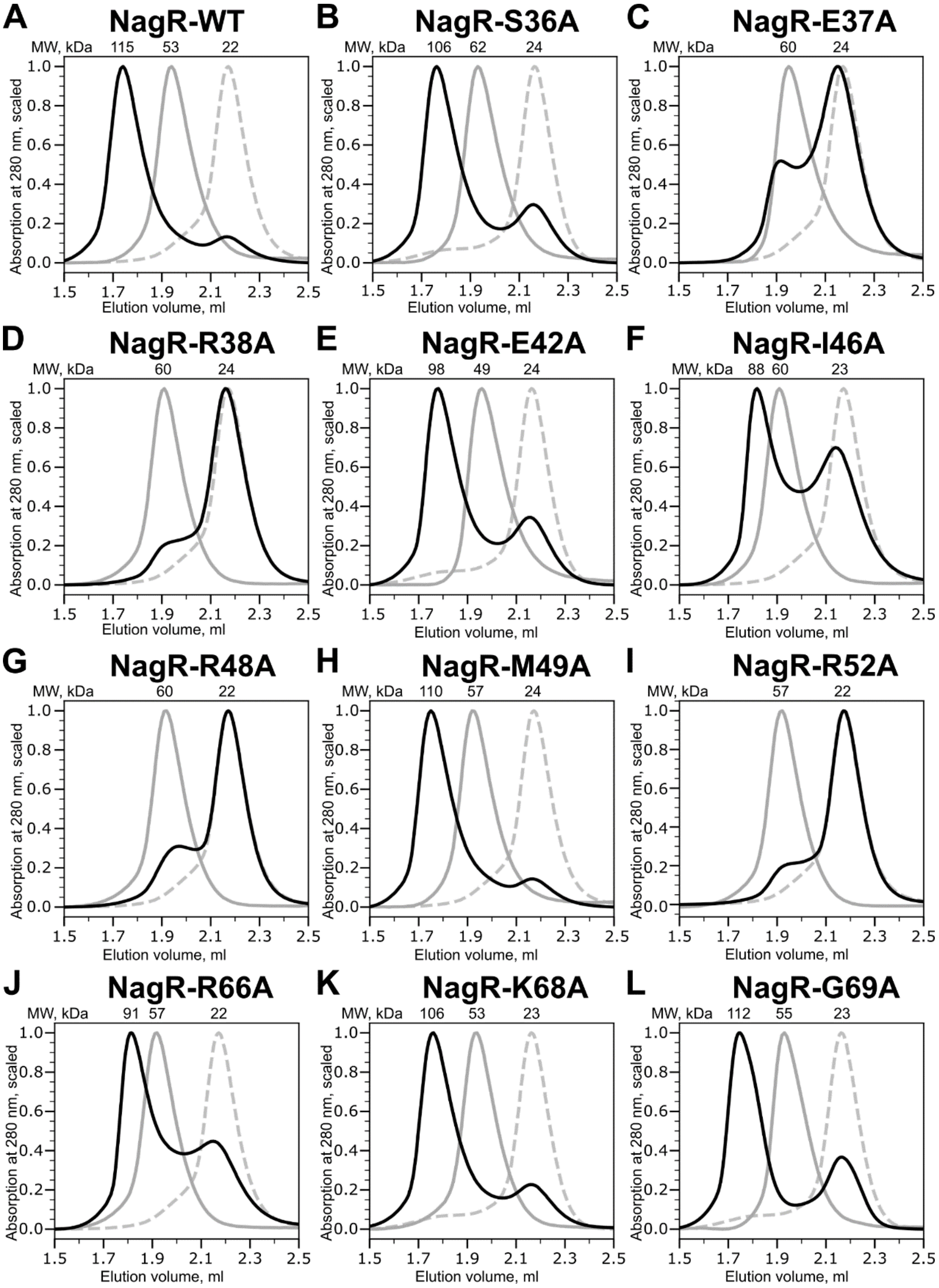


**Figure S12. Analytical gelfiltration of NagR mutants with Nap1**. Aptamer denoted in grey dashed line, protein in grey solid line, complex trials in black solid line. (**A**) NagR wild-type, (**B**) NagR-Ser36Ala, (**C**) NagR-Glu37Ala, (**D**) NagR-Arg38Ala, (**E**) NagR-Glu42Ala, (**F**) NagR-Ile46Ala, (**G**) NagR-Arg48Ala, (**H**) NagR-Met49Ala, (**J**) NagR-Arg66Ala, (**K**) NagR-Lys68Ala, (**L**) NagR-Gly69Ala.

### Figure S13

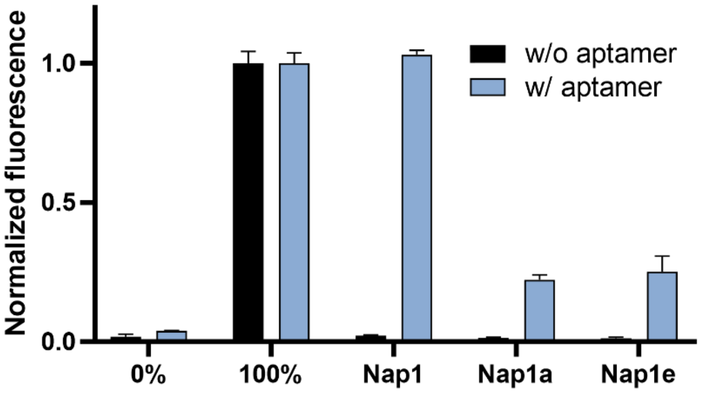


**Figure S13: Normalized GFP fluorescence of constructs containing Nap1, Nap1a and Nap1e.** Both Nap1 and Nap1a contain the Nap1 motif starting at position 19, with Nap1a additionally retaining the constant region. Nap1e contain the Nap1 motif starting at position 29, with Nap1e additionally retaining the constant region. Fluorescence values were normalized between positive and negative controls: 0% corresponds to cells carrying an empty pPool plasmid and the reporter plasmid (no aptamer, max. GFP repression by NagR), 100% corresponds to cells carrying an empty pPool plasmid and a reporter plasmid missing NagR (no aptamer, max. GFP expression), Error bars indicate the standard deviation of three independent biological replicates.

### Figure S14

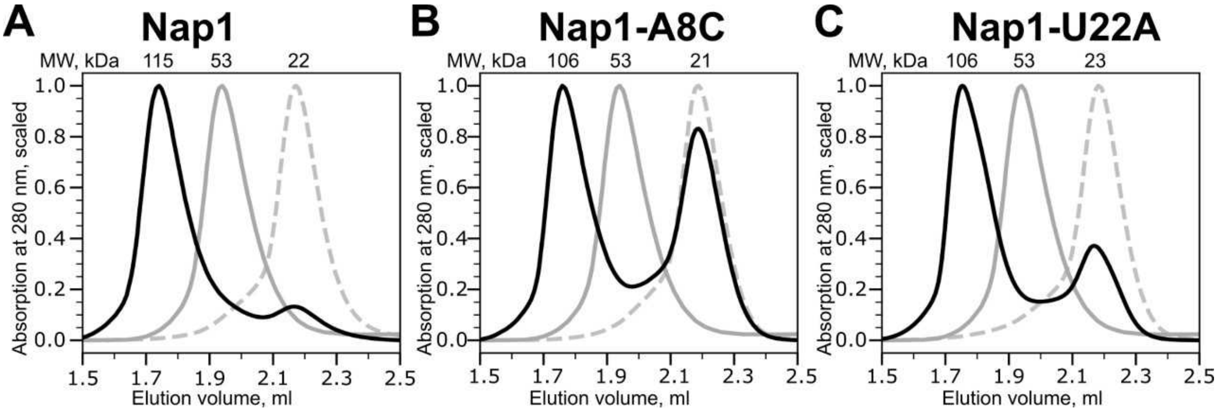


**Figure 14. Analytical gelfiltration of Nap1 mutants with NagR**. Aptamer denoted in grey dashed line, protein in grey solid line, complex trials in black solid line. (**A**) Nap1 wild-type, (**B**) Nap1-A8C, (**C**) Nap1-U22A.

### Figure S15

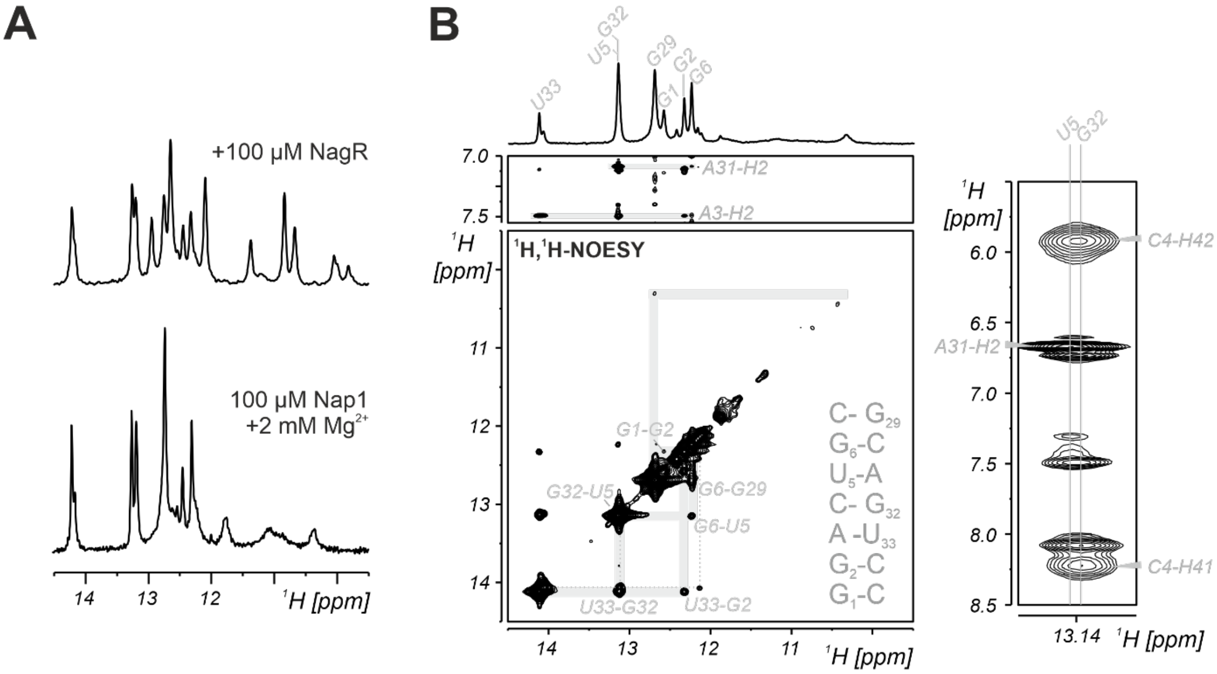



**Figure S15: NMR analysis of the Nap1 and its interaction with NagR. (A)**: Imino regions of $^1H$ 1D spectra of Nap1 RNA in the presence of 2 mM Mg (bottom) and after addition of 100 µM NagR. B: Imino region of a $^1H,^1H$-NOESY spectrum of free Nap1 RNA. A sequential walk indicated in grey due to cross peaks between imino protons of adjacent base pairs serves to identify a stretch of 7 base pairs with the sequence shown in the spectrum. The resonances are assigned in the $^1H$-1D spectrum shown on top. Thin dashed lines connect a second sequential walk for the G2-U33-G32 stretch. NOE connections between imino protons and H2 resonances of A3 and A31 are shown in the middle. NOE cross peaks between the overlapping resonances of U5 and G32 and the aromatic and amino-region are expanded on the right to illustrate the assignment of these two overlapping and sequential resonances. The samples were in 25 mM potassium phosphate buffe pH 6.2 with 50 mM potassium chloride. Measurements were carried out at 10°C.

### Figure S16

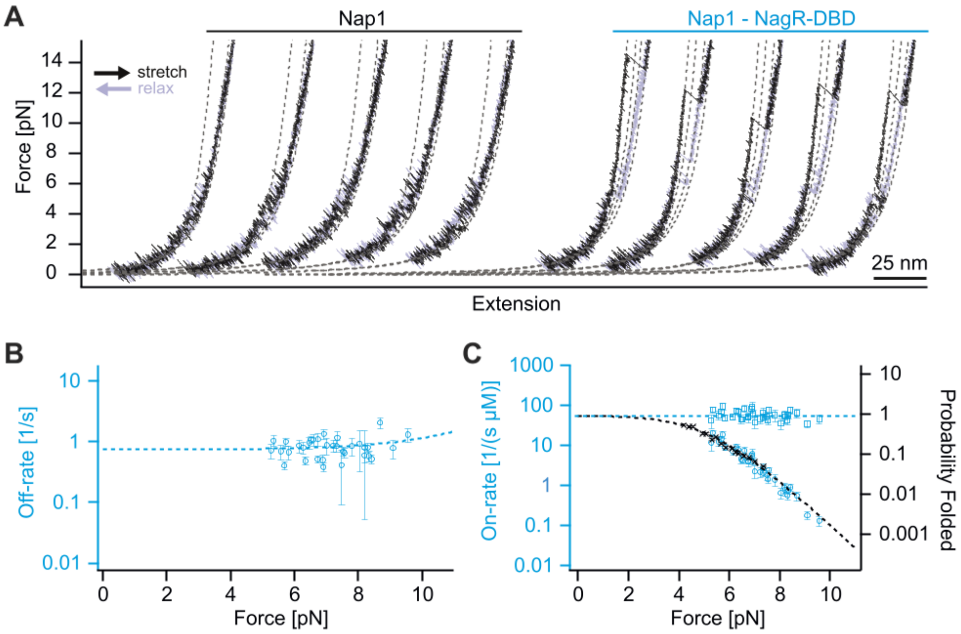


**Figure S16: Additional sample traces. (A)** Representative force-extension traces of the protein-free Nap1 aptamer (left) and the NagR-DBD-bound aptamer (right). Discrete conformational states are described by WLC fits (dashed lines; see Methods), with the corresponding extracted contour lengths provided in Supplementary Table S6. NagR-DBD binding stabilizes the aptamer, shifting its unfolding transition to higher forces (~12 pN). **(B)** NagR-DBD dissociation rates. Dissociation rates show only a modest force dependence and were fitted using the exponential model described in the Methods. Values are given as mean ± SEM (n = 34). **(C)** NagR-DBD association rates. Apparent association rates (blue circles; n = 34) closely follow the probability of the aptamer adopting the folded conformation (black crosses; n = 16), indicating that formation of the P1.1 stem is required for NagR-DBD binding. In contrast, association rates calculated specifically for the folded state (blue squares; n = 34) show no detectable force dependence. Values are shown as mean ± SEM.

### sFigure S17

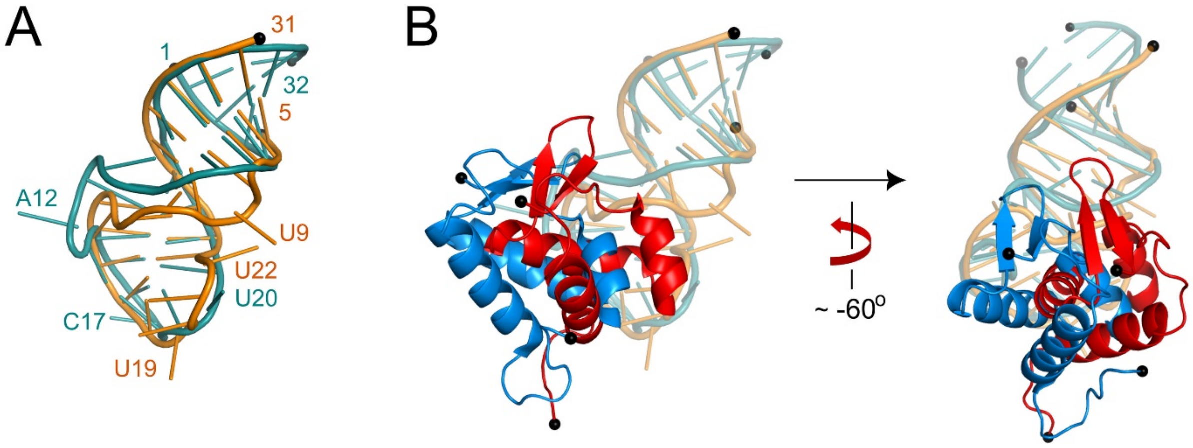


**Figure S17**. **Comparison of Nap1-NagR binding to Dap1-DasR binding.** (**A**) Superposition of Nap1 (in orange) and Dap1 (in teal). (**B**) Nap1-NagR superimposed onto Dap1-DasR as derived from the best superposition of the aptamers. The superposition is shown in two different orientations.

### Figure S18

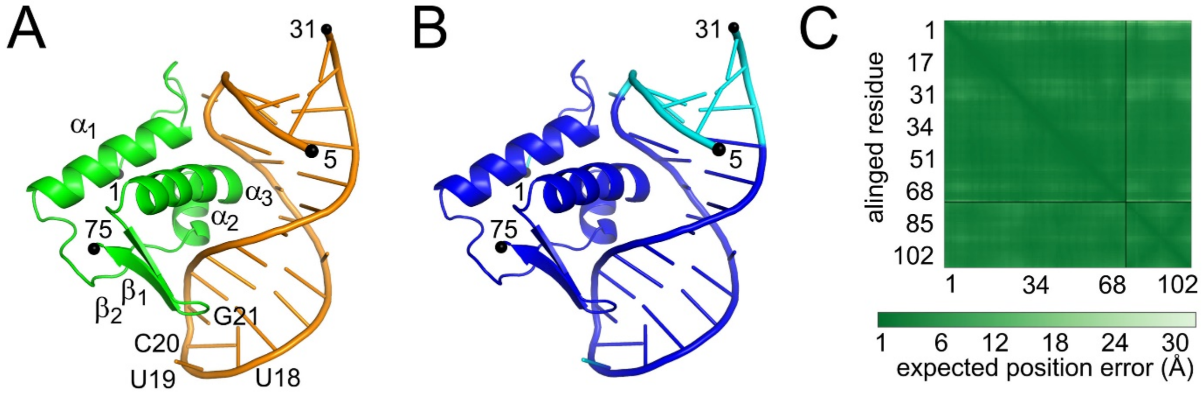


**Figure S18 AlphaFold3 model of Nap1 in complex with NagR-DBD.** (**A**) Cartoon representation of the AlphaFold3 model (https://alphafoldserver.com/). Nucleotides forming the UUCG loop are labelled (U18 to G21). (**B**) AlpfaFold3 model coloured according to pLDDT values. (**C**) Predicted align errors (pAE) of the model. Residues from NagR-DBD are displayed in the upper-left quadrant and residues from Nap1 in the lower right-quadrant. Only the first of the five models generated by AlphaFold3 is depicted here.

### Figure S19

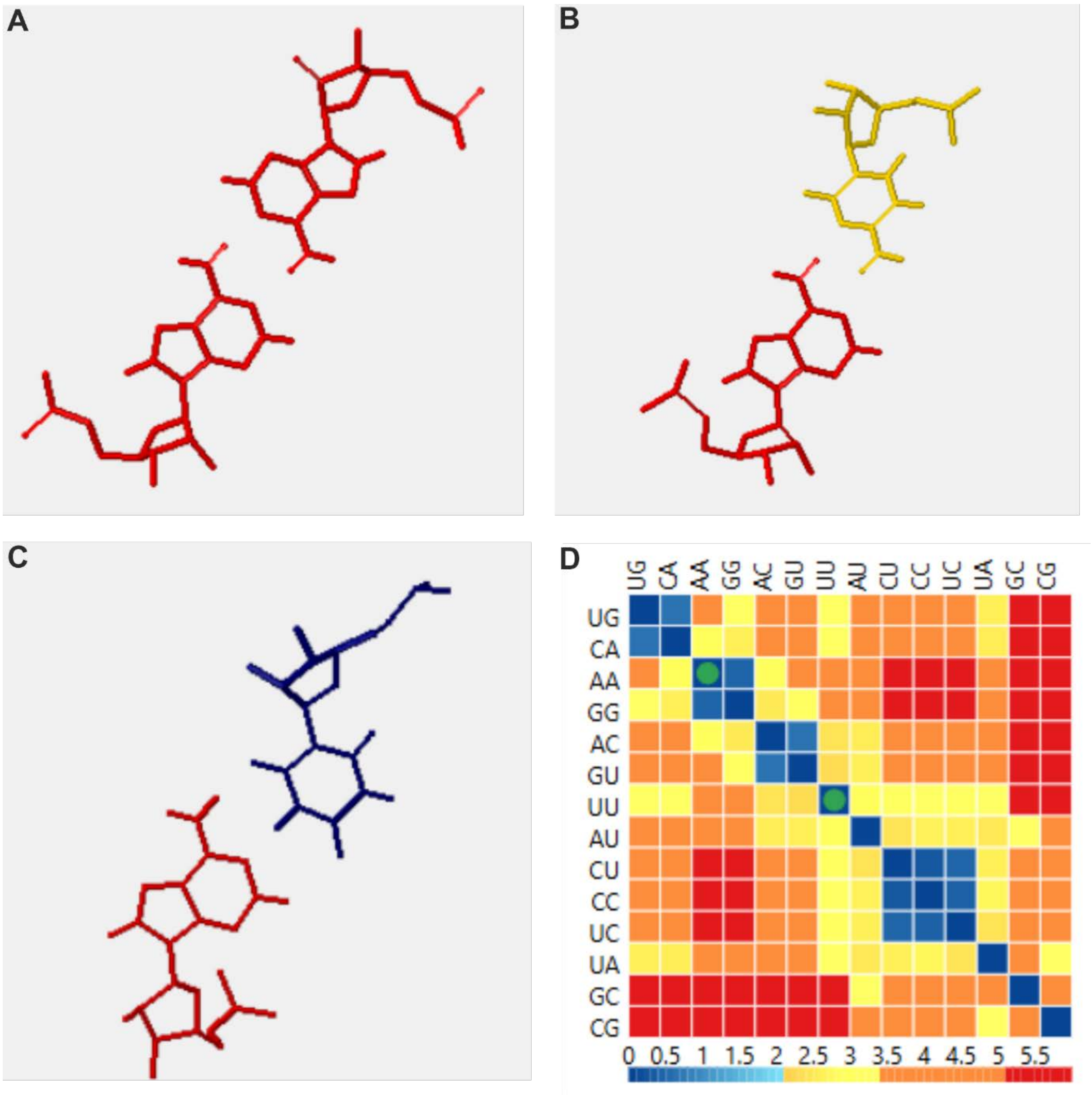


**Figure S19: Comparison of trans Watson-Crick/Watson-Crick base (tWW) pairs A-A, A-C, and A-U** Figures from base pairs are originated from the RNA Basepair Catalog (Lawson et al., 2024; https://www.nakb.org/ndbmodule/bp-catalog/). Colours indicating nucleotides: adenine (red), cytosine (yellow) and uracil (blue). Information about C1’-C1’-distance and hydrogen bonds originated from Leontis, 2002. (**A**) tWW A:A base pair C1’—C1’ distance 13.5 Å, 2 hydrogen bonds. (**B**) tWW A:C base pair C1’-C1’ distance 12.3 Å, 2 hydrogen bonds. (**C**) tWW A:U base pair C1’-C1’ distance 11.1 Å, 3 hydrogen bonds. (**D**) Isosteric matrix from the tWW base pairs. Colours indicating the distance between the different isosteric families from deep blue (closely related) to red (distant related).

### Figure S20

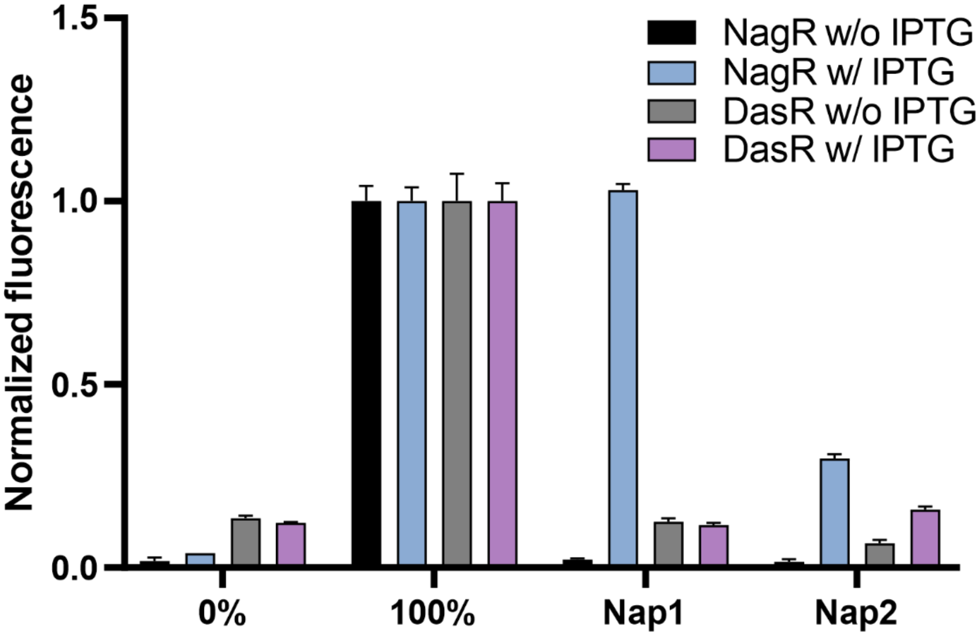



**Figure S20: Cross-reactivity test of Nap1 and Nap2 with NagR homolog DasR.** Both aptamers were tested in the NagR and the DasR-based reporter gene system. The DasR-based reporter gene system was previously described in (7). Fluorescence values were normalized to the positive control (100%). 0% corresponds to cells carrying an empty pPool plasmid and the reporter plasmid (no aptamer, max. GFP repression by NagR or DasR, respectively), 100% corresponds to cells carrying an empty pPool plasmid and a reporter plasmid missing NagR or DasR (no aptamer, max. GFP expression), Error bars indicate the standard deviation of three independent biological replicates.

### Figure S21

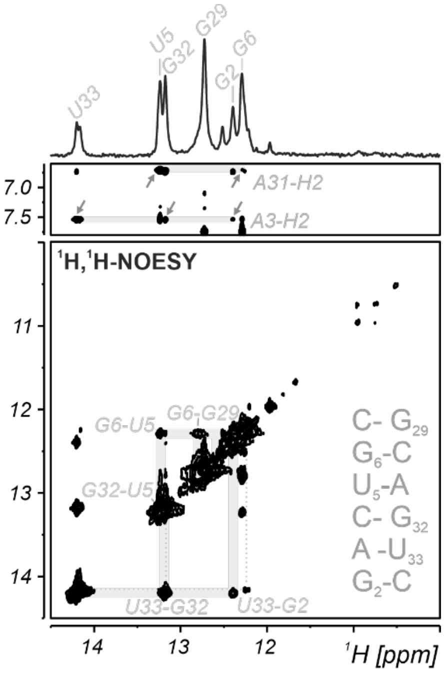


**Figure S21: NMR resonance assignment of free Nap1.** Imino region of a 1H,1H-NOESY spectrum of free Nap1 RNA. A sequential walk indicated in grey between due to cross peaks between imino protons of adjacent base pairs serves to identify a stretch of 6 base pairs with the sequence shown in the spectrum. The resonances are assigned in the 1H-1D spectrum shown on top. Thin dashed lines connect a second sequential walk for the G2-U33-G32 stretch. NOE connections via between imino protons and H2 resonances of A3 and A31 are shown in the middle. The spectra were recorded at 10 °C. The samples were 50 mM Na-HEPES buffer, pH 8.0, 200 mM NaCl and 3 mM MgCl2.

### Supplementary Tables

**Table S1:** Crystallographic data collection and refinement statistics

| | |
|---|---|
| **PDB entry code** | 32YL |
| **Data collection** | |
| Beamline | HZB MX beamline 14.1, BESSY synchrotron |
| Wavelength (Å) | 0.918400 |
| Space group | $P3_1$ |
| Unit cell parameters (Å, °) | $a = b = 67.06$, $c = 48.82$; $\alpha = \beta = 90$, $\gamma = 120$ |
| Resolution range (Å) | 29.040-1.602 (1.660 - 1.602) [a] |
| Unique reflections | 32253 (3256) |
| Multiplicity | 10.3 (9.9) |
| Completeness (%) | 98.6 (86.5) |
| $R_{meas}$ (%) | 9.13 (39.05) |
| $R_{pim}$ (%) | 2.83 (12.35) |
| $<I/\sigma I>$ | 11.48 (0.36) |
| CC1/2 | 0.999 (0.088) |
| Wilson B ($Å^2$) | 34.2 |
| **Refinement** | |
| $R_{work}/R_{free}$ (%) | 17.4/ 18.4 |
| Mean B ($Å^2$) | 46.9 |
| No. of TLS groups | 5 |
| No. of copies in ASU | 1 |
| No. of atoms (non-H) | 1321 |
| Macromolecules | 1198 |
| Ligands | 2 |
| Solvent | 121 |
| RMSD from ideal geometry | |
| Bond lengths (Å) | 0.005 |
| Bond angles (°) | 1.030 |
| Ramachandran statistics (%) | |
| Favoured | 100.0 |
| Allowed | 0.0 |
| Outliers | 0.0 |
| Clash score[c] | 2.35 |

[a] Statistics for the highest resolution shell are reported in parenthesis.

**Table S2:** Selection parameters and elution fraction of the bead-based SELEX

| Selection round | Bead type | Protein amount (µM) | BSA amount (µM] | Unspecific elution w/ imidazol (µM) * | Specific elution w/ GlcNAc6P (µM) | Eluted RNA (% relative to input) | RT-PCR cycles |
|---|---|---|---|---|---|---|---|
| **1** | Dyna | 10 | 0 | 500 | / | 0.04 | 8 |
| **2** | Talon | 10 | 0 | 500 | / | 0.37 | 8 |
| **3** | Dyna | 10 | 0 | 500 | / | 0.15 | 8 |
| **4** | Talon | 10 | 0 | 500 | / | 0.32 | 8 |
| **5** | Dyna | 10 | 0 | 500 | / | 0.10 | 8 |
| **6** | Talon | 10 | 0 | 500 | / | 0.95 | 8 |
| **7** | Dyna | 10 | 0 | 500 | / | 3.34 | 8 |
| **8** | Talon | 2.5 | 7.5 | 500 | / | 1.88 | 8 |
| **9** | Dyna | 2.5 | 7.5 | 500 | / | 3.53 | 8 |
| **10** | Talon | 2.5 | 7.5 | / | 25 | 1.22 | 8 |
| **11** | Dyna | 2.5 | 7.5 | / | 25 | 0.24 | 8 |
| **12** | Talon | 2.5 | 7.5 | / | 25 | 0.24 | 8 |
| **13** | Dyna | 2.5 | 7.5 | / | 25 | 0.58 | 8 |

**Table S3: *In vivo* data of all measured** aptamer constructs.

| Name of construct | Without aptamer | | With aptamer | | DR*** | Shown in Figure |
|---|---|---|---|---|---|---|
| | Mean* | SD** | Mean* | SD** | | |
| **w/o NagR (100% control)** | 1.00 | 0.171 | 1.00 | 0.191 | 1 | 1C, 5A, S4, S5 |
| **w/ NagR (0% control)** | 0.02 | 0.005 | 0.02 | 0.010 | 1 | 1C, 5A, S4, S5 |
| **AU10.1 (AU10.1-11', Nap1a)** | 0.02 | 0.010 | 0.22 | 0.077 | 9 | 1C, S5 |
| **Nap1** | 0.06 | 0.032 | 1.00 | 0.123 | 16 | 1C, 5A |
| **AH11.1 (AH11.1-11')** | 0.03 | 0.015 | 0.39 | 0.189 | 15 | 1C, S4 |
| **Nap2** | 0.03 | 0.018 | 0.31 | 0.027 | 9 | 1C |
| **AH11.1-12'** | 0.02 | 0.007 | 0.04 | 0.017 | 2 | S4 |
| **AH11.1-13'** | 0.02 | 0.001 | 0.29 | 0.028 | 18 | S4 |
| **AH11.1-21'** | 0.02 | 0.004 | 0.02 | 0.004 | 1 | S4 |
| **AH11.1-22'** | 0.01 | 0.003 | 0.01 | 0.002 | 1 | S4 |
| **AH11.1-23'** | 0.02 | 0.008 | 0.05 | 0.023 | 3 | S4 |
| **AH11.1-24'** | 0.01 | 0.002 | 0.10 | 0.077 | 7 | S4 |
| **AH11.1-31'** | 0.01 | 0.004 | 0.01 | 0.003 | 1 | S4 |
| **AH11.1-32'** | 0.01 | 0.003 | 0.01 | 0.003 | 1 | S4 |
| **AH11.1-33'** | 0.02 | 0.005 | 0.01 | 0.003 | 1 | S4 |
| **AH11.1-34'** | 0.02 | 0.006 | 0.02 | 0.013 | 1 | S4 |
| **AH11.1-42'** | 0.01 | 0.002 | 0.01 | 0.003 | 1 | S4 |
| **AH11.1-43'** | 0.01 | 0.003 | 0.01 | 0.004 | 1 | S4 |
| **AH11.1-44'** | 0.01 | 0.004 | 0.01 | 0.003 | 1 | S4 |
| **AU10.1-12'** | 0.02 | 0.002 | 0.02 | 0.006 | 1 | S5 |
| **AU10.1-13'** | 0.03 | 0.008 | 0.55 | 0.218 | 18 | S5 |
| **AU10.1-21'** | 0.02 | 0.002 | 0.10 | 0.022 | 5 | S5 |
| **AU10.1-22'** | 0.02 | 0.004 | 0.22 | 0.036 | 9 | S5 |
| **AU10.1-23'** | 0.03 | 0.015 | 0.21 | 0.046 | 7 | S5 |
| **AU10.1-24'** | 0.03 | 0.014 | 0.32 | 0.033 | 12 | S5 |
| **AU10.1-31'** | 0.02 | 0.004 | 0.25 | 0.060 | 12 | S5 |
| **AU10.1-32'** | 0.03 | 0.008 | 0.21 | 0.084 | 8 | S5 |
| **AU10.1-33'** | 0.04 | 0.009 | 1.01 | 0.192 | 28 | S5 |
| **AU10.1-34'** | 0.02 | 0.002 | 0.29 | 0.074 | 13 | S5 |
| **AU10.1-42'** | 0.02 | 0.002 | 0.02 | 0.002 | 1 | S5 |
| **AU10.1-43'** | 0.02 | 0.002 | 0.02 | 0.003 | 1 | S5 |
| **AU10.1-44'** | 0.02 | 0.004 | 0.02 | 0.002 | 1 | S5 |
| **AU10.1-Δ1** | 0.02 | 0.002 | 0.02 | 0.003 | 1 | S5 |
| **AU10.1-Δ2** | 0.03 | 0.014 | 0.37 | 0.067 | 11 | S5 |
| **AU10.1-Δ3** | 0.02 | 0.007 | 0.76 | 0.066 | 31 | S5 |
| **U12C** | 0.04 | 0.018 | 0.04 | 0.016 | 1 | 5A |
| **A14C** | 0.04 | 0.014 | 0.04 | 0.023 | 1 | 5A |
| **A14G** | 0.04 | 0.013 | 0.04 | 0.025 | 1 | 5A |
| **U12C-G25U** | 0.05 | 0.024 | 0.03 | 0.016 | 1 | 5A |
| **U9A** | 0.03 | 0.015 | 0.41 | 0.030 | 12 | 5A |
| **U9C** | 0.03 | 0.016 | 0.78 | 0.123 | 30 | 5A |
| **U13G** | 0.02 | 0.006 | 0.02 | 0.004 | 1 | 5A |
| **U13C** | 0.03 | 0.015 | 0.05 | 0.035 | 2 | 5A |
| **G17U** | 0.03 | 0.007 | 0.03 | 0.008 | 1 | 5A |

| | | | | | | |
|---|---|---|---|---|---|---|
| **G21A** | 0.04 | 0.010 | 0.05 | 0.019 | 1 | 5A |
| **U5G-A31C** | 0.03 | 0.015 | 0.98 | 0.154 | 29 | 5A |
| **C7G-G29C** | 0.03 | 0.011 | 0.18 | 0.105 | 6 | 5A |
| **C11G-G26C** | 0.03 | 0.008 | 0.03 | 0.007 | 1 | 5A |
| **G15C-C24G** | 0.03 | 0.007 | 0.03 | 0.012 | 1 | 5A |
| **C16G-G23C** | 0.03 | 0.006 | 0.03 | 0.005 | 1 | 5A |
| **L-GAGA** | 0.02 | 0.004 | 0.03 | 0.008 | 1 | 5A |
| **L-GAAA** | 0.03 | 0.008 | 0.03 | 0.004 | 1 | 5A |
| **L-CUUG** | 0.04 | 0.011 | 0.11 | 0.104 | 3 | 5A |
| **A8C** | 0.03 | 0.006 | 0.33 | 0.118 | 10 | 5A |
| **A8U** | 0.04 | 0.011 | 0.21 | 0.172 | 6 | 5A |
| **U19A** | 0.04 | 0.012 | 0.86 | 0.123 | 23 | 5A |
| **U22A** | 0.04 | 0.015 | 0.82 | 0.088 | 18 | 5A |
| **U22C** | 0.04 | 0.016 | 0.04 | 0.017 | 1 | 5A |
| **Nap1e** | 0.05 | 0.027 | 0.20 | 0.102 | 4 | S13 |

*Measured in triplicates and at least one time repeated. Mean: relative fluorescence units normalized to OD600 and 100% control,

**Population Standard deviation.

***Dynamic range

**Table S4: *In vivo* data of all measured NagR mutants**.

| Name of contruct | Without aptamer | | With aptamer | | DR*** | Shown in Figure |
|---|---|---|---|---|---|---|
| | Mean* | SD** | Mean* | SD** | | |
| **w/o NagR** | 0.03 | 0.001 | 0.02 | 0.001 | 1 | 5B |
| **w/ NagR** | 1.00 | 0.018 | 1.00 | 0.031 | 1 | 5B |
| **NagR (WT)** | 0.05 | 0.003 | 1.00 | 0.014 | 20 | 5B |
| **S36A** | 0.06 | 0.003 | 0.36 | 0.080 | 6 | 5B |
| **E37A** | 0.28 | 0.008 | 0.30 | 0.017 | 1 | 5B |
| **E42A** | 0.30 | 0.014 | 0.30 | 0.013 | 1 | 5B |
| **R38A** | 0.12 | 0.004 | 0.16 | 0.027 | 1 | 5B |
| **I46A** | 0.02 | 0.000 | 0.02 | 0.000 | 1 | 5B |
| **R48A** | 0.68 | 0.011 | 0.71 | 0.007 | 1 | 5B |
| **M49A** | 0.25 | 0.015 | 0.92 | 0.061 | 4 | 5B |
| **R52A** | 0.41 | 0.008 | 0.43 | 0.023 | 1 | 5B |
| **R66A** | 0.13 | 0.004 | 0.29 | 0.027 | 2 | 5B |
| **K68A** | 0.04 | 0.007 | 0.24 | 0.083 | 6 | 5B |
| **G69A** | 0.19 | 0.003 | 1.05 | 0.020 | 5 | 5B |

*Measured in triplicates and at least one time repeated. Mean: relative fluorescence units normalized to OD600 and 100% control,

**Population Standard deviation.

***Dynamic range

**Table S5: *In vivo* specificity of NagR aptamers**

| Constructs | NagR Screening System | | | | | DasR Screening System | | | | |
|---|---|---|---|---|---|---|---|---|---|---|
| | **w/o aptamer** | | **w/ aptamer** | | **DR***** | **w/o aptamer** | | **w/ aptamer** | | **DR***** |
| | Mean* | SD** | Mean* | SD** | | Mean* | SD** | Mean* | SD** | |
| **w/ NagR (0%)** | 0.006 | 0.001 | 0.018 | 0.001 | 3 | 0.038 | 0.003 | 0.048 | 0.004 | 2 |
| **w/o NagR (100%)** | 1.000 | 0.041 | 1.000 | 0.037 | 1 | 1.000 | 0.075 | 1.000 | 0.050 | 1 |
| **AU10.1** | 0.006 | 0.003 | 0.212 | 0.018 | 38 | 0.022 | 0.003 | 0.039 | 0.003 | 2 |
| **Nap1** | 0.012 | 0.005 | 1.030 | 0.018 | 89 | 0.027 | 0.007 | 0.043 | 0.004 | 2 |
| **AH11.1** | 0.008 | 0.001 | 0.116 | 0.007 | 15 | 0.041 | 0.003 | 0.270 | 0.238 | 9 |
| **Nap2** | 0.007 | 0.001 | 0.290 | 0.011 | 43 | 0.036 | 0.004 | 0.088 | 0.009 | 3 |

*Measured in triplicates and at least one time repeated. Mean: relative fluorescence units normalized to OD600 and 100% control,

**Population Standard deviation.

***Dynamic range

**Table S6: Contour lengths extracted from SMFS force extension data**

| Transition | Contour length (SEM) [nm] |
| --- | --- |
| F-M | 9.97 (0.42) |
| M-U | 4.28 (0.49) |
| BF-BInt | 5.29 (0.18) |
| BInt-M | 5.18 (0.36) |
| M-U | 4.48 (0.12) |

### Supplementary References


1. Ennifar,E., Nikulin,A., Tishchenko,S., *et al.* (2000) The crystal structure of UUCG tetraloop. *J Mol Biol*, **304**, 35–42.

2. Zhang,C., Shine,M., Pyle,A.M., *et al.* (2022) US-align: universal structure alignments of proteins, nucleic acids, and macromolecular complexes. *Nat Methods*, **19**, 1109–1115.

3. Resch,M., Schiltz,E., Titgemeyer,F., *et al.* (2010) Insight into the induction mechanism of the GntR/HutC bacterial transcription regulator YvoA. *Nucleic Acids Res*, **38**, 2485–2497.

4. Fillenberg,S.B., Grau,F.C., Seidel,G., *et al.* (2015) Structural insight into operator dre-sites recognition and effector binding in the GntR/HutC transcription regulator NagR. *Nucleic Acids Res*, **43**, 1283–1296.

5. Lawson,C.L., Berman,H.M., Chen,L., *et al.* (2024) The Nucleic Acid Knowledgebase: a new portal for 3D structural information about nucleic acids. *Nucleic Acids Res.*, **52**, D245–D254.

6. Leontis,N.B. (2002) The non-Watson-Crick base pairs and their associated isostericity matrices. *Nucleic Acids Res.*, **30**, 3497–3531.

7. Vockenhuber,M.-P., Hoetzel,J., Maurer,L.-M., *et al.* (2024) A Novel RNA Aptamer as Synthetic Inducer of DasR Controlled Transcription. *ACS Synth. Biol.*, **13**, 319–327.
